# Simultaneous mapping of cell stiffness and fluidity from standard AFM indentation

**DOI:** 10.64898/2026.11.30.770348

**Authors:** Jonathan Haydak, Emily M. Carvalho, Jacob M. Wright, Deepak Vashishth, Kevin D. Costa, Evren U. Azeloglu

## Abstract

Atomic force microscopy (AFM) indentation routinely measures the microscale elastic stiffness of cells and other soft biological samples; but cells are viscoelastic, dissipating part of the energy put into them. This dissipation, or fluidity, can be quantified by holding the AFM piezo at the end of each indentation and recording the decay of force, which substantially lengthens acquisition time and limits the throughput and statistical power of a study. Here, we show that a power-law exponent of viscoelastic relaxation, β, can be derived from standard AFM force curves acquired without a hold. Using paired indentation maps of the same cells, we show that this exponent obtained without a hold, which we call *β_Δ_*, agrees with β measured from the hold as closely as repeated measurements of the corresponding elastic modulus values agree with each other (Spearman rho > 0.9). Moreover, *β_Δ_* reproduced the direction of the changes in fluidity produced by cytoskeletal and osmotic perturbations. *β_Δ_* also resolved lower fluidity over the thickest part of Madin-Darby canine kidney (MDCK) cells, placed archived force maps of several cell types in a common stiffness and fluidity state space, and showed that blebbistatin and mannitol disrupt the relationship between stiffness and fluidity seen in control cells. Thus, *β_Δ_* adds viscoelastic information to standard AFM force maps to enhance the study of mechanobiology at no additional acquisition cost. Analysis of *β_Δ_* has been implemented in the latest release of COBRA, our open-source machine-learning based software for automatically processing AFM force curves.

**Statement of significance:** Cells both resist and dissipate force, biophysical properties that arise from their viscoelasticity. Quantifying energy dissipation with AFM usually requires indenting at several speeds, oscillating the probe at several frequencies or holding each indentation, which lengthen experiments and reduce statistical power. Here, we recover the power-law relaxation exponent of a material, *β_Δ_*, from a standard AFM indent-and-retract force map. *β_Δ_* reproduces the direction of the fluidity changes produced by cytoskeletal and osmotic perturbations. Implemented in an open-source machine-learning based AFM analysis platform, which can be used to retrospectively analyze archived data sets, broad adoption of *β_Δ_* can help advance the study of cell biomechanics and mechanobiology by more comprehensively characterizing cell biophysical properties using the established technique of AFM indentation.

## Introduction

Atomic force microscopy (AFM) maps the topography and stiffness of living cells, tissues and other soft materials at subcellular resolution, and it has become a standard tool of cell mechanics (1–3). Most AFM force studies of cells report one number per indentation: an elastic modulus fitted to the approach curve, using one probe geometry at one indentation speed. However, because cells are viscoelastic, the measured modulus depends on how fast the cell was indented (4–6). The modulus also describes only one dimension of the mechanical state a cell occupies. A second dimension is how the cell relaxes after it is deformed, summarized by the exponent β of a power-law relaxation, *E*(*t*) ∝ *t*^−*β*^. This exponent, often called fluidity, runs from 0 for an elastic solid to 1 for a viscous fluid (7,8). We posit that β, as a dimensionless quantity, should be less sensitive than a modulus to the AFM cantilever spring constant and tip calibration (9,10), and that it may compare more readily across instruments and laboratories. AFM indentation has traditionally been analyzed with the elastic contact mechanics of Hertz and Sneddon, which relate force to indentation depth for a given tip geometry and yield an apparent elastic modulus (11,12). Lee and Radok extended this analysis to linearly viscoelastic materials under monotonically increasing contact (13), and Ting generalized it to loading followed by unloading, when the contact area first grows and then shrinks (14). For a homogeneous, linearly viscoelastic half-space indented by a rigid axisymmetric tip without adhesion, Ting’s solution gives the force throughout the approach and the retract of a force curve. With power-law relaxation, *E*(*t*) = *E*_0_*t*^−*β*^ (4,7,15), it predicts the full approach-retract curve of a standard AFM force map, and it underlies most methods that extract viscoelasticity from such curves (6,16).

Measuring relaxation requires additional experiments: holding the probe at a fixed piezo position after indentation to record force relaxation, indenting the cell at several speeds, or oscillating it at several frequencies (4,6,17). Each adds substantial time per indentation, and as such most AFM studies of cells report only stiffness obtained through a single constant-velocity indentation. However, a standard force curve already contains relaxation information in its retraction. The retract curve falls below the approach curve, and this gap is recorded in force maps but usually unused. Several methods have recovered viscoelastic relaxation from standard approach and retract curves, most by fitting Ting’s solution to the whole curve (6,16,18,19), one with an explicit viscoelastic model (20), and one with a neural network trained on simulated curves that returns the modulus and the exponent (21). Our approach differs from these in four ways. First, we use only the part of each curve around the turnaround, which excludes the end of the retract curve, where adhesion between probe and cell adds force that viscoelasticity may not explain (6,20). As a result, *β_Δ_* reports the local viscoelasticity of the material probed near the turnaround. Second, we do not assume that indentation rises linearly in time, as closed-form whole-curve fits do (16); each fit uses the curve’s measured indentation history, which departs from the linear piezo ramp by the deflection of the cantilever. Third, with the amplitude fixed at the peak force and the hydrodynamic drag on the cantilever measured on glass in the experimental medium, β is the only fitted parameter. Fourth, we validate *β_Δ_* against stress relaxation measured on the same subcellular regions of interest.

We hypothesize that this gap, read near the turnaround, contains the power-law exponent that a stress relaxation measures. Here, we show that the gap between approach and retract force, at equal distance back from the turnaround, gives the power-law exponent *β_Δ_*. It can be fitted from any standard force curve without a hold, using that curve’s own measured indentation history. We validate *β_Δ_* against *β*_hold_ measured on paired maps of the same Madin-Darby canine kidney (MDCK) cells with a 5 s hold. Across fields, the two agree as closely as repeated measurements of the elastic modulus agree with each other. Across perturbations of F-actin (latrunculin A), myosin II (blebbistatin), microtubules (nocodazole, paclitaxel) and osmolarity (mannitol), *β_Δ_* shifts in the same direction as *β*_hold_. Beyond validation, *β_Δ_* maps fluidity within single cells and places several cell types in a common mechanical state space. Earlier work found that cell stiffness and the power-law exponent change together along a single master relation across cell types and interventions (7,22). Measuring *β_Δ_* and the modulus on the same curves let us test this relation within each experiment, and we found that it depends on the perturbation: some perturbations shift cells along the relationship between stiffness and fluidity seen in control cells, whereas others disrupt it. Requiring no change to how AFM indentation tests are performed, *β_Δ_* adds a fluidity map to the stiffness maps that laboratories already collect, including existing data archives, and has the potential to scale across laboratories and instruments more readily than methods that require dedicated acquisition protocols. *β_Δ_* also agreed with *β*_hold_ at least as closely as published whole-curve fits that extract viscoelastic information from standard AFM force maps, at a small fraction of their computing time.

## Materials and Methods

### Cell culture

MDCK II cells (originally from Dr. W. James Nelson) were a generous gift from Dr. G. Luca Gusella. Cells were cultured in DMEM/F12 (1:1, with L-glutamine and 2.438 g/L sodium bicarbonate; Gibco 11320-033) supplemented with 5% fetal bovine serum at 37 °C and 5% CO2 and passaged with 0.25% trypsin. For both imaging and AFM experiments, cells were seeded onto #1.5 glass coverslips that had been treated with air plasma and coated with collagen I (100 µg/mL) for 1 h.

### Drug treatments

Cells were pretreated for 20 min and then probed by AFM for up to approximately 45 min in drug-containing culture medium. Treatments were latrunculin A (100 nM; Cayman Chemical 10010630), nocodazole (10 µM; Cayman 13857), paclitaxel (10 µM; Cayman 10461), para-aminoblebbistatin (10 µM; Cayman 22699; referred to as blebbistatin or Bleb throughout) and D-mannitol (500 mM, Sigma-Aldrich M1902).

### AFM indentation mapping

Measurements were made on an MFP-3D-BIO atomic force microscope (Asylum Research) mounted on an Olympus IX-81 inverted microscope, in culture medium. Briefly, 18 mm #1.5 coverslips were attached to a 50 × 9 mm polystyrene Petri dish (Falcon 351006, Corning) with vacuum grease. Probes were XNC12/Cr-Au BS (MikroMasch), using the triangular silicon nitride cantilever with a nominal spring constant of 0.08 N/m. Before each experiment the optical lever sensitivity was calibrated on glass, and the spring constant was measured by the thermal noise method (23); the values for every experiment are listed in Table S1.

Force maps (mostly 16 × 16 points over a 75 µm field, resulting in 5 µm spatial resolution; or 4 × 4 to 20 × 20 points over 15–90 µm) used a 5 µm ramp at 1 Hz (10 µm/s), sampled at 2 kHz and triggered at 75 nm of cantilever deflection. In hold maps, the piezo was held at the turnaround for 5 s to record force relaxation, and each hold map was paired with a no-hold map of the same field taken immediately before or after.

### AFM data processing

Force maps and single force curves were converted to HDF5 and processed with COBRA (Convolutional Bidirectional Recurrent Architecture) in its updated release (v2.2.0) in MATLAB R2024b as previously described (24). Briefly, for each curve, COBRA’s convolutional-recurrent network placed the contact point on the approach, and a second network returned the probability that the curve was of poor quality. The apparent modulus *E*_app_ and the depth-dependent pointwise modulus *E*_pw_(*δ*), where *δ* is the indentation depth, were computed as previously described (24,25), with the tip modeled as a blunted cone of radius 10 nm and half-angle 35°. *E*_pw_ was read at *δ* = 500 nm. α, the depth dependence of *E*_pw_, was the slope of ln*E*_pw_ against ln*δ* beyond 100 nm.

#### Hydrodynamic drag

For each cantilever, the drag coefficient b was measured on glass in the experimental medium as the approach-retract force gap above contact divided by the sum of the approach and retract speeds (**Fig. S1**). Every viscoelastic fit subtracts b × the speed measured on that curve.

#### Viscoelastic exponents

Relaxation was described by a power law, *E*(*t*) = *E*_0_*t*^−*β*^, with the indentation history entering through the Ting/Lee-Radok hereditary integral for a cone (force proportional to *δ*^2^) (6,13,14). *β_Δ_* (no-hold curves) was fitted to the separation between approach and retract force at equal distance back from the turnaround, 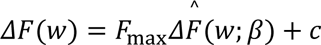, is the indentation depth at the turnaround, *w* = (*δ*_max_ − *δ*)/*δ*_max_ is the depth deficit, the amplitude is fixed at the peak force *F*_max_ and *c* is the drag offset. 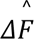 is the same separation computed from Ting’s solution for loading and unloading (14), driven by each curve’s measured indentation history *δ*(*t*) and normalized to the force at the turnaround. For a cone under a symmetric triangle in *δ*, the solution has a closed form:

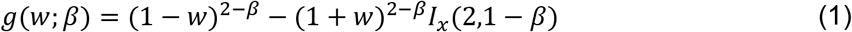

where 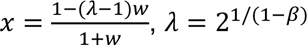 and *I_x_*(*a*, *b*) is the regularized incomplete beta function; *g* has no parameter other than *β*. Integrated over the whole press, the same solution gives the energy lost as a fraction of the work put in, 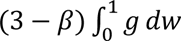 (**Fig. 1E**). The fit used the last 250 nm of indentation before the turnaround (a depth deficit of 0–250 nm, the notation used in the figures); mannitol *β_Δ_* and its same-day controls used the last 100 nm to retain most of the stiffer mannitol curves (**Fig. S2**; Supplemental Methods).

**Figure 1.**
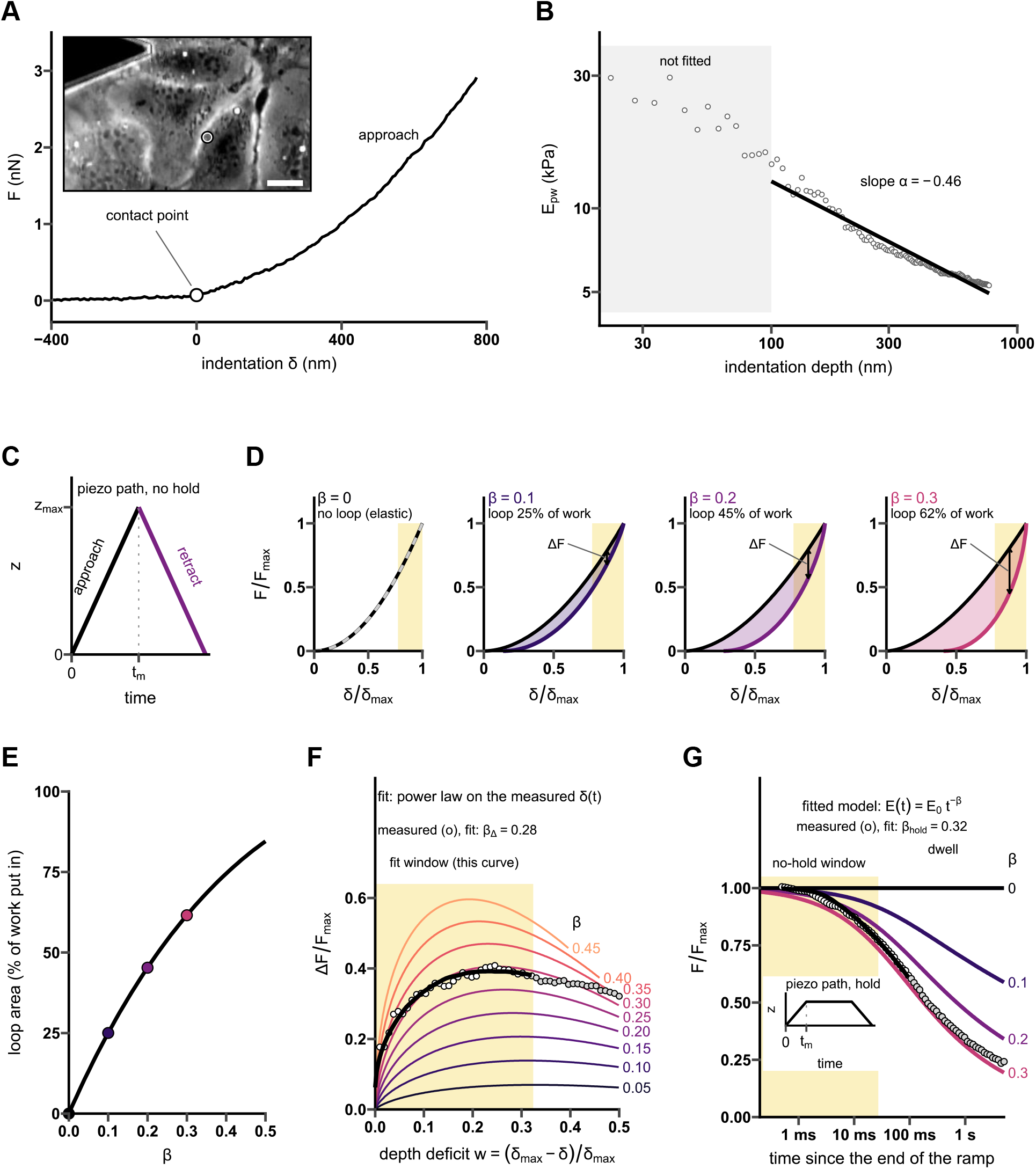
In power-law materials, the viscoelastic relaxation exponent can be measured from the energy lost in typical indent and retract curves (β_Δ_) or from indenting and holding (β_hold_). **(A)** Force against indentation depth (δ) on the approach of one no-hold indentation of a control MDCK cell, with its contact point (δ = 0 nm); inset, phase-contrast image of the cantilever over the cells as the force map began, the circle marking where this indentation was made. **(B)** Pointwise modulus E_pw_ against depth for the curve in A; α, the slope of ln E_pw_ against ln depth beyond 100 nm. **(C)** Piezo position z during a typical no-hold indentation, in which retraction starts at the turnaround time (t_m_). **(D)** Theoretical force curves for power-law materials (E(t) = E_0_t^−β^, pyramidal tip) across various values of β, showing the work lost during retraction. **(E)** Percent of work lost (loop area) as a function of β. **(F)** ΔF/F_max_ against depth deficit w for various values of β and for the curve in A. **(G)** Theoretical force relaxation over a 5 s hold for several values of β, and one measured hold indentation of a control MDCK cell; inset, piezo position z during the hold. In F and G, dots are measurements, white where they were fitted, and black lines are the fits (see Methods). The theoretical curves assume an indentation δ that rises and falls linearly in time (D to F) or is held after the ramp (G); the fits in F and G use the measured δ(t). Yellow: the β_Δ_ fit window, the last 250 nm before turnaround (in G, the hold times it corresponds to). ΔF, approach − retract force at the same depth; w = (δ_max_ − δ)/δ_max_. Scale bar, 20 µm (A).

*β*_hold_ (hold curves) was fitted to the force relaxation during the first 100 ms of the hold, the power law convolved with the measured indentation history *δ*(*s*) through ramp and hold, the amplitude fixed so the model passes through the turnaround force:

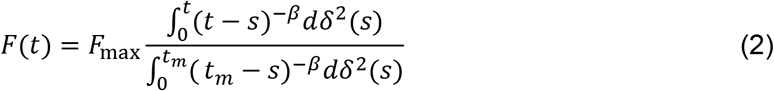

for *t* ≥ *t_m_*, where *t_m_* is the end of the ramp. The numerical evaluation of both fits, the smoothing of *δ*(*t*) and the exclusion of hold curves whose force rose during the hold are described in the Supplemental Methods.

#### Archived force maps

We analyzed force maps from previous AFM studies in our laboratory, using curves recorded without a hold: human cancer cell lines (HepG2, Huh7, LCC6, LM24, MDA-MB-468 and MCF7) (26), wild-type murine immortalized collecting duct epithelial cells, and human immortalized podocytes, untreated or treated with adriamycin (doxorubicin hydrochloride injection, Pfizer NDC 0069-3032-20; 500 ng/mL), erlotinib (Selleck Chemicals; 2 µM), cyclosporine A (Abcam ab120114; 100 nM) or tacrolimus (Abcam ab120223; 100 nM). *β_Δ_* was fitted over the last 250 nm for every set. The region that each cell type occupies in **Fig. 5D** is the smallest area holding half of its untreated cells, taken from a two-dimensional kernel density estimate on log*E*_pw_ and *β_Δ_* with normal-reference bandwidths (R package MASS) (27).

### Cell assignment and zones within cells

The phase-contrast image of each mapped field, acquired through the 20× phase-contrast objective of the Olympus IX-81, was registered to the force-map coordinates. Cells were first segmented with the Cellpose-SAM base model (cpsam; Cellpose v4.0.8) (28,29), and the segmentation of the indented region was then corrected and verified manually. Each indentation was assigned to the cell occupying the majority of its grid square. A cell’s value was the mean of its indentations on the scale used for analysis (the geometric mean for moduli, the arithmetic mean for β), and cells with at least three indentations were analyzed.

For the subcellular zones in **Fig. 4**, each indentation was located by the pixel at the center of its grid square. Its distance from the cell edge, from a Euclidean distance transform of the cell mask, was divided by the largest distance in that cell, and indentations at or beyond halfway to the innermost point formed the center and the rest the periphery; the tallest third of a cell’s indentations in a map, ranked by the height of the contact point above the lowest contact point of the map, formed the tall zone and the rest of the cell the other. A zone value was the mean of at least two indentations, and cells with both zones were analyzed.

### Immunofluorescence and confocal microscopy

Cells were treated at the concentrations used for AFM for 30 to 60 min (mannitol for 0 to 60 min), fixed in 4% paraformaldehyde with 0.1% glutaraldehyde at 37 °C to preserve microtubule structure, and stained for α-tubulin, F-actin (phalloidin), vimentin and nuclei (Hoechst). Z-stacks were acquired on a Nikon AX confocal microscope with a 100× 1.45 NA oil objective; laser power was the same within a set for every comparison of signal intensity. Antibodies, dilutions and acquisition settings are listed in the Supplemental Methods.

### Statistics

Cells were the units of analysis unless stated otherwise, and the sample size and test behind every figure panel are listed in Table S2. Each treatment was compared with the control cells of the same experiments with the van Elteren test, a Wilcoxon rank-sum test stratified by experiment (30); moduli were analyzed on a log scale, and mannitol *β_Δ_*, fitted over 0–100 nm, was compared with controls fitted the same way. Treatment effects and their 95% confidence intervals were obtained by inverting the same test and are reported as ratios for moduli and as differences for β. P values were Holm-adjusted across treatments within each measure. The archived podocyte treatments were compared with the untreated cells of the same experiment with the same test, Holm-adjusted across the four treatments within each measure.

Agreement between two measures was quantified with Spearman’s ρ over cells or over paired indentations made at the same location (**Fig. 2**), pooled or averaged across conditions, with 95% confidence intervals from bootstrap resamples of whole experiments. Differences between zones within a cell (**Fig. 4B, C**) were tested with the paired Wilcoxon signed-rank test, and drug effects on them with the van Elteren test. Slopes were estimated with the Theil–Sen estimator. Analyses over single indentations are stated in the figure legends. The tests behind the supplementary figures, and the software and settings used, are described in the Supplemental Methods.

**Figure 2.**
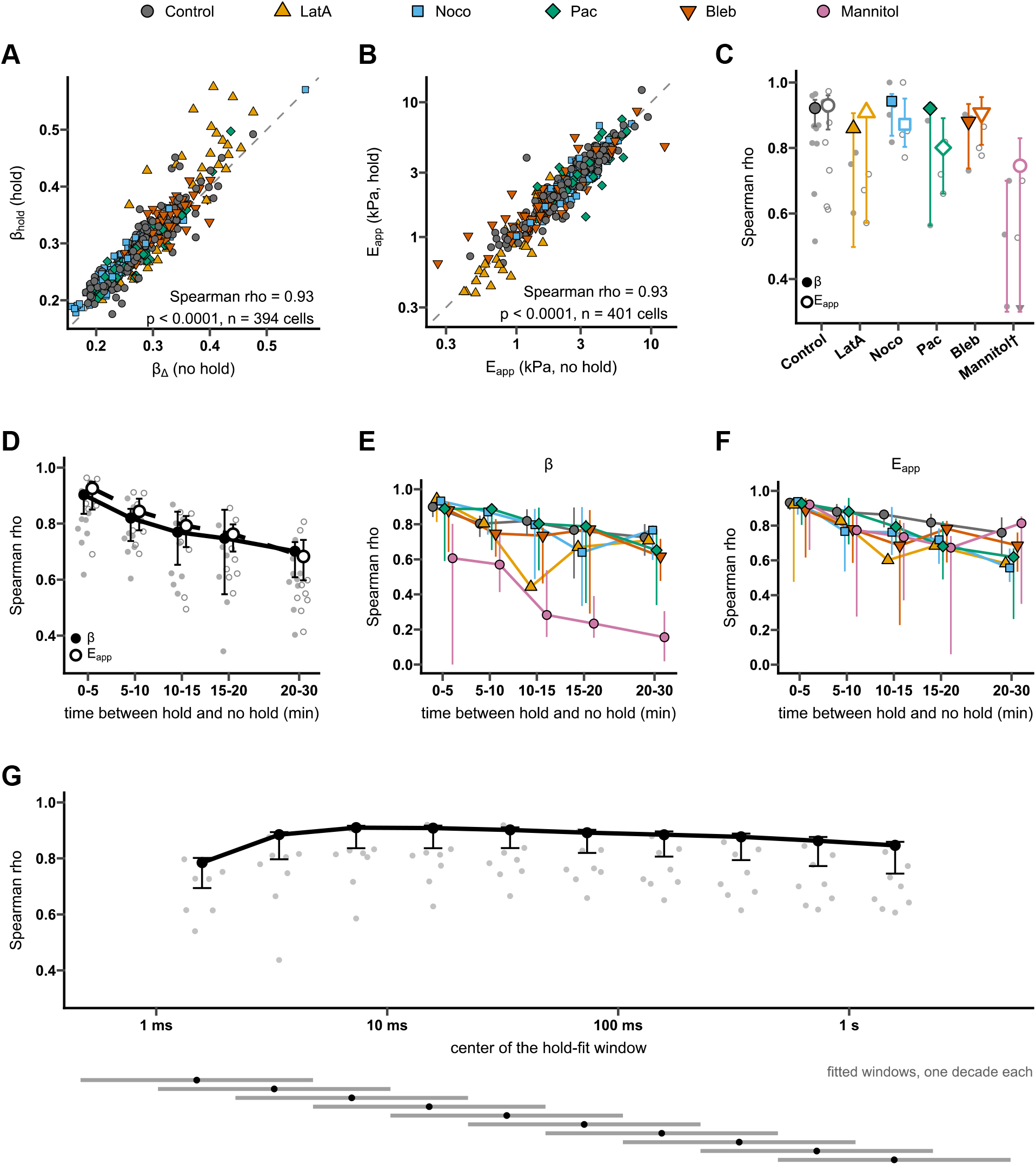
β_Δ_ and β_hold_ correlate as closely as elastic modulus between measurements. MDCK cells in control and after latrunculin A (LatA, 100 nM), nocodazole (Noco, 10 µM), paclitaxel (Pac, 10 µM), blebbistatin (Bleb, 10 µM) or mannitol (500 mM). **(A)** β_Δ_ against β_hold_ for cells measured with and without a hold. **(B)** E_app_ with and without a hold. **(C)** Spearman ρ between the no-hold and hold measurements of the same cells, in each condition: β_Δ_ against β_hold_ and E_app_ without against with a hold; small symbols, single experiments. Mannitol is shown in C, E and F only; †β_Δ_ over 0–100 nm. **(D)** ρ against the time between the hold and no-hold measurement of the same location; gray, single experiments. **(E)** The same for β in each condition. **(F)** The same for E_app_. **(G)** ρ for β against the center of the fitted hold window; bars, the span of each window. Location pairs under 5 min apart (A–C, G). Error bars (C–G), 95% CI from resampling experiments. n = 439 cells (427 with β) from 10 separate AFM experiments; n per group in Table S2.

## Results

### The gap between the approach and retract curves encodes the fluidity exponent

In a standard force map, once the contact point of a curve has been determined, its approach gives force against indentation (**Fig. 1A**), and Hertzian contact mechanics gives the apparent modulus *E*_app_, one fit over the approach curve, and, applied at each depth, the pointwise modulus *E*_pw_, read here at 500 nm (25). Determining the contact point is a known source of error, which we previously addressed with COBRA, a neural network that identifies contact points and flags poor-quality curves automatically (24). We used COBRA to annotate the contact points of all curves in this study, and we later test the sensitivity of our results to contact point placement. For the curve in **Fig. 1A**, *E*_pw_ decreased with depth (**Fig. 1B**), and we summarize this depth dependence by α, the slope of ln*E*_pw_ against ln depth. In standard force mapping, the piezo lowers the cantilever at a set speed until a trigger force is reached and then raises it (**Fig. 1C**).

For a power-law material, Ting’s solution predicts that the retract curve falls below the approach curve and that the gap between them grows with β (**Fig. 1D**). For a pyramidal tip indented and withdrawn at constant speed, the fraction of the work put in that is lost during the cycle depends only on β: 25% at β = 0.1, 45% at β = 0.2 and 62% at β = 0.3 (**Fig. 1E**; Methods).

To infer β from one curve, we use the gap *ΔF* between approach and retract force at equal depth near the turnaround. Expressed as a fraction of the peak force *F*_max_ and plotted against the depth deficit *w* = (*δ*_max_ − *δ*)/*δ*_max_, where *δ*_max_ is the indentation at the turnaround, this gap follows a curve set only by β (**Fig. 1F**; Eq. 1 for the closed form at constant indentation speed). We call the exponent fitted to it *β_Δ_*. Each fit uses the indentation recorded throughout that curve, without assuming that indentation rises and falls at constant speed. The fit fixes the amplitude at *F*_max_ and subtracts the hydrodynamic drag on the cantilever, measured on glass in the experimental medium (**Fig. S1**). The fit window is the last 250 nm of indentation before the turnaround (**Fig. S3**).

For comparison, we acquired paired maps of the same fields with a 5 s hold at the turnaround (**Fig. 1G**, inset), which lengthened acquisition from a median 1.3 s to 7.2 s per curve. Fitting the power law, through the indentation recorded during the ramp and hold, to the first 100 ms of the force relaxation gives *β*_hold_ (**Fig. 1G**; **Fig. S4**). This framework allows β to be estimated from any standard force curve without a hold.

### ***β_Δ_*** agrees with ***β*_hold_** as closely as the corresponding elastic modulus agrees between measurements

To validate *β_Δ_* against stress relaxation, we mapped the same fields with and without a 5 s hold, a median of 16 min apart, in control MDCK cells and in cells treated with latrunculin A (LatA), blebbistatin (Bleb), nocodazole (Noco), paclitaxel (Pac) or 500 mM mannitol, to cover a wider range of stiffness and fluidity. As each map covered a colony of cells, we segmented the phase-contrast image of each mapped field with Cellpose-SAM using its default model, corrected the segmentation by hand within the indented region, and assigned indentations to cells, giving one value of each measure per cell (**Fig. S5**; Methods). Across cells, *β_Δ_* correlated strongly with *β*_hold_ (Spearman ρ = 0.92; **Fig. 2A**), as closely as *E*_app_ correlated between the two maps (ρ = 0.92; **Fig. 2B**), and this agreement held within each condition except mannitol (**Fig. 2C**). Agreement between the two maps decreased with the time between them, for β and *E*_app_ alike (**Fig. 2D**). The matching decline of *E*_app_, which is measured identically in both maps, indicates that part of the disagreement between *β_Δ_* and *β*_hold_ arises from the cells changing between measurements. How fast agreement fell depended on the treatment, for β and *E*_app_ alike (**Fig. 2E, F**). We hypothesize that mannitol-treated cells were still changing between the paired maps: cells lose water and stiffen within seconds of a hyperosmotic challenge and then regulate their volume over tens of minutes (31,32), and agreement in mannitol fell steeply with the time between maps (**Fig. 2E**), from ρ = 0.61 for locations measured less than 5 min apart to 0.16 at 20 to 30 min apart.

The agreement between *β_Δ_* and *β*_hold_ did not depend strongly on which part of the hold was fitted, either for locations measured within 5 min of each other (**Fig. 2G**) or across cells (**Fig. S4**), and over the first 100 ms of the hold, the interval used throughout, the median *β*_hold_ (0.30) was close to the median *β_Δ_* (0.31). We further confirmed that fitting *β*_hold_ with the amplitude free or over the full hold did not change the ranking of cells (**Fig. S6**; **Fig. S7**), that adding a plateau term to the hold fit only slightly weakened the agreement (**Fig. S8**), and that *β_Δ_* varied less than *E*_app_ under repeated indentation at one location (**Fig. S9**).

We also compared *β_Δ_* with exponents from whole-curve Ting fits obtained with the open-source package PyFMLab under its default settings (33). The default fit, which assumes constant indentation speed, underestimated *β*_hold_ (**Fig. S10**). We attempted to improve PyFMLab by supplying COBRA contact points in place of its own, which sat earlier on the approach relative to COBRA’s, and by using its numerical fit, which follows the measured indentation, with more points than its default. The numerical fit removed most of the offset, but at a considerably higher computational cost, with many curves taking longer than 1 s to fit (**Fig. S11**). This study includes an updated release of COBRA, made substantially faster than the published version through algorithmic improvements and vectorization, which processes a map of 4,096 curves 27 times faster on the CPU and 66 times faster with a GPU (**Fig. S12**). With it, the COBRA contact point and the *β_Δ_* fit together took a median 0.044 s per curve, and no curve took longer than 1 s (**Fig. S11**). Even with these improvements to PyFMLab, *β_Δ_* correlated more strongly with *β*_hold_ than either PyFMLab fit in every condition except mannitol (**Fig. S10**). These results identify *β_Δ_* as a fast and robust estimate of the power-law exponent measured by stress relaxation.

### Cytoskeletal and osmotic perturbations shift both stiffness and fluidity

Having established that *β_Δ_* agrees well with *β*_hold_, we next examined how the cytoskeletal and osmotic perturbations changed stiffness and fluidity. The treatments in **Fig. 2** widened the range over which we compared the two exponents, and these maps also give the effect of each treatment relative to control. Immunofluorescence showed the expected disruption of the actin and microtubule networks by LatA, Noco and Pac and the appearance of the networks under Bleb and mannitol (**Figs. S13**, S14, S15, S16 and S17). LatA significantly softened the cells and mannitol significantly stiffened them, lowering *E*_app_ to 0.40 times control and raising it 5.0-fold, respectively, whereas Noco produced a modest stiffening and Bleb and Pac had no significant effect (**Fig. 3A, B**; **Fig. S18**). The pointwise modulus at 500 nm, *E*_pw_, showed concordant changes, except that Bleb significantly lowered *E*_pw_ without changing *E*_app_ (**Fig. 3C, D**). The smaller increase in *E*_pw_ with mannitol reflects the shallower indentation of these stiff cells. Only 68% of mannitol curves reached 500 nm, compared with 99% in control, which biases mannitol *E*_pw_ toward its softer curves.

**Figure 3.**
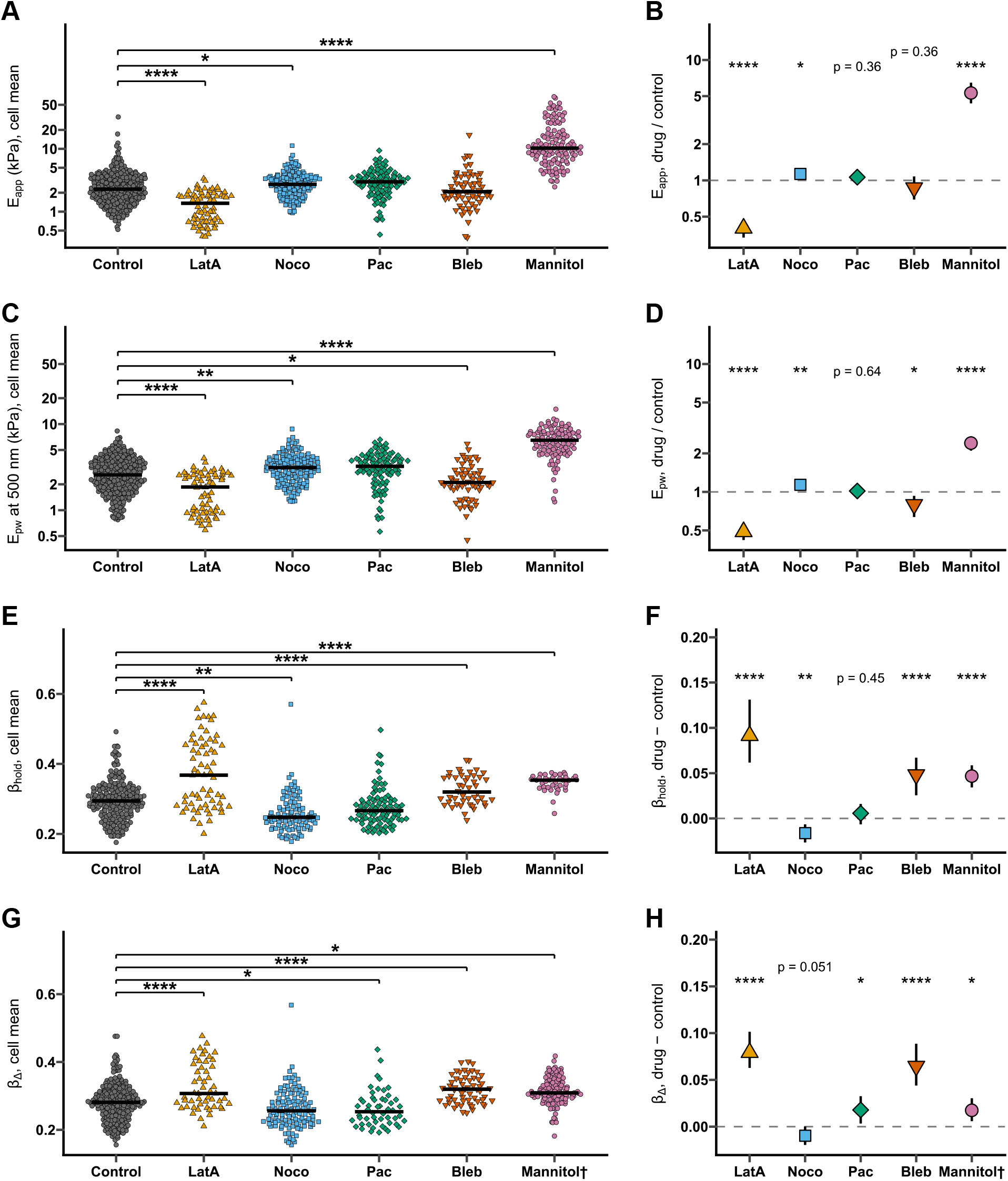
Cytoskeletal and osmotic perturbations of MDCK cells shift both stiffness and fluidity. MDCK cells in control and after latrunculin A (LatA, 100 nM), nocodazole (Noco, 10 µM), paclitaxel (Pac, 10 µM), blebbistatin (Bleb, 10 µM) or mannitol (500 mM). **(A)** E_app_ of each cell. **(B)** Drug effect on E_app_ relative to control, as a ratio. **(C)** Pointwise modulus at 500 nm, E_pw_, of each cell. **(D)** Drug effect on E_pw_ relative to control, as a ratio. **(E)** β_hold_ of each cell. **(F)** Drug effect on β_hold_ relative to control, as a difference. **(G)** β_Δ_ of each cell. **(H)** Drug effect on β_Δ_ relative to control, as a difference. Bars, median (A, C, E, G); symbols, drug effect with its 95% CI from inverting the van Elteren test (B, D, F, H). Stars (A–H), and p where not significant (B, D, F, H), van Elteren test, Holm-adjusted; * p < 0.05, ** p < 0.01, *** p < 0.001, **** p < 0.0001. †β_Δ_ over 0–100 nm, against controls fitted the same way. n = 847 cells from 11 separate AFM experiments; n per group in Table S2.

We then examined the viscoelastic response. *β*_hold_ increased significantly with LatA, Bleb and mannitol and decreased with Noco, whereas Pac had no effect (**Fig. 3E, F**), and these effects kept their direction and significance for all hold intervals from the first 25 ms to the full 5 s (**Fig. S6**). *β_Δ_* shifted in the same direction as *β*_hold_ under LatA, Bleb, mannitol and Noco, with significant increases for the first three and a smaller, non-significant decrease for Noco, and rose slightly but significantly with Pac, which had not changed *β*_hold_ (**Fig. 3G, H**). Many curves in mannitol-treated cells did not indent far enough for the 250 nm window, and mannitol *β_Δ_* was fitted over the last 100 nm, as were its controls. Representative maps of each treatment and the effects in each experiment are shown in **Fig. S5** and **Fig. S19**.

We and others have published methods for selecting the contact point of AFM force curves (24,34–37). Despite these advances, the true contact point can still be difficult to assign. With a sharp tip, whose contact area is small at first touch and grows slowly with depth, the initial contact force is very small, and the softness and irregular surface of a cell add uncertainty; identifying the contact point is intrinsically difficult without extrapolating backwards from post-contact data, and small perturbations, electrostatic forces and temperature can all contaminate it. To quantify this uncertainty, we performed a sensitivity analysis in which we moved the contact point of each curve at random within progressively wider intervals around the one predicted by COBRA, up to ±100 nm, and repeated the analysis of **Fig. 3** in 1,000 such Monte Carlo simulations at each width (**Fig. S20**). All effects that were significant in **Fig. 3** kept their significance in at least 95% of simulations for contact-point errors up to ±50 nm, and in at least 81% at ±100 nm, the Pac effect on *β_Δ_* being the least robust. Applied to the drag coefficient, which was 1.2 and 1.4 times higher in medium that was supplemented with mannitol than in regular culture medium in the two experiments in which it was measured (1.2 in the experiment of **Fig. S1**), the sensitivity analysis left every test but two unchanged in all simulations for errors of up to ±50%; the mannitol and Pac effects on *β_Δ_*, the two smallest, kept their significance in 55% and 77% of simulations at ±50% (**Fig. S20**).

We further confirmed that the *β_Δ_* effects were robust to the choice of fit window, from the last 50 to the last 500 nm of indentation (**Fig. S3**; **Fig. S2**). Together, these data show that *β_Δ_*, measured without a hold, reproduces the direction of every significant drug effect on *β*_hold_, and that these effects are robust to the contact point, the drag correction and the fit window, except for the two smallest *β_Δ_* effects under large drag errors.

### Subcellular *β_Δ_* maps reveal lower fluidity over the thickest part of MDCK cells

With each indentation assigned to a segmented cell, we could also examine subcellular differences in mechanical properties. *β_Δ_* is fitted to each curve on its own, from the region near the turnaround, and provides a local measure of fluidity at each indentation of a standard force map (**Fig. 4A**; **Fig. S5**). We took two approaches. The first used the segmentation to divide the indentations of each cell into the center, at least halfway from the cell edge to its innermost point, and the periphery (**Fig. 4B**). The second used the height map given by the contact points to divide them into the tallest third, as a proxy for the region over the nucleus, and the rest of the cell (**Fig. 4C**).

**Figure 4.**
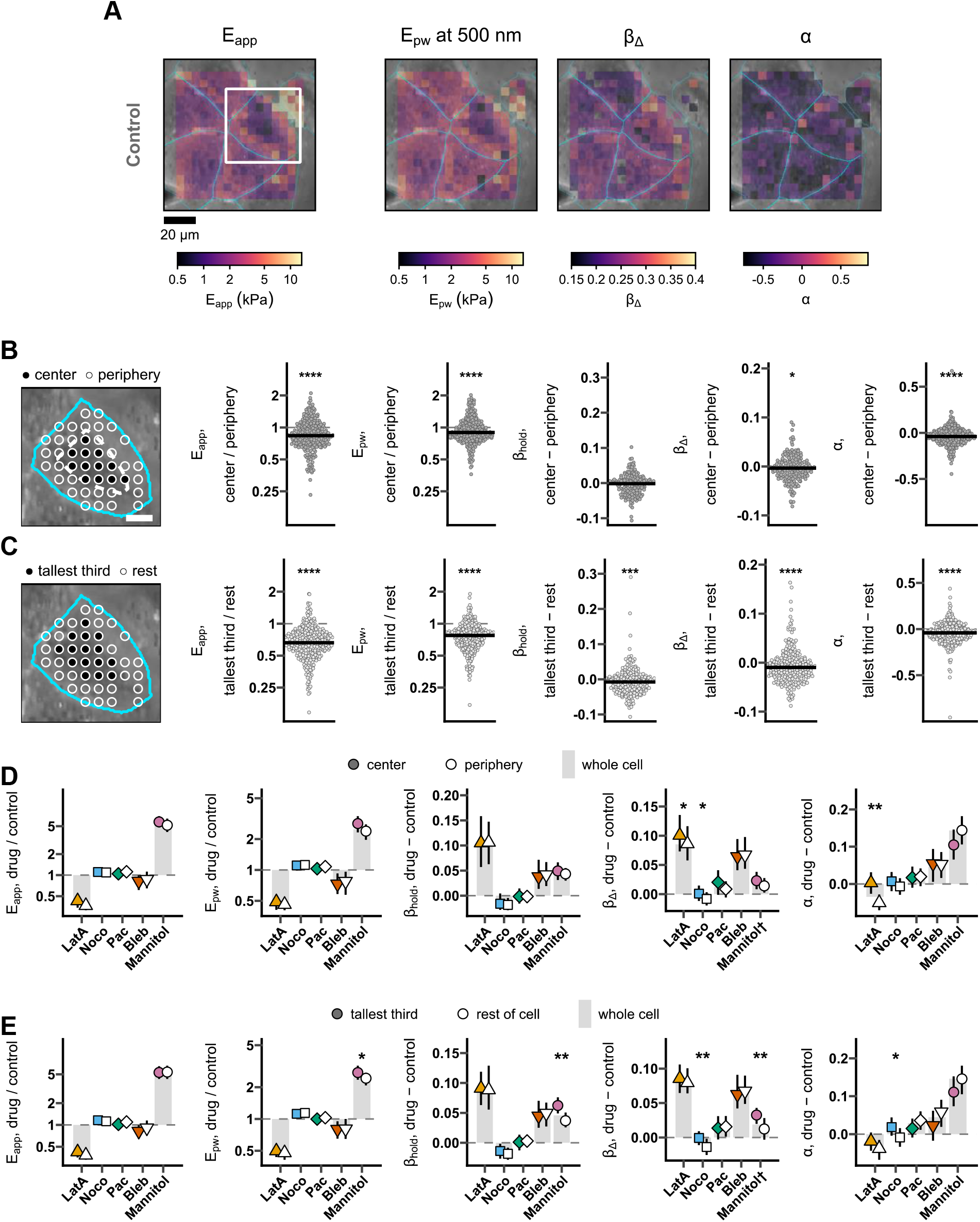
MDCK cells are softest at the center and over their tallest part. **(A)** E_app_ (left) and the pointwise modulus at 500 nm (E_pw_), β_Δ_ and α, the slope of ln E_pw_ against ln depth beyond 100 nm (right), at each indentation point of one control force map without a hold (16 × 16 points over 75 µm), on the phase-contrast image of the field; cyan lines, cell outlines; white box, the cell in B; scale bar, 20 µm. Maps of every condition are in Fig. S5. **(B)** Center vs periphery. Left: the cell boxed in A, with the points at least halfway from the cell edge to its innermost point (center; dashed line, halfway) and the others (periphery); scale bar, 10 µm. Right: within-cell ratio (E_app_, E_pw_) or difference (β_hold_, β_Δ_, α), center vs periphery, in each control cell. **(C)** Tallest third vs rest of the cell. Left: the same cell, with the tallest third of its points in each map and the rest. Right: as in B, tallest third vs rest of the cell. **(D)** Effect of latrunculin A (LatA, 100 nM), nocodazole (Noco, 10 µM), paclitaxel (Pac, 10 µM), blebbistatin (Bleb, 10 µM) and mannitol (500 mM) relative to control in the center and the periphery, as a ratio (E_app_, E_pw_) or a difference (β_hold_, β_Δ_, α), and on the whole-cell value of the same cells. **(E)** The same for the tallest third and the rest of the cell. In B and C each point is one cell and the bars mark the median; stars, Wilcoxon signed-rank test. In D and E each symbol is the drug effect with its 95% CI from inverting the van Elteren test; stars, van Elteren test of the within-cell difference, Holm-adjusted. * p < 0.05, ** p < 0.01, *** p < 0.001, **** p < 0.0001. †β_Δ_ over 0–100 nm, against controls fitted the same way. Only cells with points in both zones are included. n = 791 cells from 11 separate AFM experiments; n per group in Table S2.

In control cells, *β_Δ_* was slightly but significantly lower in the center than in the periphery and in the tallest third than in the rest of the cell, and *β*_hold_ was also lower over the tallest third (**Fig. 4B, C**). Both inner zones were also softer, with *E*_app_ 0.83 times as large in the center as in the periphery and 0.65 times as large in the tallest third as in the rest of the cell, and *E*_pw_ followed this pattern (**Fig. 4B, C**). Finite-element simulations of a homogeneous cell on glass at the measured thickness and indentation depth of each zone gave inner/outer ratios of *E*_app_ of 0.97 and 0.95 and differences in *β_Δ_* smaller than 0.001 (Supplemental Methods), far from the measured values, which shows that the substrate effects could account for a small portion of these differences. The tallest third was softer in all experiments, and the center in all but one. We next examined how drug treatment changed these within-cell differences. Each drug shifted *E*_app_ and *E*_pw_ similarly in all zones, except that mannitol stiffened the tallest third more than the rest of the cell in *E*_pw_, and the center remained softer than the periphery under all treatments (**Fig. 4D, E**; **Fig. S21**). By contrast, LatA and Noco shifted the difference in *β_Δ_* between the center and the periphery, and Noco and mannitol shifted it over the tallest third, as mannitol did for *β*_hold_ (**Fig. 4D, E**). These results show that *β_Δ_* resolves local differences in fluidity within single cells, and their changes with drug treatment, using standard force maps.

### Epithelial cell lines and their drug responses occupy a common stiffness and fluidity state space

Cells occupy a multidimensional mechanical state, of which stiffness is only one dimension. As *β_Δ_*, *E*_pw_ and its depth dependence α all come from standard force curves, any force map places its cells in this space at no additional acquisition cost. We first placed the MDCK treatments in this space relative to their controls (**Fig. 5A–C**). Each treatment moved cells in its own direction: LatA and Bleb softened cells and raised *β_Δ_*, mannitol stiffened them more than twofold with a smaller rise in *β_Δ_*, Noco stiffened them slightly, and Pac raised *β_Δ_* slightly without changing stiffness (**Fig. 5A**). α separated the treatments further, decreasing with LatA and increasing markedly with mannitol (**Fig. 5B, C**).

**Figure 5.**
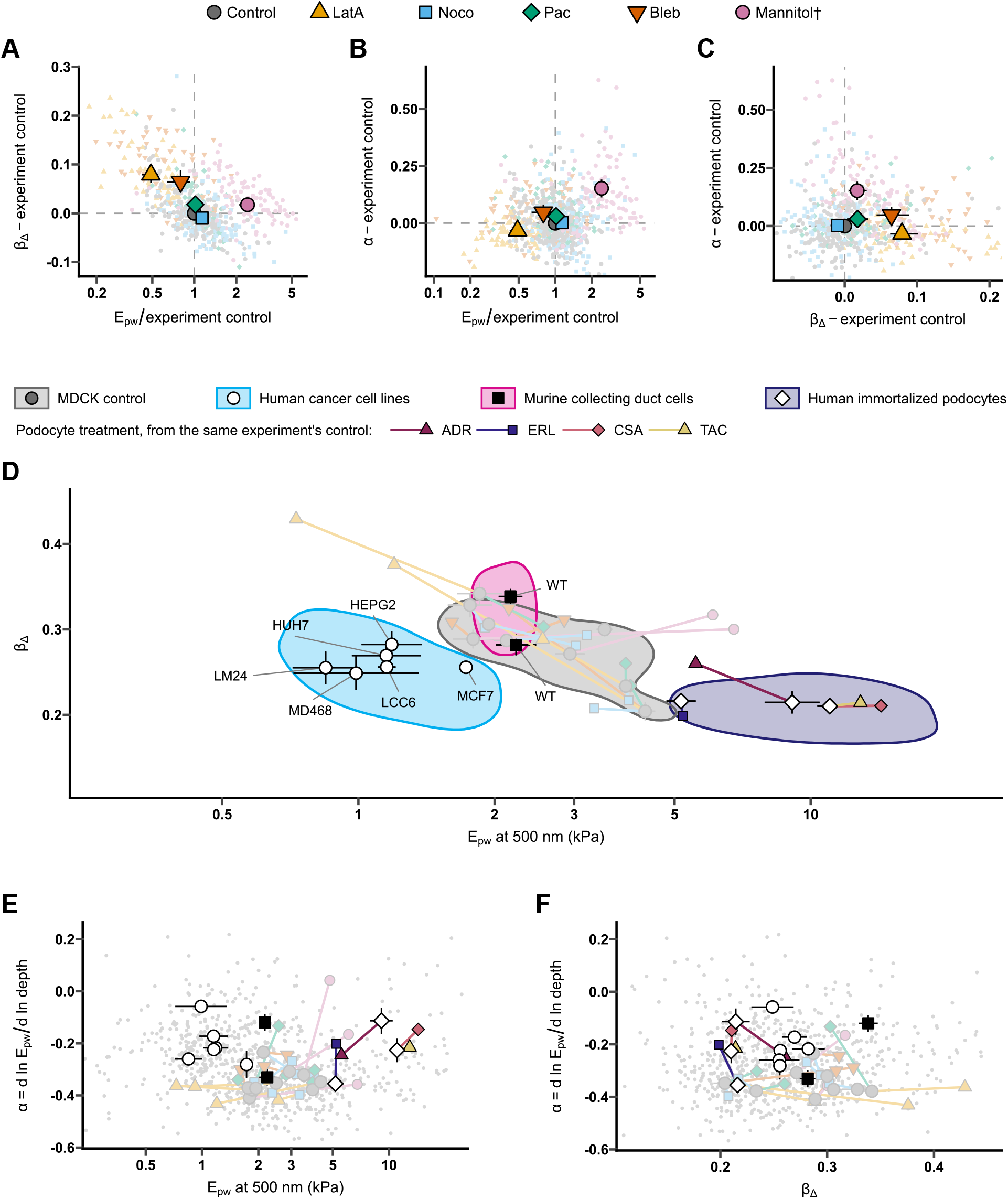
Cell mechanical behavior sits in a state space defined by elastic modulus, viscoelastic relaxation and depth-dependent changes in stiffness. **(A)** β_Δ_ versus the pointwise modulus at 500 nm, E_pw_, of MDCK cells in control and after treatment with latrunculin A (LatA, 100 nM), nocodazole (Noco, 10 µM), paclitaxel (Pac, 10 µM), blebbistatin (Bleb, 10 µM) or mannitol (500 mM), relative to the experimental control. **(B)** α, the slope of ln E_pw_ against ln depth beyond 100 nm, against E_pw_. **(C)** α against β_Δ_. **(D)** β_Δ_ against E_pw_ of vehicle- and drug-treated MDCK cells, human cancer cell lines, wild-type murine collecting duct cells, and vehicle- and drug-treated human immortalized podocytes. **(E)** α against E_pw_. **(F)** α against β_Δ_. Small points, single cells (A–C, E, F); shaded regions, the area holding half of the untreated cells of each cell type (D); large symbols, treatment effect with its 95% CI as error bars, both from inverting the van Elteren test (A–C), or mean of each cell line or experiment with SEM (D–F); lines join each treatment to its experimental control. Podocyte treatments: adriamycin (ADR, 500 ng/mL); erlotinib (ERL, 2 µM); cyclosporine A (CSA) and tacrolimus (TAC), 100 nM. †Mannitol β_Δ_ fitted over 0–100 nm in A–C; every β_Δ_ in D–F, over 0–250 nm. n = 1,394 cells from 19 separate AFM experiments; n per group in Table S2.

Since the force trigger sets the indentation depth of each curve as a function of the local stiffness of the cell, we asked if *β_Δ_* depends on depth. Stepping the trigger force at single locations of control cells raised *β_Δ_* by only about 0.04 per micrometer of added indentation depth (**Fig. S22A, B**), far less than the changes produced by LatA, Bleb and mannitol for similar changes in depth (**Fig. S22C**). Within each experiment, stiffer control cells had lower *β_Δ_* (**Fig. S22D**). As noted above, cells have been reported to change stiffness and fluidity along a single master relation (7,22). We then tested each treatment against the relationship between stiffness and fluidity defined by the control cells of its experiment, as an offset from this relationship at matched *E*_pw_ and as a change in its slope. We observed that Bleb and mannitol disrupted this relationship; cells treated with either sat above the control relationship with a more flattened slope. Mannitol raised *β_Δ_* while stiffening cells, where the control relationship predicted a decrease (**Fig. S22D–F**). LatA and Pac shifted cells above the control relationship by smaller margins, and Noco moved cells along it (**Fig. S22E**).

The glass beneath a cell is a second concern of a single force trigger, as stiff and thin cells are read at depths that are a larger fraction of their height (38). We therefore simulated a uniform cell with power-law relaxation on glass by the finite-element method (Supplemental Methods), indenting cells 1 to 10 µm tall to depths of 0.5 to 2.0 µm with the measured indentation history of a control curve, and we read each simulated curve with the same code as the measured ones, taking a 40 µm cell as the infinitely thick reference (**Fig. S23**). The glass raised *E*_pw_ at 500 nm by 2 to 38%, set by cell height alone, and *E*_app_ by 2 to 54%, rising with the depth of the indentation relative to the height, whereas *β_Δ_* changed by −3 to +5% over the same grid, as the glass raises the approach and retract forces at a given depth by nearly the same factor and *β_Δ_* is fitted to their difference normalized by the peak force. For the median control indentation of the maps with a measured height (a 5.1 µm cell indented 1.7 µm; Supplemental Methods), the nearest simulation put the error at 5.0% for *E*_pw_, 14.2% for *E*_app_ and 1.4% for *β_Δ_*; for the median mannitol indentation (2.1 µm, 0.5 µm) at 15.1%, 12.6% and 0.9%. The substrate therefore inflates the moduli of thin cells, as expected (19,39), while leaving *β_Δ_* within a few percent change.

As *β_Δ_* requires no change to how force maps are acquired, we could also revisit force maps from our previous AFM studies of human cancer cell lines, murine collecting duct cells and human immortalized podocytes treated with adriamycin, tyrosine kinase or phosphatase inhibitors (Methods), and place these cells and their treatments in this mechanical state space (**Fig. 5D–F**). The cell types, each measured in its own sessions and with its own cantilevers, occupied largely separate regions of this space (**Fig. 5D**). Untreated podocytes were the stiffest and least fluid cells, with *β_Δ_* in a narrow band across experiments, whereas the cancer cell lines were the softest; the regions of both were separate from those of all other tested cell types. The murine collecting duct cells were the most fluid, and more than half of their region lay within that of the MDCK cells (**Fig. 5D**). Adriamycin significantly softened podocytes and raised *β_Δ_*, the calcineurin inhibitors stiffened them without reaching significance after correction and left *β_Δ_* unchanged, and erlotinib changed neither significantly (**Fig. 5D**). α overlapped among cell types and, across lines, did not track stiffness or *β_Δ_* significantly (**Fig. 5E, F**); among the podocyte treatments, cyclosporine A, tacrolimus and erlotinib significantly raised α, whereas adriamycin did not change it significantly (**Fig. 5E**).

Stiffer cells were less fluid within every line and experiment, yet a line’s mean stiffness did not predict its mean fluidity (**Fig. 5D**): the relationship holds within a population while its level differs between cell types, consistent with stiffness and fluidity as separate dimensions of the mechanical state. Together, these data show that *β_Δ_* adds a fluidity axis to any stiffness map, including archived ones, placing cell types and their drug responses in a common mechanical state space.

## Discussion

In this study, we showed that the separation between the approach and retract curves near the turnaround of a standard AFM indentation force curve encodes the power-law exponent typically measured in a stress relaxation test. *β_Δ_*, fitted to this separation with the amplitude fixed at the peak force and corrected for hydrodynamic drag on the AFM cantilever, agreed with *β*_hold_ as closely as the elastic modulus agreed between measurements, reproduced the direction of every significant drug effect on *β*_hold_, resolved lower fluidity over the thickest part of MDCK cells than at the periphery, and placed archived force maps of several cell types in distinct regions of a common stiffness and fluidity state space.

This approach has several advantages. First, it requires no change to how force maps are acquired. Adding a hold to every indentation to map relaxation lengthened acquisition more than fivefold in our experiments, whereas *β_Δ_* is read from the curves that give the elastic modulus, including force maps acquired before the analysis existed (**Fig. 5D–F**). The agreement with *β*_hold_ follows from where *β_Δ_* is read. At the turnaround the indentation rate reverses sign, and the force on the retract falls below the force on the approach by the relaxation accumulated during the ramp, which Ting’s solution predicts from the indentation history. The last 250 nm before the turnaround take about 25 ms at our speed, and the hold fit for *β*_hold_ covers the first 100 ms of the hold. Both read relaxation on tens of milliseconds, over which the two exponents also matched in value; over longer hold intervals *β*_hold_ decreased while the ranking of cells and the drug effects held (**Fig. S4**), and the turnaround acted as a brief relaxation test embedded in every curve. Moreover, the agreement held for every part of the hold that was fitted, from the first 25 ms to the full 5 s, as did the direction and significance of the drug effects (**Figs. S4**, S6), which suggests that under the power-law assumption, dissipation near the turnaround captures the dominant contribution to relaxation over this range of times. Because the fit window ends at the turnaround, far from the pull-off region of the retract, adhesion does not enter it, and the drag is removed empirically. Second, by fitting only the region near the turnaround instead of Ting’s solution over the whole curve (6,19), *β_Δ_* reports the local viscoelasticity of the material probed at the deepest point of each indentation, which allows fluidity to be mapped within single cells (**Fig. 4**). The deepest point is also where the glass beneath a thin cell affects the force most; in finite-element simulations of cells on glass, *β_Δ_* changed by at most 5% whereas Hertzian-fitted *E*_app_ changed by up to 54% (**Fig. S23**). Third, with the amplitude and the drag fixed empirically, β is the only fitted parameter, and *β_Δ_* was robust to the contact point, the drag correction and the fit window, and agreed with *β*_hold_ at least as closely as published whole-curve fits, at a small fraction of their computing time (**Fig. S10**). β should also be less sensitive than a modulus to the spring constant, tip calibration and substrate effects, and it may compare more readily across instruments and laboratories. Finally, *β_Δ_* is implemented in an updated release of COBRA (24), our open-source machine-learning based software for automatically processing AFM force curves, which is faster than the published version, and it also measures adhesion with the drag removed (**Fig. S12**). Across the control cells, adhesion work correlated weakly with both readouts (Spearman ρ = −0.31 with *E*_pw_ and 0.23 with *β_Δ_*): more adhesive cells were softer and more fluid, and the same curves could add an adhesion axis to this state space.

LatA softened the cells and raised *β_Δ_*, and it did so along the control relationship. Under an AFM tip, the actin cortex is the first load-bearing structure reached, and actin disruption lowers the measured stiffness where microtubule disruption does not (40,41). Partial loss of the cortex therefore reads as a first-order change in the structure that sets the relationship between stiffness and fluidity in control cells, and the cells move along it, consistent with the coupling reported across cells (42) and across interventions that modify the actin cytoskeleton (22). Bleb also softened the cells to a lesser extent and raised *β_Δ_*, but moved them off the relationship, as discussed below. That Bleb lowered *E*_pw_ without a significant change in *E*_app_ likely reflects the smaller number of Bleb experiments and differences in the initial state of the cells rather than a depth-specific effect, as *E*_app_ changed in the same direction. The effects of Noco and Pac are harder to interpret as direct effects on their target network, because microtubules contribute to the mechanics of the cell in two ways that these drugs cannot separate. Microtubules bear load as part of the cytoskeleton, and they also sequester the RhoA exchange factor GEF-H1, which is released and activated when they depolymerize (43,44). Released GEF-H1 activates RhoA and ROCK, which raise myosin II contractility and remodel the actin cytoskeleton. A treatment that dissolves microtubules, therefore, perturbs the actin network through signaling as well as the microtubule network through structure. As a signaling cascade, this response develops over space and time, and how far it changes the mechanics at the cortex likely depends on the cytoskeletal state of each cell before treatment and on the cell type. The two microtubule drugs moved cells in opposite directions: Noco, which depolymerizes microtubules, stiffened cells and lowered *β_Δ_*, as expected if released GEF-H1 raised contractility, whereas Pac, which stabilizes them and should leave GEF-H1 bound, left stiffness unchanged. The microtubule drugs also produced the smallest effects of the five treatments, consistent with a structural loss partly offset by the contractility it triggers; separating the two contributions lies beyond this study. Hyperosmotic stress also activates GEF-H1 and RhoA in kidney tubular cells (45), and part of the stiffening by mannitol may likewise reflect contractility as well as the loss of water.

Mannitol stiffened the cells more than twofold and still raised *β_Δ_*, disrupting the relationship between stiffness and fluidity seen in control cells (**Fig. 5A**; **Fig. S22D–F**), possibly due to its disproportionate effect on cytoplasmic viscosity or loss modulus. This observation disagrees with previous work on osmotically compressed cells, which became stiffer and relaxed more slowly, like a colloidal suspension approaching a glass transition (46). We hypothesize that the disagreement comes from where the response was observed. Mannitol-treated cells were indented less deeply, their *β_Δ_* was read over the last 100 nm before the turnaround, and mannitol shifted *β_Δ_* over the tallest part of the cell, a proxy for the region over the nucleus (**Fig. 4**). Such disagreement shows why depth- and spatially resolved measurements are insightful for comprehensively interpreting the specific changes that a perturbation produces. How the mannitol response develops with time and concentration is not well characterized, and the mechanism is relatively unexplored. Volume loss leaves excess membrane, and a slack membrane over a compacted cytoplasm would dissipate energy at the surface without the interior becoming more fluid (47,48). Whether the change lies in the cortex, in the nucleus beneath it or in both cannot be separated with one force trigger. Multi-harmonic AFM mapping has resolved sub-nuclear structures in living cells (49), which could separate these contributions.

Previous work has mostly found stiffness and fluidity bound to a single relation: stiffer cells have smaller power-law exponents (21,42), and the mechanics of cells under many interventions collapse onto master curves set by a single parameter (7,22). Our results suggest that the answer depends on the perturbation. We propose that each cell type occupies its own distribution of stiffness and fluidity, a basin on an energy landscape whose accessible states follow one relationship between the two properties. A perturbation can act on this basin in two ways: some treatments move cells within it, whereby the treated cells cluster in one part of the basin and their bulk properties change, but they follow the same relationship as control cells. Noco, for example, acted this way (**Fig. S22D, E**); LatA and Pac shifted cells above the control relationship by small margins at the tested doses, too small to place them in either group with confidence. Other treatments excite cells out of the control basin into a neighboring one, whose states follow a different relationship. Bleb and mannitol acted this way: cells treated with either were more fluid than the control relationship predicts at every stiffness, and the relationship among the treated cells was shallower (**Fig. S22D–F**), as expected if the population had settled onto a different relationship rather than moved along the control one. We read these relationships at one time after treatment, at the cortex and by AFM. Followed through space and time, stiffness and fluidity may still obey one invariant relationship, and the departure we observe may be a transient or a layer that a single force trigger does not resolve.

Across cell types, the relationship held within each line while its level differed between them (**Fig. 5D**). We hypothesize that this level is broadly set by, or at least correlated with, abundance of the major cytoskeletal polymers and their crosslinkers. As such, measured at the protein level, these molecules should predict where a cell type sits in this state space, and the abundance of their regulators, from specific GEFs, GAPs, kinases and phosphatases to the broad regulators above them, likely carries further information while also perturbing the direct relationship. Podocytes, with their dense actin cytoskeleton, as the stiffest and least fluid cells fit this picture, but the test is a correlation of proteome against position across cell types, which is beyond the scope of this study. Underlying this work is the hypothesis that the mechanical state of a cell is set by the state of its cytoskeleton. We hypothesize that the architecture of the actin, microtubule and intermediate filament networks and the position of the nucleus determine most of the stiffness and fluidity read at the cortex, not as bulk values but as a three-dimensional map of both properties, and that a map of these structures should predict the map of mechanics.

Our study has a number of limitations. With a single force trigger, indentation depth is set by how the modulus changes with depth at each point of the map, and stiffer locations are read at shallower depths. *β_Δ_* changed only slightly with depth when we stepped the trigger at single locations, far less than the drug effects (**Fig. S22A–C**), but each *β_Δ_* integrates over the whole column of material under the tip at the turnaround, weighted toward the deepest material. In addition, *β_Δ_* assumes a homogeneous, linearly viscoelastic half-space, whereas cells are layered, finite in thickness and rest on a rigid substrate (39,50). Even so, the drug effects were large enough to hold regardless of the depth at which each cell was read, which supports the survey of the mechanical state space under one force trigger. Maps of *β_Δ_* at several depths would show how fluidity changes with depth across the cell, in the cumulative sense in which depth-sensing analysis reads the modulus (50). As *β_Δ_* is fitted to Ting’s solution computed from each curve’s recorded indentation history, a correction for the substrate, given the local thickness of the cell, could be built into this fit, as has been done for power-law fits to force–distance curves (19,39,51). Resolving the fluidity of individual layers, and with it the three-dimensional heterogeneity of the cell, would additionally require layered contact models and indentation at several depths at each location. Spherical probes, whose larger contact area makes the first contact easier to locate, could also resolve the contact point more cleanly, provided the sphere is small enough that poroelastic flow in the cytoplasm can still be neglected (52).

## Conclusion

The newly defined *β_Δ_* adds a measure of fluidity to standard AFM force maps. Read from the separation between the approach and retract curves near the turnaround, it agreed with stress relaxation measured with a hold, reproduced the direction of every significant drug effect on *β*_hold_, and resolved local differences in fluidity within single cells, at no additional acquisition cost and with a single fitted parameter. Measured on the same curves as stiffness, *β_Δ_* lets any AFM indentation map test whether a perturbation shifts cells along the relationship between stiffness and fluidity of control cells or disrupts it, and in MDCK cells this depended on the perturbation. The analysis also applies retrospectively to force maps already collected, and the mechanical state space it surveys under one force trigger could also be surveyed across depth, as a function of depth into the cortex or of relative height in the cell, to locate where a perturbation changes the mechanics of the cell. Implemented in open-source software and applicable to existing data, *β_Δ_* can help advance the study of cell biomechanics and mechanobiology, and the approach may extend to other forms of indentation testing.

## Supporting information

Table S2 (per-map summary statistics)

## Data availability

The AFM force maps and single force curves of this study, converted to HDF5, the per-map outputs of COBRA, the phase-contrast images and cell segmentation masks, the analysis code that produces every figure and table, including the finite-element code, and the updated release of COBRA (v2.2.0) will be deposited on Zenodo upon publication. COBRA is maintained at https://github.com/jhaydak3/AFM_ML (24).

## Author contributions

J.H. and E.U.A. designed research; J.H., E.U.A. and E.M.C. performed AFM experiments; J.H. and J.M.W. performed cell culture; J.M.W. fixed, stained and mounted coverslips for imaging; J.H. performed confocal imaging, analyzed data, and contributed analytic tools; J.H. and E.U.A. wrote the manuscript; all authors reviewed the manuscript.

## Acknowledgments

This study was funded by NIH grants R01 DK118222 (E.U.A.) and TL1 DK136048 (J.H.). AFM measurements were performed at the Mount Sinai Atomic Force Microscopy Core Facility, which was funded by NIH S10 RR027609 (K.D.C.). We thank Dr. G. Luca Gusella for the MDCK II cells.

## References

1. Radmacher, M. 2002. Measuring the elastic properties of living cells by the atomic force microscope. Methods Cell Biol. 68:67–90, doi: 10.1016/s0091-679x(02)68005-7.

2. Haase, K., and A. E. Pelling. 2015. Investigating cell mechanics with atomic force microscopy. J R Soc Interface. 12(104):20140970, doi: 10.1098/rsif.2014.0970.

3. Krieg, M., G. Fläschner, D. Alsteens, B. M. Gaub, W. H. Roos, G. J. L. Wuite, H. E. Gaub, C. Gerber, Y. F. Dufrêne, and D. J. Müller. 2018. Atomic force microscopy-based mechanobiology. Nat Rev Phys. 1(1):41–57, doi: 10.1038/s42254-018-0001-7.

4. Alcaraz, J., L. Buscemi, M. Grabulosa, X. Trepat, B. Fabry, R. Farre, and D. Navajas. 2003. Microrheology of human lung epithelial cells measured by atomic force microscopy. Biophys J. 84(3):2071–2079, doi: 10.1016/S0006-3495(03)75014-0.

5. Nawaz, S., P. Sanchez, K. Bodensiek, S. Li, M. Simons, and I. A. Schaap. 2012. Cell visco-elasticity measured with AFM and optical trapping at sub-micrometer deformations. PLoS One. 7(9):e45297, doi: 10.1371/journal.pone.0045297.

6. Efremov, Y. M., W. H. Wang, S. D. Hardy, R. L. Geahlen, and A. Raman. 2017. Measuring nanoscale viscoelastic parameters of cells directly from AFM force-displacement curves. Sci Rep. 7(1):1541, doi: 10.1038/s41598-017-01784-3.

7. Fabry, B., G. N. Maksym, J. P. Butler, M. Glogauer, D. Navajas, and J. J. Fredberg. 2001. Scaling the microrheology of living cells. Phys Rev Lett. 87(14):148102, doi: 10.1103/PhysRevLett.87.148102.

8. Kollmannsberger, P., and B. Fabry. 2011. Linear and Nonlinear Rheology of Living Cells. Annu. Rev. Mater. Res. 41(1):75–97, doi: 10.1146/annurev-matsci-062910-100351.

9. Balland, M., N. Desprat, D. Icard, S. Fereol, A. Asnacios, J. Browaeys, S. Henon, and F. Gallet. 2006. Power laws in microrheology experiments on living cells: Comparative analysis and modeling. Phys Rev E Stat Nonlin Soft Matter Phys. 74(2 Pt 1):021911, doi: 10.1103/PhysRevE.74.021911.

10. Wu, P. H., D. R. Aroush, A. Asnacios, W. C. Chen, M. E. Dokukin, B. L. Doss, P. Durand-Smet, A. Ekpenyong, J. Guck, N. V. Guz, P. A. Janmey, J. S. H. Lee, N. M. Moore, A. Ott, Y. C. Poh, R. Ros, M. Sander, I. Sokolov, J. R. Staunton, N. Wang, G. Whyte, and D. Wirtz. 2018. A comparison of methods to assess cell mechanical properties. Nat Methods. 15(7):491–498, doi: 10.1038/s41592-018-0015-1.

11. Hertz, H. 1882. Ueber die Berührung fester elastischer Körper. J. Reine Angew. Math. 92:156–171, doi: 10.1515/crll.1882.92.156.

12. Sneddon, I. N. 1965. The relation between load and penetration in the axisymmetric boussinesq problem for a punch of arbitrary profile. International Journal of Engineering Science. 3(1):47–57, doi: 10.1016/0020-7225(65)90019-4.

13. Lee, E. H., and J. R. M. Radok. 1960. The Contact Problem for Viscoelastic Bodies. Journal of Applied Mechanics. 27(3):438–444, doi: 10.1115/1.3644020.

14. Ting, T. C. T. 1966. The Contact Stresses Between a Rigid Indenter and a Viscoelastic Half-Space. Journal of Applied Mechanics. 33(4):845–854, doi: 10.1115/1.3625192.

15. Desprat, N., A. Richert, J. Simeon, and A. Asnacios. 2005. Creep function of a single living cell. Biophys J. 88(3):2224–2233, doi: 10.1529/biophysj.104.050278.

16. Bruckner, B. R., H. Noding, and A. Janshoff. 2017. Viscoelastic Properties of Confluent MDCK II Cells Obtained from Force Cycle Experiments. Biophys J. 112(4):724–735, doi: 10.1016/j.bpj.2016.12.032.

17. Moreno-Flores, S., R. Benitez, M. d. Vivanco, and J. L. Toca-Herrera. 2010. Stress relaxation and creep on living cells with the atomic force microscope: a means to calculate elastic moduli and viscosities of cell components. Nanotechnology. 21(44):445101, doi: 10.1088/0957-4484/21/44/445101.

18. Efremov, Y. M., A. I. Shpichka, S. L. Kotova, and P. S. Timashev. 2019. Viscoelastic mapping of cells based on fast force volume and PeakForce Tapping. Soft Matter. 15(27):5455–5463, doi: 10.1039/c9sm00711c.

19. Garcia, P. D., C. R. Guerrero, and R. Garcia. 2020. Nanorheology of living cells measured by AFM-based force-distance curves. Nanoscale. 12(16):9133–9143, doi: 10.1039/c9nr10316c.

20. Abuhattum, S., D. Mokbel, P. Muller, D. Soteriou, J. Guck, and S. Aland. 2022. An explicit model to extract viscoelastic properties of cells from AFM force-indentation curves. iScience. 25(4):104016, doi: 10.1016/j.isci.2022.104016.

21. Tejedor, J. R., and R. Garcia. 2025. High-Throughput Nanorheology of Living Cells Powered by Supervised Machine Learning. Adv Intell Syst. 7(8):2400867, doi: 10.1002/aisy.202400867.

22. Laudadio, R. E., E. J. Millet, B. Fabry, S. S. An, J. P. Butler, and J. J. Fredberg. 2005. Rat airway smooth muscle cell during actin modulation: rheology and glassy dynamics. Am J Physiol Cell Physiol. 289(6):C1388–1395, doi: 10.1152/ajpcell.00060.2005.

23. Hutter, J. L., and J. Bechhoefer. 1993. Calibration of atomic-force microscope tips. Review of Scientific Instruments. 64(7):1868–1873, doi: 10.1063/1.1143970.

24. Haydak, J., and E. U. Azeloglu. 2025. Automated atomic force microscopy analysis using convolutional and recurrent neural networks. Biophys J. 124(12):1891–1901, doi: 10.1016/j.bpj.2025.05.005.

25. Azeloglu, E. U., and K. D. Costa. 2011. Atomic force microscopy in mechanobiology: measuring microelastic heterogeneity of living cells. Methods Mol Biol. 736:303–329, doi: 10.1007/978-1-61779-105-5_19.

26. Bhattacharya, S., A. Ettela, J. Haydak, C. M. Hobson, A. Stern, M. Yoo, T. L. Chew, G. L. Gusella, E. J. Gallagher, J. C. Hone, and E. U. Azeloglu. 2024. A high-throughput microfabricated platform for rapid quantification of metastatic potential. Sci Adv. 10(33):eadk0015, doi: 10.1126/sciadv.adk0015.

27. Venables, W. N., and B. D. Ripley. 2002. Modern Applied Statistics with S. *Springer New York, New York*, NY. doi: 10.1007/978-0-387-21706-2.

28. Pachitariu, M., M. Rariden, and C. Stringer. 2025. Cellpose-SAM: superhuman generalization for cellular segmentation. bioRxiv. doi: 10.1101/2025.04.28.651001.

29. Stringer, C., T. Wang, M. Michaelos, and M. Pachitariu. 2021. Cellpose: a generalist algorithm for cellular segmentation. Nat Methods. 18(1):100–106, doi: 10.1038/s41592-020-01018-x.

30. van Elteren, P. H. 1960. On the combination of independent two sample tests of Wilcoxon. Bull Int Stat Inst. 37:351–361.

31. Guo, M., A. F. Pegoraro, A. Mao, E. H. Zhou, P. R. Arany, Y. Han, D. T. Burnette, M. H. Jensen, K. E. Kasza, J. R. Moore, F. C. Mackintosh, J. J. Fredberg, D. J. Mooney, J. Lippincott-Schwartz, and D. A. Weitz. 2017. Cell volume change through water efflux impacts cell stiffness and stem cell fate. Proc Natl Acad Sci U S A. 114(41):E8618–E8627, doi: 10.1073/pnas.1705179114.

32. Hoffmann, E. K., I. H. Lambert, and S. F. Pedersen. 2009. Physiology of cell volume regulation in vertebrates. Physiol Rev. 89(1):193–277, doi: 10.1152/physrev.00037.2007.

33. Lopez-Alonso, J., M. Eroles, S. Janel, M. Berardi, J. L. Pellequer, V. Dupres, F. Lafont, and F. Rico. 2023. PyFMLab: Open-source software for atomic force microscopy microrheology data analysis. Open Res Eur. 3:187, doi: 10.12688/openreseurope.16550.2.

34. Crick, S. L., and F. C. Yin. 2007. Assessing micromechanical properties of cells with atomic force microscopy: importance of the contact point. Biomech Model Mechanobiol. 6(3):199–210, doi: 10.1007/s10237-006-0046-x.

35. Benitez, R., S. Moreno-Flores, V. J. Bolos, and J. L. Toca-Herrera. 2013. A new automatic contact point detection algorithm for AFM force curves. Microsc Res Tech. 76(8):870–876, doi: 10.1002/jemt.22241.

36. Chang, Y. R., V. K. Raghunathan, S. P. Garland, J. T. Morgan, P. Russell, and C. J. Murphy. 2014. Automated AFM force curve analysis for determining elastic modulus of biomaterials and biological samples. J Mech Behav Biomed Mater. 37:209–218, doi: 10.1016/j.jmbbm.2014.05.027.

37. Gavara, N. 2016. Combined strategies for optimal detection of the contact point in AFM force-indentation curves obtained on thin samples and adherent cells. Sci Rep. 6:21267, doi: 10.1038/srep21267.

38. Lee, J. J., S. Rao, G. Kaushik, E. U. Azeloglu, and K. D. Costa. 2018. Dehomogenized Elastic Properties of Heterogeneous Layered Materials in AFM Indentation Experiments. Biophys J. 114(11):2717–2731, doi: 10.1016/j.bpj.2018.04.036.

39. Garcia, P. D., and R. Garcia. 2018. Determination of the viscoelastic properties of a single cell cultured on a rigid support by force microscopy. Nanoscale. 10(42):19799–19809, doi: 10.1039/c8nr05899g.

40. Rotsch, C., and M. Radmacher. 2000. Drug-induced changes of cytoskeletal structure and mechanics in fibroblasts: an atomic force microscopy study. Biophys J. 78(1):520–535, doi: 10.1016/S0006-3495(00)76614-8.

41. Salbreux, G., G. Charras, and E. Paluch. 2012. Actin cortex mechanics and cellular morphogenesis. Trends Cell Biol. 22(10):536–545, doi: 10.1016/j.tcb.2012.07.001.

42. Hecht, F. M., J. Rheinlaender, N. Schierbaum, W. H. Goldmann, B. Fabry, and T. E. Schaffer. 2015. Imaging viscoelastic properties of live cells by AFM: power-law rheology on the nanoscale. Soft Matter. 11(23):4584–4591, doi: 10.1039/c4sm02718c.

43. Krendel, M., F. T. Zenke, and G. M. Bokoch. 2002. Nucleotide exchange factor GEF-H1 mediates cross-talk between microtubules and the actin cytoskeleton. Nat Cell Biol. 4(4):294–301, doi: 10.1038/ncb773.

44. Chang, Y. C., P. Nalbant, J. Birkenfeld, Z. F. Chang, and G. M. Bokoch. 2008. GEF-H1 couples nocodazole-induced microtubule disassembly to cell contractility via RhoA. Mol Biol Cell. 19(5):2147–2153, doi: 10.1091/mbc.e07-12-1269.

45. Ly, D. L., F. Waheed, M. Lodyga, P. Speight, A. Masszi, H. Nakano, M. Hersom, S. F. Pedersen, K. Szaszi, and A. Kapus. 2013. Hyperosmotic stress regulates the distribution and stability of myocardin-related transcription factor, a key modulator of the cytoskeleton. Am J Physiol Cell Physiol. 304(2):C115–127, doi: 10.1152/ajpcell.00290.2012.

46. Zhou, E. H., X. Trepat, C. Y. Park, G. Lenormand, M. N. Oliver, S. M. Mijailovich, C. Hardin, D. A. Weitz, J. P. Butler, and J. J. Fredberg. 2009. Universal behavior of the osmotically compressed cell and its analogy to the colloidal glass transition. Proc Natl Acad Sci U S A. 106(26):10632–10637, doi: 10.1073/pnas.0901462106.

47. Pietuch, A., B. R. Bruckner, and A. Janshoff. 2013. Membrane tension homeostasis of epithelial cells through surface area regulation in response to osmotic stress. Biochim Biophys Acta. 1833(3):712–722, doi: 10.1016/j.bbamcr.2012.11.006.

48. Roffay, C., G. Molinard, K. Kim, M. Urbanska, V. Andrade, V. Barbarasa, P. Nowak, V. Mercier, J. Garcia-Calvo, S. Matile, R. Loewith, A. Echard, J. Guck, M. Lenz, and A. Roux. 2021. Passive coupling of membrane tension and cell volume during active response of cells to osmosis. Proc Natl Acad Sci U S A. 118(47), doi: 10.1073/pnas.2103228118.

49. Efremov, Y. M., D. M. Suter, P. S. Timashev, and A. Raman. 2022. 3D nanomechanical mapping of subcellular and sub-nuclear structures of living cells by multi-harmonic AFM with long-tip microcantilevers. Sci Rep. 12(1):529, doi: 10.1038/s41598-021-04443-w.

50. Pogoda, K., J. Jaczewska, J. Wiltowska-Zuber, O. Klymenko, K. Zuber, M. Fornal, and M. Lekka. 2012. Depth-sensing analysis of cytoskeleton organization based on AFM data. Eur Biophys J. 41(1):79–87, doi: 10.1007/s00249-011-0761-9.

51. Moura, A. L. D., J. R. Tejedor, F. M. Espinosa, L. A. Dominguez, J. S. de Sousa, and R. Garcia. 2025. Evidence of the bottom stiffness effect on atomic force microscopy-based cell mechanobiology. Nanoscale. 17(24):14897–14903, doi: 10.1039/d5nr01236h.

52. Moeendarbary, E., L. Valon, M. Fritzsche, A. R. Harris, D. A. Moulding, A. J. Thrasher, E. Stride, L. Mahadevan, and G. T. Charras. 2013. The cytoplasm of living cells behaves as a poroelastic material. Nat Mater. 12(3):253–261, doi: 10.1038/nmat3517.

53. Savitzky, A., and M. J. E. Golay. 1964. Smoothing and Differentiation of Data by Simplified Least Squares Procedures. Anal. Chem. 36(8):1627–1639, doi: 10.1021/ac60214a047.

54. Hothorn, T., K. Hornik, M. A. van de Wiel, and A. Zeileis. 2008. Implementing a Class of Permutation Tests: The coin Package. J. Stat. Soft. 28(8), doi: 10.18637/jss.v028.i08.

55. Bauer, D. F. 1972. Constructing Confidence Sets Using Rank Statistics. Journal of the American Statistical Association. 67(339):687–690, doi: 10.1080/01621459.1972.10481279.

56. Baratta, I. A., J. P. Dean, J. S. Dokken, M. Habera, J. S. Hale, C. N. Richardson, M. E. Rognes, M. W. Scroggs, N. Sime, and G. N. Wells. 2023. DOLFINx: The next generation FEniCS problem solving environment. Zenodo. doi: 10.5281/zenodo.10447666. Supporting citations: references (53–56) appear in the supporting material.

