## Supporting Material (supplemental methods, Figures S1-S23, Table S1) for "Simultaneous mapping of cell stiffness and fluidity from standard AFM indentation"

#### Cell culture

MDCK II cells (originally from Dr. W. James Nelson) were a generous gift from Dr. G. Luca Gusella. Cells were cultured in DMEM/F12 (1:1, with L-glutamine and 2.438 g/L sodium bicarbonate; Gibco 11320-033) supplemented with 5% fetal bovine serum at 37 °C and 5% CO2 and passaged with 0.25% trypsin. For both imaging and AFM experiments, cells were seeded onto #1.5 glass coverslips that had been treated with air plasma and coated with collagen I (100 µg/mL) for 1 h.

#### Drug treatments

Cells were pretreated for 20 min and then probed by AFM for up to approximately 45 min in drug-containing culture medium. Treatments were latrunculin A (100 nM; Cayman Chemical 10010630), nocodazole (10 µM; Cayman 13857), paclitaxel (10 µM; Cayman 10461), para-aminoblebbistatin (10 µM; Cayman 22699; referred to as blebbistatin or Bleb throughout) and D-mannitol (500 mM, Sigma-Aldrich M1902; added to the culture medium of about 300 mOsm/kg, a nominal osmolality of about 800 mOsm/kg). Drugs were diluted from stocks in DMSO or ethanol, and controls received the matching vehicle. Each experiment measured one or more vehicle control dishes and one or more drug dishes on the same day with the same cantilever.

#### AFM indentation mapping

Measurements were made on an MFP-3D-BIO atomic force microscope (Asylum Research) mounted on an Olympus IX-81 inverted microscope, in culture medium. Briefly, 18 mm #1.5 coverslips were attached to a 50 × 9 mm polystyrene Petri dish (Falcon 351006, Corning) with vacuum grease. Probes were XNC12/Cr-Au BS (MikroMasch), using the triangular silicon nitride cantilever with a nominal spring constant of 0.08 N/m (nominal resonance 17 kHz, length 200 μm) and a pyramidal tip of nominal radius < 10 nm (modeled as 10 nm), height 3.5 μm and half-angle 35° (full cone angle 70°). Before each experiment the optical lever sensitivity was calibrated on glass, and the spring constant was measured by the thermal noise method (23); the values for every experiment are listed in Table S1 (spring constant 0.040–0.059 N/m, optical lever sensitivity 26–69 nm/V).

Force maps (mostly 16 × 16 points over a 75 μm field, resulting in 5 μm spatial resolution; or 4 × 4 to 20 × 20 points over 15–90 μm) used a 5 μm ramp at 1 Hz (10 μm/s), sampled at 2 kHz and triggered at 75 nm of cantilever deflection. In hold maps, the piezo was held at the turnaround for 5 s to record force relaxation, and each hold map was paired with a no-hold map of the same field taken immediately before or after. Acquisition time per curve was the time from the start of a 16 × 16 map, recorded by the instrument, to the start of the next map of the same session, divided by its 256 curves, for every complete map followed by another (median over maps).

#### AFM data processing

Asylum force maps (.ARDF) and single force curves (.ibw; the glass presses for the drag coefficient and the repeated indentations at one location) were converted to HDF5 and processed with COBRA (Convolutional Bidirectional Recurrent Architecture) (24) in its updated release (v2.1.0) in MATLAB R2024b as previously described; this release reads .ARDF and .ibw files and JPK force maps directly. For each curve, COBRA's convolutional-recurrent network placed the contact point on the approach, and a second network returned the probability that the curve was of poor quality. Curves with a probability of poor quality of 0.95 or more were excluded, a threshold chosen because lower values rejected the softest curves preferentially. The apparent modulus $E_{\mathrm{app}}$ and the depth-dependent pointwise modulus $E_{\mathrm{pw}}(\delta)$, where $\delta$ is the indentation depth, were computed as previously described (24,25), with the tip modeled as a blunted cone of radius 10 nm and half-angle 35°. $E_{\mathrm{pw}}$ was read at $\delta = 500$ nm. In the representative maps (**Fig. S5**), $E_{\mathrm{pw}}$ of mannitol-treated cells was read at 300 nm, a depth reached by 92% of their indentations against 73% for 500 nm. α, the depth dependence of $E_{\mathrm{pw}}$, was the slope of $\ln E_{\mathrm{pw}}$ against $\ln \delta$ beyond 100 nm.

#### Hydrodynamic drag

For each cantilever, the drag coefficient b was measured on glass in the experimental medium as the approach-retract force gap 0.25–0.35 µm above contact divided by the sum of the approach and retract speeds; medium supplemented with mannitol was measured separately. Every viscoelastic fit subtracts b × the speed measured on that curve.

#### Viscoelastic exponents

Relaxation was described by a power law, $E(t) = E_0 t^{-\beta}$, with the indentation history entering through the Ting/Lee-Radok hereditary integral for a cone (force proportional to $\delta^2$) (6,13,14). $\beta_{\Delta}$ (no-hold curves) was fitted to the separation between approach and retract force at equal distance back from the turnaround, $\Delta F(w) = F_{\mathrm{max}} \Delta \hat{F}(w; \beta) + c$, where $\delta_{\mathrm{max}}$ is the indentation depth at the turnaround, $w = (\delta_{\mathrm{max}} - \delta)/\delta_{\mathrm{max}}$ is the depth deficit, the amplitude is fixed at the peak force $F_{\mathrm{max}}$ and $c$ is the drag offset. $\Delta \hat{F}$ is the same separation computed from Ting's solution for loading and unloading (14), driven by each curve's measured indentation history $\delta(t)$ and normalized to the force at the turnaround. For a cone under a symmetric triangle in $\delta$, the solution has a closed form:

$$g(w; \beta) = (1 - w)^{2-\beta} - (1 + w)^{2-\beta} I_x(2, 1 - \beta) \tag{1}$$

where $x = \frac{1-(\lambda-1)w}{1+w}$, $\lambda = 2^{1/(1-\beta)}$ and $I_x(a, b)$ is the regularized incomplete beta function; $g$ has no parameter other than $\beta$. Integrated over the whole press, the same solution gives the energy lost as a fraction of the work put in, $(3 - \beta) \int_0^1 g \, dw$ (**Fig. 1E**). The fit used the last 250 nm of indentation before the turnaround (a depth deficit of 0–250 nm, the notation used in the figures) and was confined to deficits of at most 40% of the indentation depth, within which the retract remains in contact; a curve indented less than 625 nm was therefore not fitted at this window. Mannitol-treated cells were stiffer and, under the fixed force trigger, often indented less than this, and mannitol $\beta_{\Delta}$ and its same-day controls were fitted over the last 100 nm (**Fig. S2**). $\beta_{\text{hold}}$ (hold curves) was fitted to the force relaxation during the first 100 ms of the hold, the power law convolved with the measured indentation history $\delta(s)$ through ramp and hold, the amplitude fixed so the model passes through the turnaround force:

$$F(t) = F_{\max} \frac{\int_0^t (t-s)^{-\beta} d\delta^2(s)}{\int_0^{t_m} (t_m-s)^{-\beta} d\delta^2(s)} \tag{2}$$

for $t \geq t_m$, where $t_m$ is the end of the ramp. Hold curves whose force rose over the hold (median of the last 10% above the median of the first 10%) were excluded (252 of 16,562 hold curves on cells with a fitted exponent, 1.5%).

$\delta(t)$ was smoothed on each branch with a 15-sample, second-order Savitzky-Golay filter (53). For $\beta_{\Delta}$, the smoothed indentation history was resampled with cubic splines (SciPy CubicSpline) onto a time grid four times finer than the recording, and Ting's solution was evaluated on this grid. During loading, the hereditary integral was computed as a discrete convolution of the increments of $\delta^2$ with the exact integral of the power-law kernel over each time step. During unloading, the auxiliary time $t_1$ of Ting's solution was found at every step as the time at which the hereditary integral of $\dot{\delta}$ changes sign, located within its time step. The modeled approach and retract forces were normalized to the force at the turnaround and interpolated onto 120 depth deficits spanning the fit window, and $\beta$ was found by bounded scalar minimization of the summed squared residuals (SciPy minimize_scalar, bounds $10^{-6}$ to 0.9). For $\beta_{\text{hold}}$, Eq. 2 was evaluated on the measured history at 300 log-spaced times from the first sample of the hold to the end of the fit interval, and $\beta$ was found the same way (bounds 0.001 to 0.95). Fits were run in Python 3.12.7 with NumPy 1.26.4 and SciPy 1.14.1.

#### Archived force maps

We analyzed force maps from previous AFM studies in our laboratory, using curves recorded without a hold: human cancer cell lines (HepG2, Huh7, LCC6, LM24, MDA-MB-468 and MCF7) (26), wild-type murine immortalized collecting duct epithelial cells, and human immortalized podocytes, untreated or treated with adriamycin (doxorubicin hydrochloride injection, Pfizer NDC 0069-3032-20; 500 ng/mL), erlotinib (Selleck Chemicals; 2 μM), cyclosporine A (Abcam ab120114; 100 nM) or tacrolimus (Abcam ab120223; 100 nM). $\beta_{\Delta}$ was fitted over the last 250 nm for every set. These maps were acquired on the same instrument with pyramidal tips, modeled as blunted cones of apex radius 40–42 nm and half-angle 35°, at 10 μm/s (the podocytes, one collecting duct experiment and one cancer cell experiment) or 20 μm/s (the other cancer cell and collecting duct experiments), with cantilevers of 0.07–0.20 N/m; as no glass presses were recorded in those studies, the drag offset of each session was estimated from its own rigid curves: the median approach-retract gap of the curves whose approach slope at the turnaround was at least 0.95 of the cantilever deflection, computed per session and speed. The region that each cell type occupies in **Fig. 5D** is the smallest area holding half of its untreated cells, taken from a two-dimensional kernel density estimate on $\log E_{\mathrm{pw}}$ and $\beta_{\Delta}$ with normal-reference bandwidths (R package MASS) (27).

#### Cell assignment and zones within cells

The phase-contrast image of each mapped field, acquired through the 20× phase-contrast objective of the Olympus IX-81, was registered to the force-map coordinates. Cells were first segmented with the Cellpose-SAM base model (cpsam; Cellpose v4.0.8) (28,29), and the segmentation of the indented region was then corrected and verified manually. Each indentation was assigned to the cell occupying the majority of its grid square. A cell's value was the mean of its indentations on the scale used for analysis (the geometric mean for moduli, the arithmetic mean for $\beta$), and cells with at least three indentations were analyzed.

For the subcellular zones in **Fig. 4**, each indentation was located by the pixel at the center of its grid square. Its distance from the cell edge, from a Euclidean distance transform of the cell mask, was divided by the largest distance in that cell, and indentations at or beyond halfway to the innermost point formed the center and the rest the periphery; the tallest third of a cell's indentations in a map, ranked by the height of the contact point above the lowest contact point of the map, formed the tall zone and the rest of the cell the other. A zone value was the mean of at least two indentations, and cells with both zones were analyzed.

#### Immunofluorescence and confocal microscopy

Cells on 12 or 18 mm #1.5 coverslips were treated with latrunculin A, nocodazole or paclitaxel for 30 or 60 min, vehicle (DMSO) for 45 min, blebbistatin for 30, 45 or 60 min, or mannitol for 0, 15, 30, 45 or 60 min, at the concentrations used for AFM, and fixed in 4% paraformaldehyde with 0.1% glutaraldehyde, prewarmed to 37 °C, for 15 min at 37 °C to preserve microtubule structure. Mannitol-treated cells were fixed in the same fixative containing 500 mM mannitol, and the 0 min group was fixed in this solution without pre-incubation. Cells were permeabilized with 0.5% Triton X-100 for 12 min, blocked with 5% bovine serum albumin and 10% donkey serum (Sigma-Aldrich S30-M) in 1× PBS, and incubated with mouse anti-α-tubulin (Sigma-Aldrich T5168; 1:500) and rabbit anti-vimentin (Cell Signaling Technology 5741; 1:100) overnight at 4 °C, then for 30 min with Alexa Fluor 488 donkey anti-mouse IgG (H+L) (Thermo Fisher Scientific A-21202; 1:250) and Alexa Fluor 647 donkey anti-rabbit IgG (H+L) (Thermo Fisher Scientific A-31573; 1:250) together with Acti-stain 555 phalloidin (Cytoskeleton PHDH1; 1:150) for F-actin. Nuclei were stained with Hoechst 33258 (1:1000) for 1 min, and coverslips were mounted in ProLong Glass (Thermo Fisher Scientific P36980).

Z-stacks were acquired on a Nikon AX confocal microscope on a Ti2 stand with a PLAN APO λD 100× 1.45 NA oil objective and the NSPARC detector in SR mode (pinhole 1.0 AU, galvano unidirectional scanning, 1.0 µs pixel dwell). Channels were excited at 405, 488, 561 and 640 nm and collected at 430–475 nm (Hoechst), 502–546 nm (α-tubulin), 570–616 nm (F-actin) and 666–732 nm (vimentin). Stacks were acquired with a z step of 0.4 μm and are shown as maximum-intensity projections. Laser power was the same within a set for every comparison of signal intensity.

#### Statistics

Cells were the units of analysis unless stated otherwise, and the sample size and test behind every figure panel are listed in Table S2. Each treatment was compared with the control cells of the same experiments with the van Elteren test, a Wilcoxon rank-sum test stratified by experiment (30), computed with the R package coin (version 1.4.3) (54); moduli were analyzed on a log scale, and mannitol $\beta_{\Delta}$, fitted over 0–100 nm, was compared with controls fitted the same way. Treatment effects and their 95% confidence intervals were obtained by inverting the same test (55) and are reported as ratios for moduli and as differences for β. P values were Holm-adjusted across treatments within each measure. The archived podocyte treatments were compared with the untreated cells of the same experiment with the same test, Holm-adjusted across the four treatments within each measure.

Agreement between two measures was quantified with Spearman's ρ over cells or over paired indentations made at the same location (**Fig. 2**), pooled or averaged across conditions, with 95% confidence intervals from 2,000 bootstrap resamples of whole experiments unless stated otherwise below. Differences between zones within a cell (**Fig. 4B, C**) were tested with the paired Wilcoxon signed-rank test, and drug effects on them with the van Elteren test. Slopes were estimated with the Theil–Sen estimator. Analyses over single indentations are stated in the figure legends. Analyses ran in R 4.5.1 and in Python 3.12.7 with NumPy 1.26.4, SciPy 1.14.1 and statsmodels 0.14.2.

### Procedures behind the supplementary figures

#### Hydrodynamic drag (Fig. S1)

The drag coefficient of each cantilever was read from the approach-retract force gap 0.25–0.35 µm above contact on glass presses in the culture medium, and separately in medium supplemented with mannitol, as described above.

#### Mannitol fit window (Fig. S2)

$\beta_{\Delta}$ of the mannitol experiments and their controls was fitted over the last 100, 150, 200 and 250 nm before the turnaround with the procedure above, and the effect at each window was tested as in **Fig. 3**; a curve was refused when the window exceeded 40% of its indentation depth.

#### $\beta_{\Delta}$ fit window and matching hold intervals (Fig. S3)

$\beta_{\Delta}$ was refitted over the last 50, 100, 150, 200, 250, 300, 400 and 500 nm before the turnaround; a curve was refused when the window exceeded 40% of its indentation depth, a cell needed at least 3 curves, and a treatment entered at a window when it had at least 10 cells. Effects at each window were tested as in **Fig. 3** (van Elteren, Holm across the five treatments within each window). In D, $\beta_{\mathrm{hold}}$ was fitted over hold intervals ending at 1.5, 5, 15, 30, 50, 100 and 300 ms and 0.5, 1 and 5 s, and its agreement with $\beta_{\Delta}$ at each window is the within-condition Spearman $\rho$ (groups of at least 10 cells) averaged with weights equal to the cell counts; the interval of matching values was found from 500 bootstrap resamples of cells.

#### Hold-fit window (Fig. S4)

$\beta_{\mathrm{hold}}$ was fitted over intervals starting at the first sample of the hold (0.5 ms after the end of the ramp) or at 5 ms, and ending at the time the ramp takes to cover 250 nm (median 25 ms), 30, 50, 100 and 300 ms, 1 s or 5 s, with the fitting procedure above. The cell-level agreement with

$\beta_{\Delta}$ is the plain mean of the per-condition Spearman ρ over groups of at least 10 cells, and slopes are Theil–Sen estimates; mannitol is not included.

#### $\beta_{\text{hold}}$ against the fit choice (Fig. S6)

$\beta_{\text{hold}}$ was fitted with the amplitude fixed at the turnaround force (as above) and with the amplitude free, over intervals from the first sample of the hold to 25, 30, 50, 100, 300 ms, 1 s or 5 s, on 300 log-spaced points. With the amplitude fixed, $\beta$ was found by bounded search between 0.001 and 0.95; with it free, the non-negative amplitude was solved in closed form at each of 48 values of $\beta$ from 0.005 to 0.94 and the search refined between the neighbors of the best, and fits at the bounds were discarded. The free amplitude is reported relative to the turnaround force (B). Ranking (D) is the within-condition Spearman ρ between a cell's $\beta$ over each interval and over the first 100 ms with the amplitude fixed, for groups of at least 10 cells, averaged over conditions; drug effects (E) were tested as in **Fig. 3**.

#### Power law with a plateau (Figs. S7, S8)

On the **Fig. 3** hold curves, the force relaxation over the full 5 s hold was fitted with four models built from two columns normalized to their value at the turnaround, the power-law relaxation $g(t;\beta)$ convolved with the measured indentation history and the elastic response $h(t)$: the power law with the amplitude fixed at the turnaround force ($F = F_{\max}g$) or free ($F = Ag$, $A \geq 0$), and the power law with a plateau with the amplitude fixed ($F = F_{\max}[(1 - \varphi)g + \varphi h]$, $\varphi$ between 0 and 1) or free ($F = Ag + Eh$, $A, E \geq 0$). $\beta$ was found as for the fits above, with the amplitude, $\varphi$ or $(A, E)$ solved in closed form (non-negative least squares for the pair) at each $\beta$; fits at the bounds were discarded. The within-cell coefficient of variation of each exponent used cells with at least 3 curves (B), agreement between fixed and free amplitudes is Spearman's ρ (C, D), and drug effects were tested as in **Fig. 3** (E–G). In **Fig. S8**, Spearman's ρ between $\beta_{\Delta}$ and each hold exponent was computed within each condition with at least 10 cells and averaged over conditions; hold curves whose force rose were excluded.

#### Repeated indentation at one location (Fig. S9)

Control MDCK cells were indented repeatedly at a fixed location, about 1 s apart at 10 µm/s and in one series at 20 µm/s, with and without a 5 s hold (one series with a 10 s hold), and in two series with the trigger stepped as in **Fig. S22**: 11 series, 1,015 indentations at 8 locations. $\beta_{\Delta}$ was fitted over the last 250 nm, $\beta_{\text{hold}}$ over the first 100 ms (rising holds excluded) and $E_{\text{app}}$ as above, and each is plotted against the time since the first indentation at that location, with the coefficient of variation of each series and Spearman's ρ against time for series of at least 5 indentations.

#### Whole-curve Ting fits with PyFMLab (Figs. S10, S11)

The no-hold curves of the **Fig. 2** cells and of the **Fig. 3** cells with $\beta_{\Delta}$ (27,376 curves) were fitted with the Ting model of PyFMRheo, the analysis library of PyFMLab (version 0.1.3, commit 24a3384), with the defaults of its graphical interface (PyFMGUI v1.0.2): the analytical model of Brückner et al. (16), $t_0$ = 1 s, Poisson's ratio 0.5, a cone of half-angle 35°, a 1 µm contact offset, 300 downsampled points and least-squares fitting (lmfit) with $E_0$, the contact time, the exponent (bounds 0.01 to 0.99) and a force offset (±100 pN) free. The drag was removed before the fit with the glass coefficient and the measured speed, and PyFMLab's own drag term set to zero. Fits were run with our contact point and, in the comparison of contact points (**Fig. S11A**), with PyFMLab's own ratio-of-variances search (350 nm window) and Hertz refinement; the difference is PyFMLab's contact point minus COBRA's. The numerical model was also run at 300 and 1,200 points on at most 10 curves per cell (6,240 curves). Time per curve (C) was measured in a single process on a set of 224 curves (4 per condition and 200 at random), with the time of COBRA's own contact point substituted for PyFMLab's search where our contact point was supplied; the fraction of curves taking more than 1 s is reported (D). A fit that raised an exception counts as failed. Agreement is Spearman's $\rho$ per condition with a 95% confidence interval from bootstrap resamples of experiments, and drug effects were tested as in **Fig. 3**.

#### COBRA speed and adhesion (Fig. S12)

Speed was timed end to end per map, from loading the HDF5 file through the contact-point network, the quality network and the Hertz and pointwise moduli to saving the results, through the batch entry point of each version: the published COBRA (commit bc33846) and the updated release (v2.1.0, commit 0b63dde, GPU inference), with the same networks, acceptance threshold 1.1, 100 nm front removal and Poisson's ratio 0.5. Each map was timed in three runs after one discarded warm-up run on an 8-worker pool, in MATLAB R2024b on a 16-core AMD CPU with an NVIDIA RTX 4080 SUPER GPU. Maps were crops of 4 × 4 to 256 × 256 curves of a tissue map and MDCK maps of 256 and 4,096 curves; times of the published version at the largest sizes were extrapolated from a linear fit (0.68 s fixed plus 0.061 s per curve). Stage times were measured as separate passes over a 1,000-curve map (median seconds per 1,000 curves across batches).

Adhesion was read from the retract of every no-hold curve of the **Fig. 3** control cells (47 maps, 14,525 curves). The reference deflection was the median of the trailing 10% of the retract; the pull-off force was $k$ times the largest deflection below this reference, and the adhesion work the integral of the force below the reference over the distance from the first crossing to the return to baseline; curves whose pull-off was below 3 standard deviations of the baseline noise were assigned zero. Before this, the drag on the cantilever was removed from the retract as $bs(h)v(t)$, where $v$ is the cantilever speed over a 41-sample (20 ms) moving window and $s(h) = (1 + 0.3/h_{\mathrm{eff}})/(1 + h/h_{\mathrm{eff}})$ scales the glass coefficient $b$ with the height $h$ above the surface ($h_{\mathrm{eff}}$ = 7.63 µm, fitted on 112 glass presses); only the excess over the trailing-10% median was added back. A cell's value was the median over its curves, zeros included, for cells with at least 3 curves (234 cells from 9 experiments).

#### Immunofluorescence (Figs. S13, S14, S15, S16, S17)

Treatments, fixation, staining and acquisition are given above under Immunofluorescence and confocal microscopy.

#### Drug effects by experiment (Fig. S19)

The effect in each experiment is the ratio (moduli) or difference ($\beta$) of the experiment's median over treated cells to its median over control cells, and the pooled test is that of **Fig. 3**.

#### Sensitivity to the contact point and the drag coefficient (Fig. S20)

Every curve of the **Fig. 3** cells (40,790 curves) was refitted at each contact-point shift from −100 to +100 nm in 10 nm steps and at each drag scale from 0 to 1.5 in steps of 0.1; $\beta_{\Delta}$ was refitted on the measured history, $\beta_{\mathrm{hold}}$ with the hold fit, and $E_{\mathrm{app}}$, $E_{\mathrm{pw}}$ and $\alpha$, which carry no drag, with the shifted contact point. In each Monte Carlo draw, every curve received its own contact-point shift drawn uniformly within $\pm R$ ($R$ = 10, 25, 50 and 100 nm), or every experiment and medium its own drag scale drawn uniformly within $1 \pm r$ ($r$ = 0.10, 0.25 and 0.50; the mannitol-supplemented medium separate), with values between grid points interpolated linearly. Cells and tests were then recomputed as in **Fig. 3** (cells of at least 3 curves, geometric means for moduli, mannitol $\beta_{\Delta}$ over 0–100 nm, van Elteren test, Holm across treatments within each readout), with 1,000 draws per level. An effect that was significant in **Fig. 3** counted as retained in a draw when its Holm-adjusted p was below 0.05 with the same sign, and a non-significant effect when its adjusted p stayed at or above 0.05. Panel B gives the percentage of draws whose effect fell inside the **Fig. 3** 95% confidence interval.

#### Within-cell distributions (Fig. S21)

Each indentation is expressed relative to its cell, as the log ratio to the cell's geometric mean for moduli and as the difference from the cell mean for $\beta_{\Delta}$ and $\alpha$, for the cells of **Fig. 3**, and the distributions are drawn separately for the center and the periphery as defined for **Fig. 4**.

#### Indentation depth and the control relationship (Fig. S22)

In the depth series (A, B), the deflection trigger was stepped from 25 to 250 nm in 25 nm steps at two locations of control cells, without a hold, giving trigger forces of 1.1 to 10.7 nN at the spring constant of that cantilever (50 and 144 indentations at the two locations; the three curves at the 25 nm trigger of the first location were excluded). The slope of $\beta_{\Delta}$ against the indentation depth at the turnaround was the Theil–Sen estimator with its 95% confidence interval, and the association Spearman's $\rho$. In C, each treatment day gives the treated median minus the same-day control median of the per-cell median depth and of $\beta_{\Delta}$, for days with at least 5 cells in each group.

The relationship between stiffness and fluidity was tested with ordinary least squares on the **Fig. 3** cells, with $x = \log_{10} E_{\mathrm{pw}}$ at 500 nm (mannitol $\beta_{\Delta}$, fitted over 0–100 nm, against its controls fitted the same way, with the $E_{\mathrm{pw}}$ of the same cells) and heteroscedasticity-consistent (HC3) standard errors (statsmodels 0.14.2). The offset (E) was the treatment coefficient of a model with an intercept and a slope for each experiment, $\beta_{\Delta} \sim \mathrm{treated} + \mathrm{experiment} + \mathrm{experiment} \times x$, and the slope change (F) the treatment × $x$ coefficient of the same model with the interaction added; only experiments carrying both arms entered, and p values were Holm-adjusted across the five treatments within each measure. In D, each cell is drawn as its $\log_{10} E_{\mathrm{pw}}$ minus the median of the control cells of its experiment and its $\beta_{\Delta}$ minus the control median, for groups of at least 5 cells, each control cell counted once per experiment. The ellipse of each group is the 68% contour of a bivariate normal fitted to its mean and covariance, the control line is the least-squares slope through the centered control cells, and each treatment line has the control slope plus that treatment's slope change, drawn through the group mean over the 5th to 95th percentiles of its $x$.

#### Finite-element simulations of a cell on glass (Fig. S23)

The cell was an axisymmetric disc of radius 80 µm and height 1, 1.5, 2, 3, 4, 5, 6, 8 or 10 µm, bonded to the substrate at its base (zero displacement), with a traction-free top and outer surface, modeled in the small-strain displacement form with the power-law relaxation modulus $E(t) = E_0(t/t_0)^{-\beta}$ ($E_0$ = 1 kPa, $t_0$ = 1 s, $\beta$ = 0.20) and Poisson's ratio 0.49; a 40 µm cell was the infinitely thick reference. The hereditary integral was evaluated exactly over the full loading history in 262 implicit time steps. The tip was a rigid blunted cone (apex radius 10 nm, half-angle 35°) in frictionless penalty contact, and the mesh used quadratic triangles of 20 nm within 0.8 µm of the contact, grading to 3 µm. Each run imposed the indentation history of one measured control curve, scaled in depth and time to final depths of 0.5 to 2.0 µm at the experimental speed, and the vertical reaction at the substrate was assembled into a synthetic force curve from which $E_{\mathrm{app}}$, $E_{\mathrm{pw}}$ and $\beta_{\Delta}$ were computed with the same code as for the measured curves. Simulations ran in FEniCSx (dolfinx 0.11.0) (56) with a direct solver. Doubling the time steps changed the modulus errors by under 0.04 percentage points and $\beta_{\Delta}$ by under 0.0001, and halving the mesh changed them by under 0.06 points and 0.0001. The force on the 40 µm reference exceeded Ting's half-space solution by 2.7% at a depth of 1 µm, of which 1.4 points came from the blunted apex and 0.65 from the finite layer; the errors in **Fig. S23** are relative to this reference. On the same scaled paths, Ting's power-law force passed through the full pipeline returned $\beta_{\Delta}$ = 0.200 to 0.201. Cell height was measured only in maps whose field included indentations on bare glass: the height of each contact point above the median contact point of the glass; the median height and indentation depth of the control and mannitol indentations of these maps mark the nearest simulations in **Fig. S23**.

Within-cell simulations. To ask whether the substrate could produce the within-cell differences of **Fig. 4**, the homogeneous model was run at the median thickness above the glass and the median indentation depth of each zone in the 13 control cells whose maps contained glass (center 6.2 µm and 1.85 µm, periphery 5.2 and 1.76, tallest third 6.5 and 1.94, rest 4.9 and 1.72), with a 40 µm reference at each depth; thickness was the contact-point height above the median height of the glass curves of the map. Readouts were computed as for the measured curves, and each center or tallest-third run was compared with the periphery or rest run.

### Figure S1

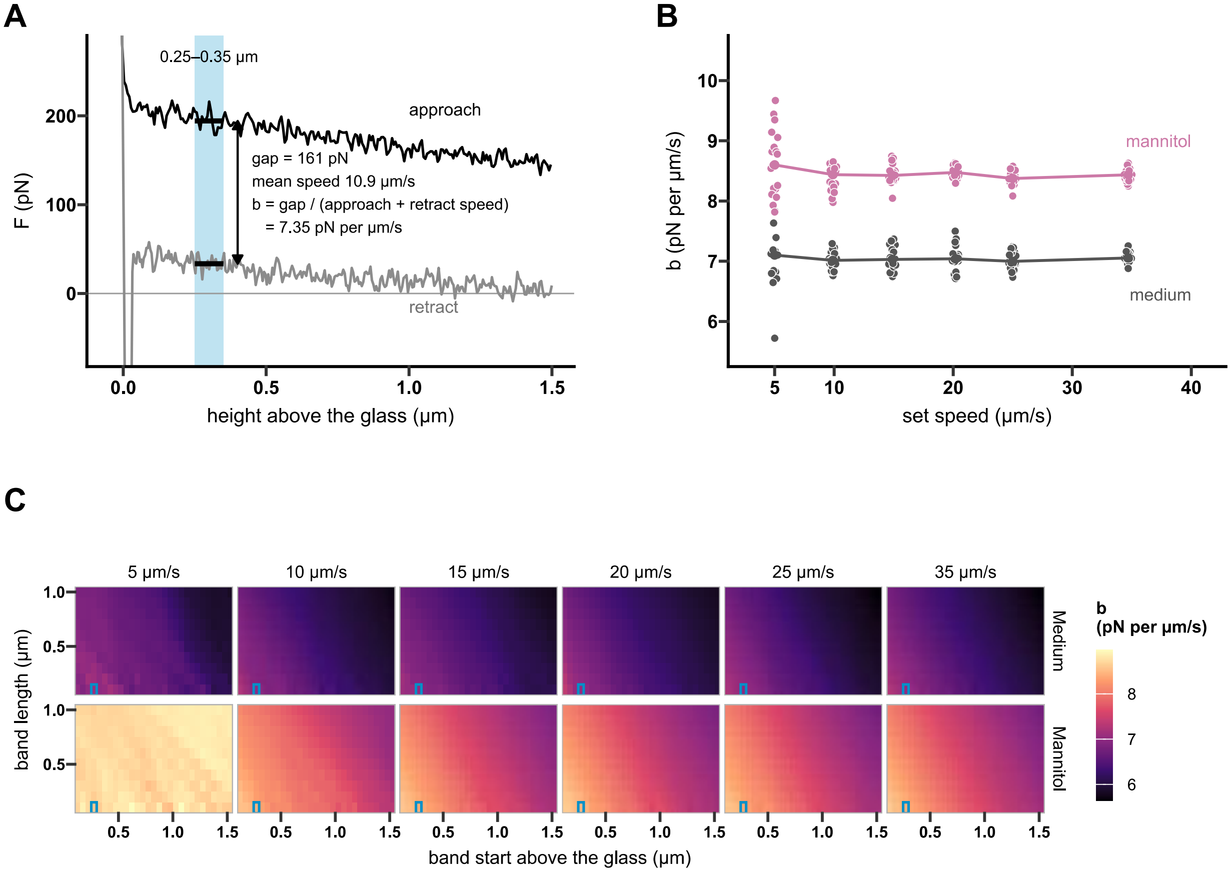



**Figure S1. Cantilever drag coefficient measurements are robust across a range of indentation velocities.** **(A)** Force against height above the glass for one press. **(B)** Drag coefficient b against set speed in culture medium and in medium supplemented with mannitol. **(C)** Median b at each set speed when read in bands of different start and length above the glass. b, gap between mean approach and retract force in a band above contact (shaded in A, 0.25–0.35 µm, as used throughout) divided by the summed approach and retract speed. In B, lines connect the median at each set speed; outlined cell in C, the band used throughout; blank, fewer than 5 presses. B and C, one experiment. Kruskal–Wallis across set speeds in the band used: medium $p = 0.90$, mannitol $p = 0.23$. $n = 231$ presses from one AFM experiment; n per group in Table S2.

### Figure S2

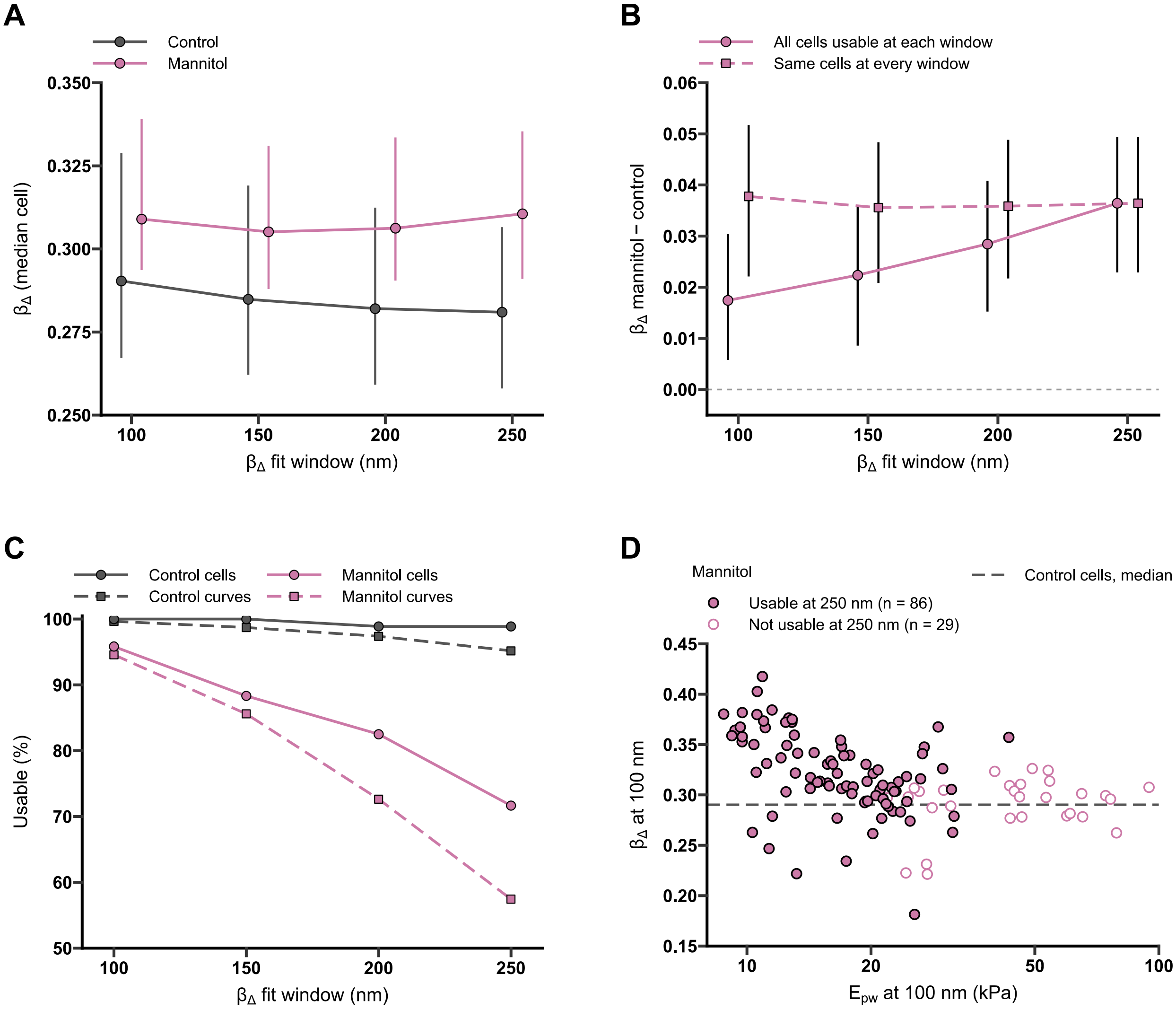



**Figure S2. The mannitol effect on $\beta_\Delta$ does not depend on the fit window when the same cells are compared.** MDCK cells in control and after mannitol (500 mM), measured in the same experiments, with $\beta_\Delta$ fitted over the last 100 to 250 nm of indentation before the turnaround (100 nm in Fig. 3). **(A)** $\beta_\Delta$ of the cells against the fit window. **(B)** Mannitol effect on $\beta_\Delta$ relative to control, as a difference, on all cells usable at each window and on the cells usable at every window. **(C)** Percentage of cells and of curves without a hold that are usable at each window (solid lines, cells; dashed lines, curves). **(D)** $\beta_\Delta$ against the pointwise modulus at 100 nm ($E_{pw}$) of each mannitol cell usable at 100 nm. A curve gives $\beta_\Delta$ at a window only when the window is at most 40% of its indentation depth, and a cell is usable when at least three of its curves do. In A, symbols mark the median and error bars the interquartile range across cells. In B, each symbol is the mannitol effect with its 95% CI, both from inverting the van Elteren test; the dashed line joins the cells usable at every window, and the dotted line marks no effect. In D, each point is one cell. n = 209 cells from 3 separate AFM experiments; n per group in Table S2.

### Figure S3

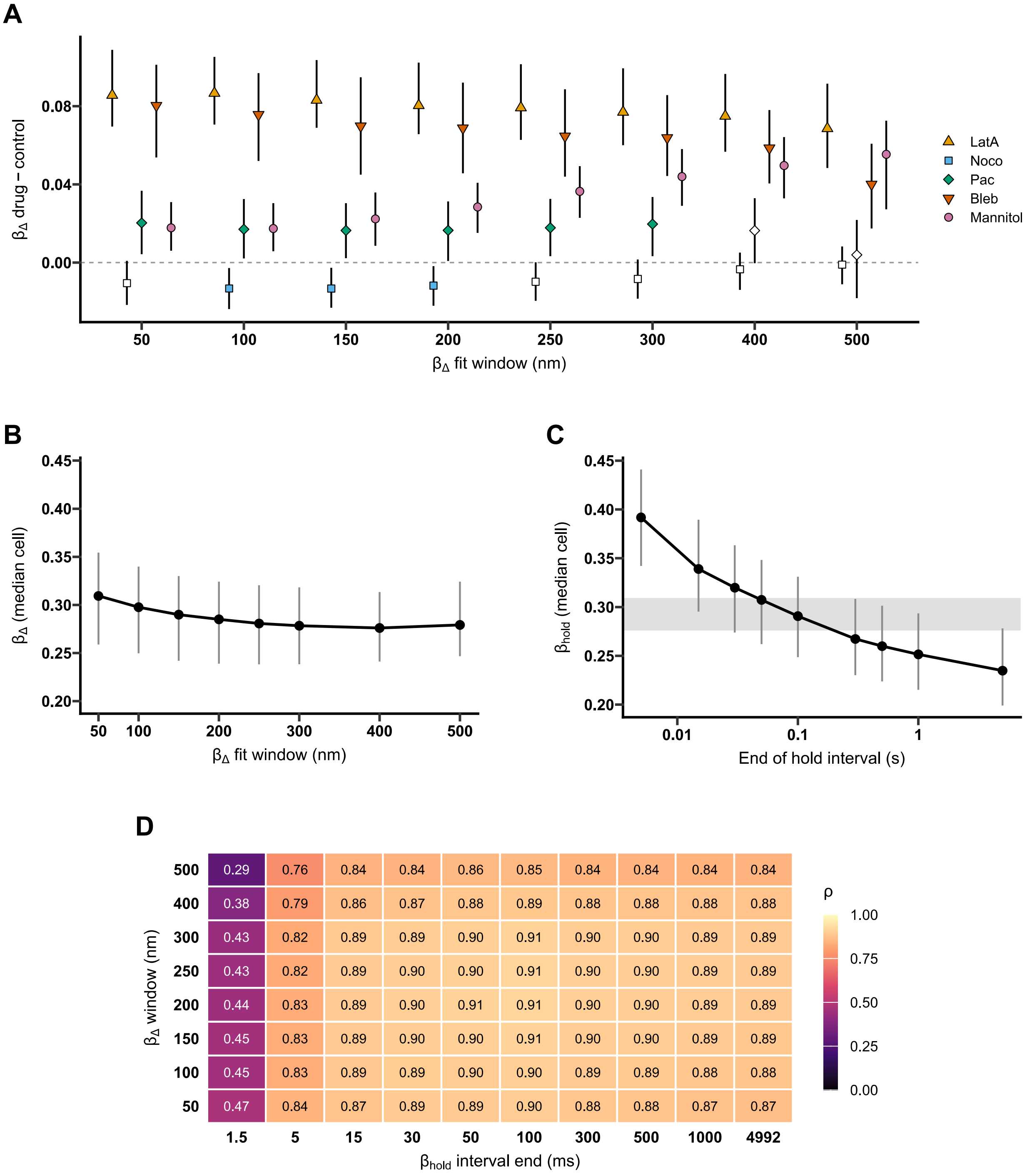


**Figure S3. Drug effects on $\beta_\Delta$ are robust across window size.** **(A)** Drug effect on $\beta_\Delta$ (drug − control) with $\beta_\Delta$ fitted over the last 50 to 500 nm of indentation before the turnaround, for latrunculin A (LatA), nocodazole (Noco), paclitaxel (Pac), blebbistatin (Bleb) and mannitol. **(B)** Median cell $\beta_\Delta$ against the fit window. **(C)** Median cell $\beta_{hold}$ of the same cells against the end of the hold interval it is fitted over, from the first sample of the hold; the gray band spans the median $\beta_\Delta$ values in B. **(D)** Spearman $\rho$ between cell $\beta_\Delta$ at each window and cell $\beta_{hold}$ over each hold interval, within each condition and averaged weighted by cells. In A, each symbol is the drug effect with its 95% CI, both from inverting the van Elteren test; filled symbols, $p < 0.05$ by the same test, Holm-adjusted at each window; open symbols, not significant. In B and C, error bars mark the interquartile range across cells. $n = 637$ cells from 9 separate AFM experiments; n per group in Table S2.

### Figure S4

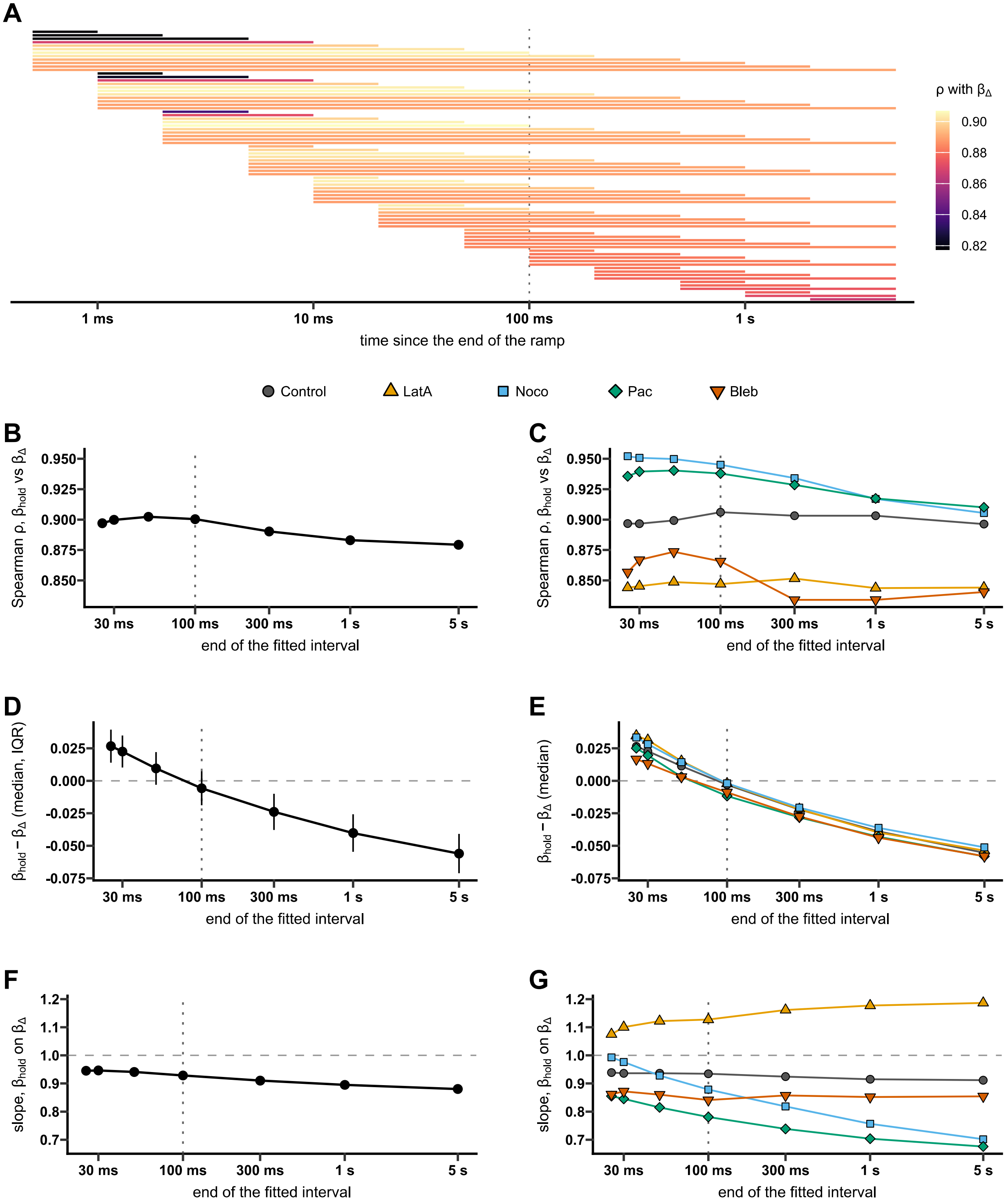


**Figure S4. $β_Δ$ correlates strongly with $β_{hold}$ over all intervals of the 5 s hold.** **(A)** Every fitted interval of the hold, drawn from its start to its end and colored by the within-condition Spearman $ρ$ between $β_{hold}$ fitted over that interval and $β_Δ$. **(B)** The same $ρ$ against the end of the fitted interval. **(C)** $ρ$ in each condition. **(D)** $β_{hold} − β_Δ$ against the end of the fitted interval. **(E)** Median $β_{hold} − β_Δ$ in each condition. **(F)** Slope of $β_{hold}$ against $β_Δ$ against the end of the fitted interval. **(G)** Slope in each condition. Every interval in B–G starts at the first sample of the hold, 0.5 ms after the end of the ramp. Dotted line, 100 ms, the end of the interval used in Figs. 2–4 (A–G); points, median with interquartile range (D); dashed line, slope 1 (F, G). Slopes, Theil–Sen estimator; every per-condition $ρ$, $p < 0.0001$. A, B, D and F combine all conditions except mannitol (mean of the per-condition $ρ$ in A and B, cells pooled in D and F). $n = 401$ cells from 10 separate AFM experiments; n per group in Table S2.

### Figure S5

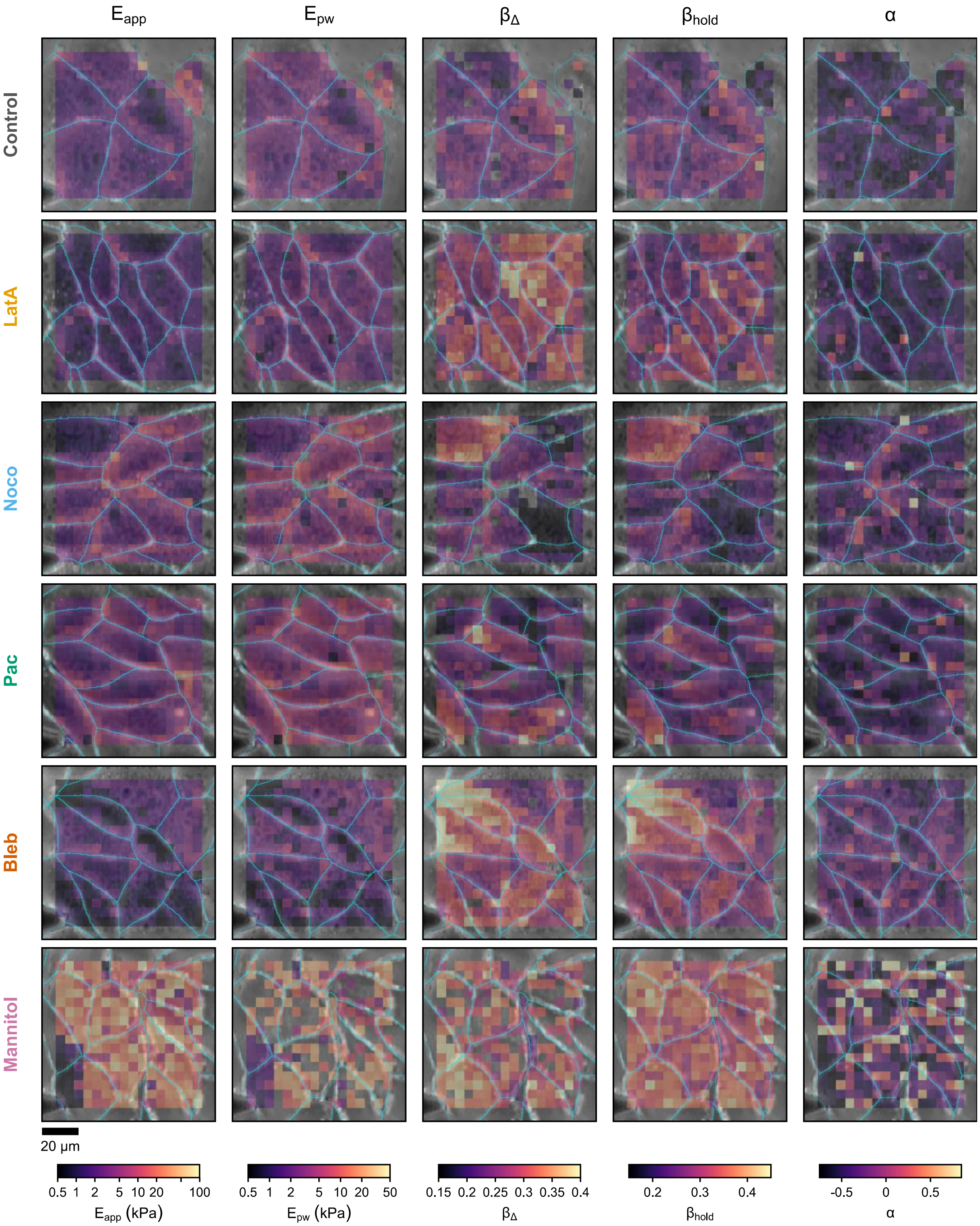


**Figure S5. Each treatment changes the stiffness and relaxation maps of MDCK cells.** Apparent modulus $E_{app}$, pointwise modulus $E_{pw}$ at 500 nm (300 nm for mannitol), $β_Δ$ (last 250 nm of indentation; 100 nm for mannitol), $β_{hold}$ (first 100 ms of a 5 s hold) and $α$, the slope of ln $E_{pw}$ against ln depth beyond 100 nm, at each indentation point of one field per condition (16 × 16 points over 75 µm), $E_{app}$, $E_{pw}$, $β_Δ$ and $α$ from its map without a hold and $β_{hold}$ from the paired map with a hold, on the phase-contrast image of the field. Cyan lines, cell outlines; unfilled points, not on a cell or without a value. Scale bar, 20 µm.

### Figure S6

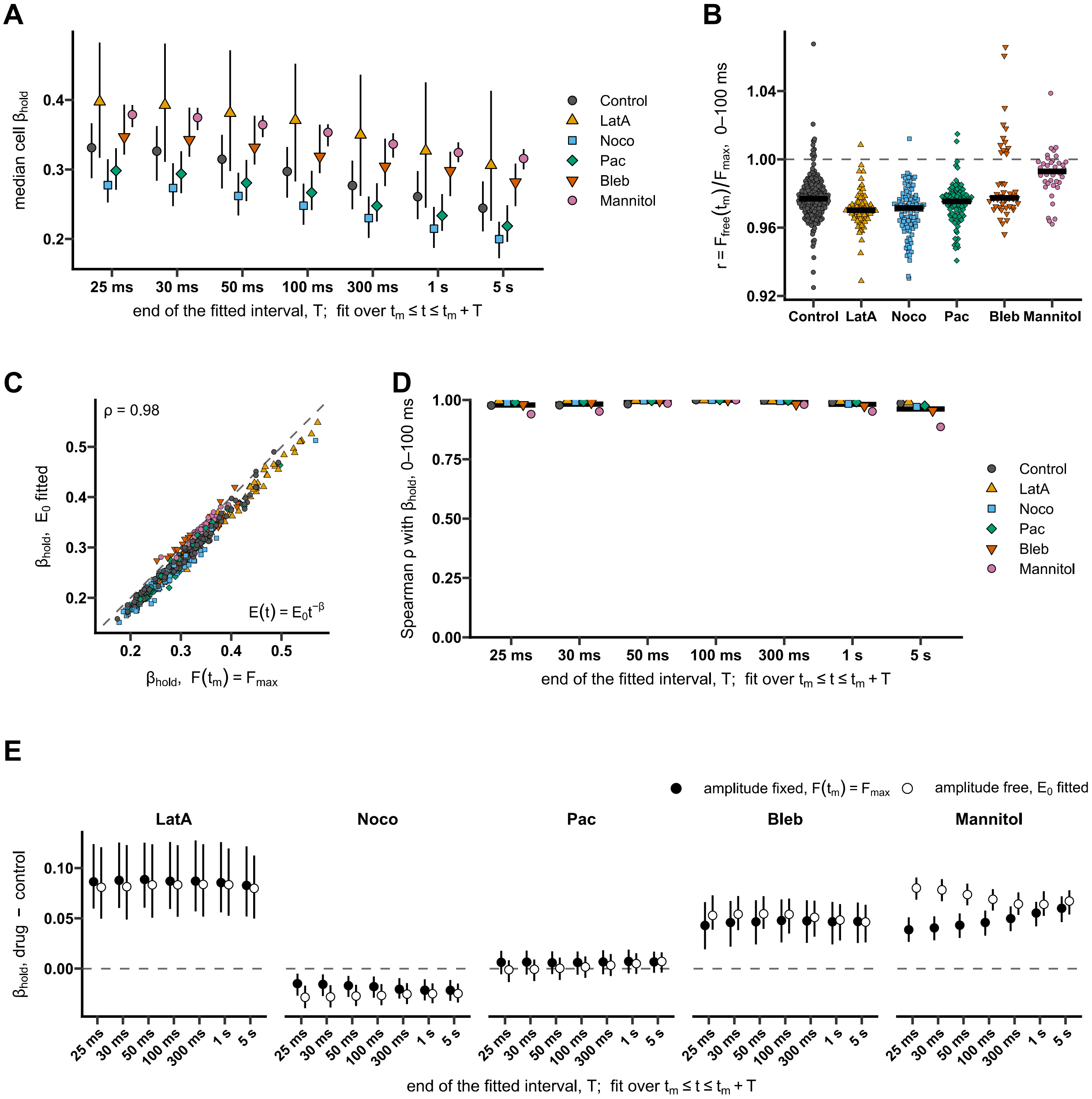



**Figure S6. The ranking of cells and the drug effects do not depend on how $\beta_{hold}$ is fitted.** MDCK cells in control and after the treatments of Fig. 3; $\beta_{hold}$ from a power-law relaxation modulus fitted to the force during the hold (Methods). **(A)** Median $\beta_{hold}$ of the cells in each condition against the end of the fitted interval. **(B)** Force at the turnaround given by a fit with the amplitude free, relative to the measured peak force, over 0–100 ms. **(C)** $\beta_{hold}$ over 0–100 ms with the amplitude fixed against the amplitude free. **(D)** Spearman $\rho$ between $\beta_{hold}$ over each interval and over 0–100 ms in each condition. **(E)** Drug effect on $\beta_{hold}$ relative to control, as a difference, for each interval with the amplitude fixed or free. Amplitude fixed in A and D. Points, median with interquartile range (A) or single cells (B, C); bars, median (B) or mean of the per-condition $\rho$ (D); dashed line, $r = 1$ (B); error bars, 95% CI (E). $\rho$, Spearman (C, D). Drug effects and their CIs in E from inverting the van Elteren test. C pools all conditions. $n = 556$ cells from 10 separate AFM experiments; n per group in Table S2.

### Figure S7

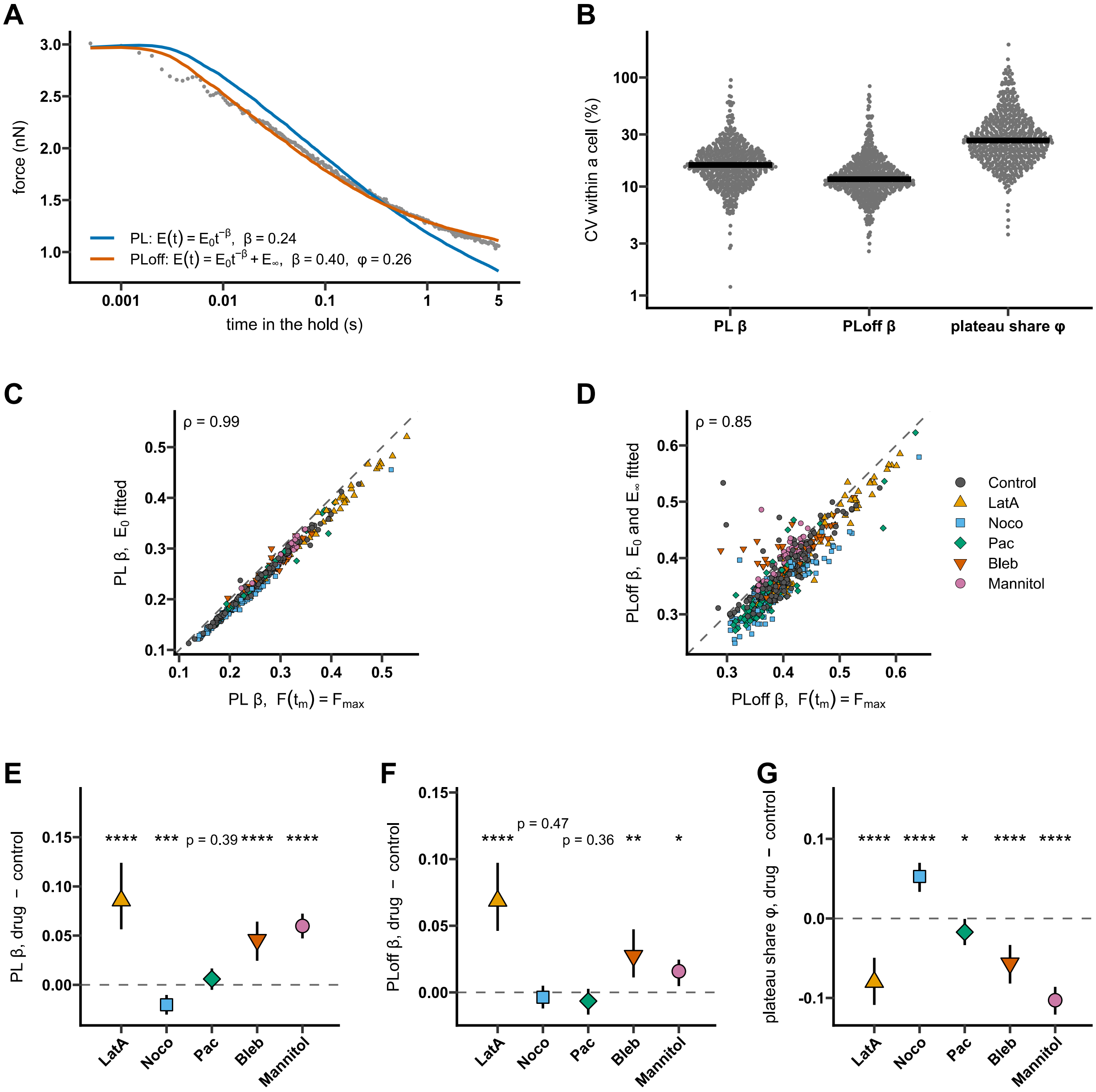



**Figure S7. The hold exponent and its drug effects change little with how the amplitude is fitted or whether a plateau term is added.** MDCK cells in control and after the treatments of Fig. 3; every fit over the 5 s hold (Methods). **(A)** Force during the hold of one control indentation with the fits of a pure power law (PL) and of a power law with a plateau (PLoff). **(B)** Coefficient of variation, within each cell, of PL $\beta$, PLoff $\beta$ and the plateau share $\varphi$, the fraction of the force at the turnaround carried by $E_\infty$. **(C)** PL $\beta$ of each cell with the amplitude fixed against the amplitude free. **(D)** The same for PLoff $\beta$. **(E)** Drug effect on PL $\beta$ relative to control, as a difference. **(F)** The same for PLoff $\beta$. **(G)** The same for $\varphi$. Amplitude fixed in A, B and E–G. In B–D each point is one cell, and the bars in B mark the median. In E–G each symbol is the drug effect with its 95% CI, both from inverting the van Elteren test; stars, and p where not significant, from the same test, Holm-adjusted; * $p < 0.05$, ** $p < 0.01$, *** $p < 0.001$, **** $p < 0.0001$. $\rho$, Spearman. Cells pooled across conditions in B–D. $n = 551$ cells from 10 separate AFM experiments; n per group in Table S2.

### Figure S8

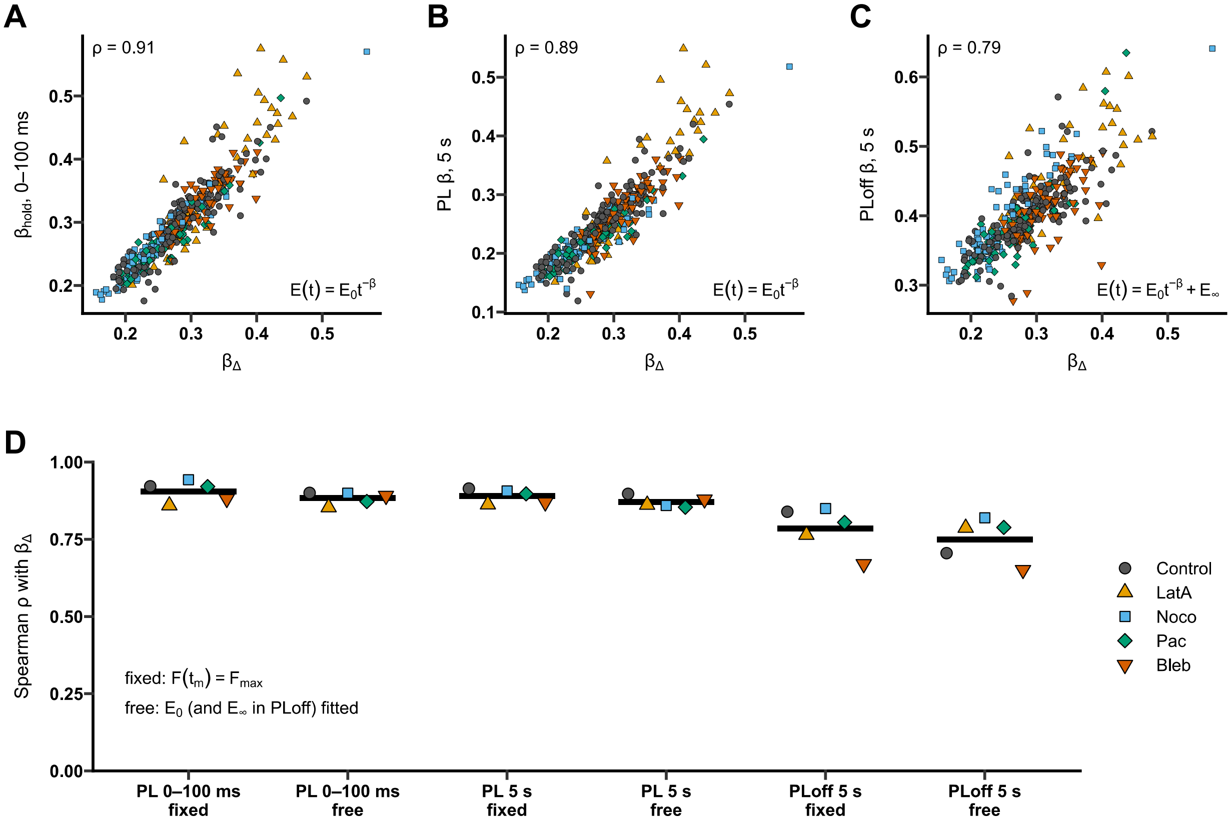



**Figure S8. $\beta_\Delta$ correlates with the hold exponent whether it is fitted as a pure power law or with a plateau term.** MDCK cells measured with and without a hold, as in Fig. 2; hold exponents fitted to the force during the hold (Methods). **(A)** $\beta_{hold}$ against $\beta_\Delta$ for each cell. **(B)** The same for the exponent of a pure power law (PL) fitted over the 5 s hold. **(C)** The same for the exponent of a power law with a plateau (PLoff) fitted over the 5 s hold. **(D)** Spearman $\rho$ between $\beta_\Delta$ and each fitted exponent in each condition, with the amplitude fixed or free. Amplitude fixed in A–C. Points, single cells (A–C). $\rho$, Spearman. $\rho$ in A–C and bars in D, mean of the per-condition $\rho$; mannitol not included. $n = 394$ cells from 10 separate AFM experiments; $n$ per group in Table S2.

### Figure S9

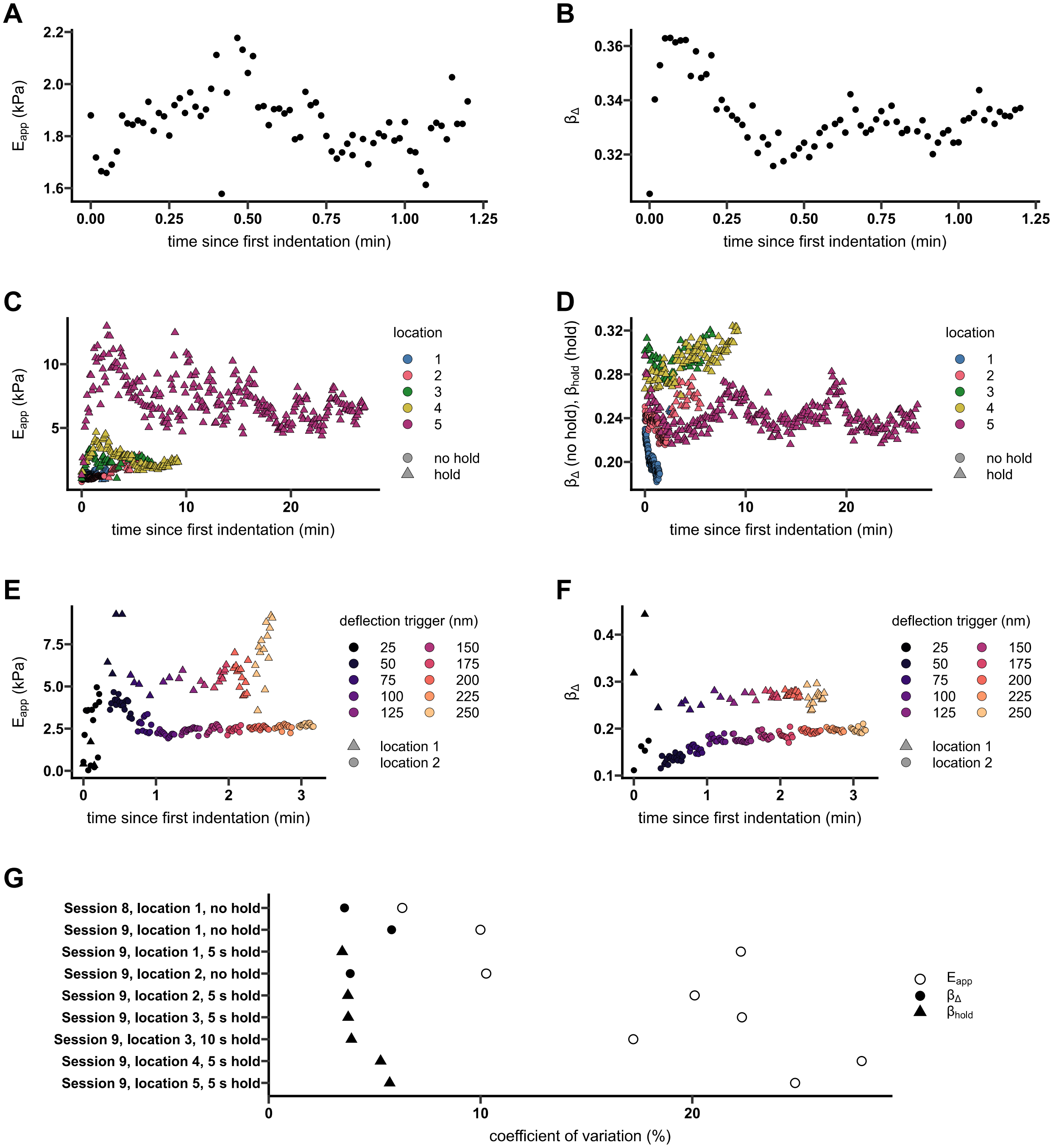


**Figure S9. $\beta_\Delta$ varies less than the modulus under repeated indentation in the same location.** Control MDCK cells repeatedly indented. **(A)** $E_{app}$ of each indentation against time at one location in session 8 (Table S1), indentations without a hold about 1 s apart. **(B)** The same for $\beta_\Delta$. **(C)** $E_{app}$ against time at 5 locations in session 9, in sets without a hold, with a 5 s hold or with a 10 s hold; location 1 at 20 μm/s, the others at 10 μm/s. **(D)** The same for $\beta_\Delta$ (without a hold) and $\beta_{hold}$ (with a hold). **(E)** $E_{app}$ against time at 2 locations in session 12, deflection trigger stepped from 25 to 250 nm (1.1 to 10.7 nN). **(F)** The same for $\beta_\Delta$. **(G)** Coefficient of variation (SD / mean) of $E_{app}$, $\beta_\Delta$ and $\beta_{hold}$ at each location and setting of A–D. Points, single indentations (A–F). n = 1,015 indentations from 3 separate AFM experiments; n per group in Table S2.

### Figure S10

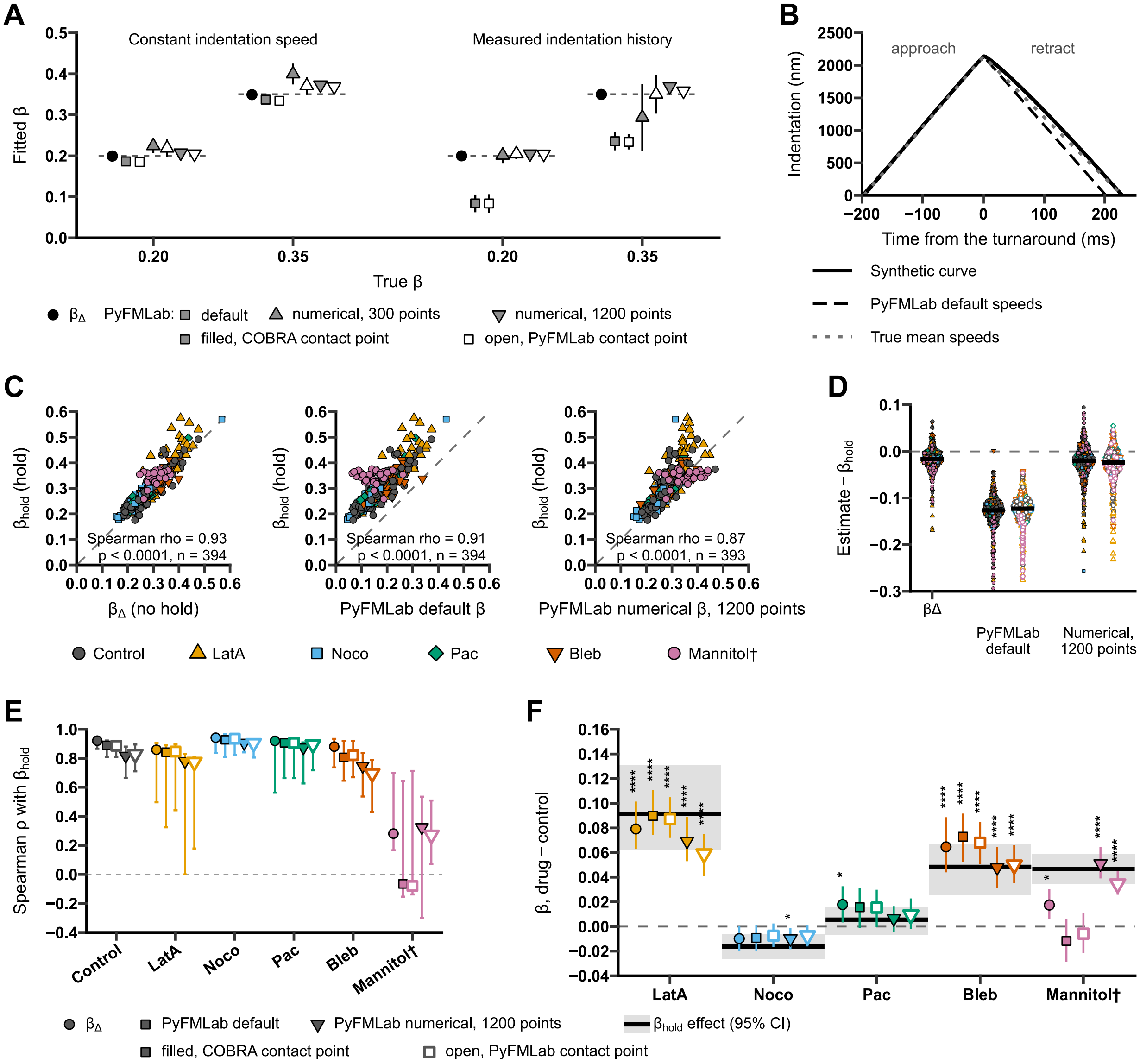



**Figure S10. $β_Δ$ agrees with $β_{hold}$ more closely than PyFMLab's β.** PyFMLab was run with its default settings, with COBRA or PyFMLab contact points. **(A)** $β$ fitted to synthetic curves of known $β$, indented at constant speed or along a measured indentation history. **(B)** Indentation against time for one synthetic curve with a measured history. **(C)** $β_{hold}$ against each estimate for the cells of Fig. 2, PyFMLab with COBRA contact points. **(D)** Each estimate minus $β_{hold}$. **(E)** Spearman $ρ$ between $β_{hold}$ and each estimate in each condition. **(F)** Drug effect on each estimate relative to control, with the effect on $β_{hold}$ from Fig. 3. Symbols and error bars, mean and SD across curves, and dashed lines, true $β$ (A); points, single cells (C, D); bars, median (D); error bars, 95% CI (E, F). Spearman $ρ$ in C, all conditions except mannitol. Effects and stars in F, van Elteren test, Holm-adjusted; * $p < 0.05$, ** $p < 0.01$, *** $p < 0.001$, **** $p < 0.0001$. †$β_Δ$ over 0–100 nm. n = 427 cells from 10 separate AFM experiments (C–E) and 626 cells from 9 (F); n per group in Table S2.

### Figure S11

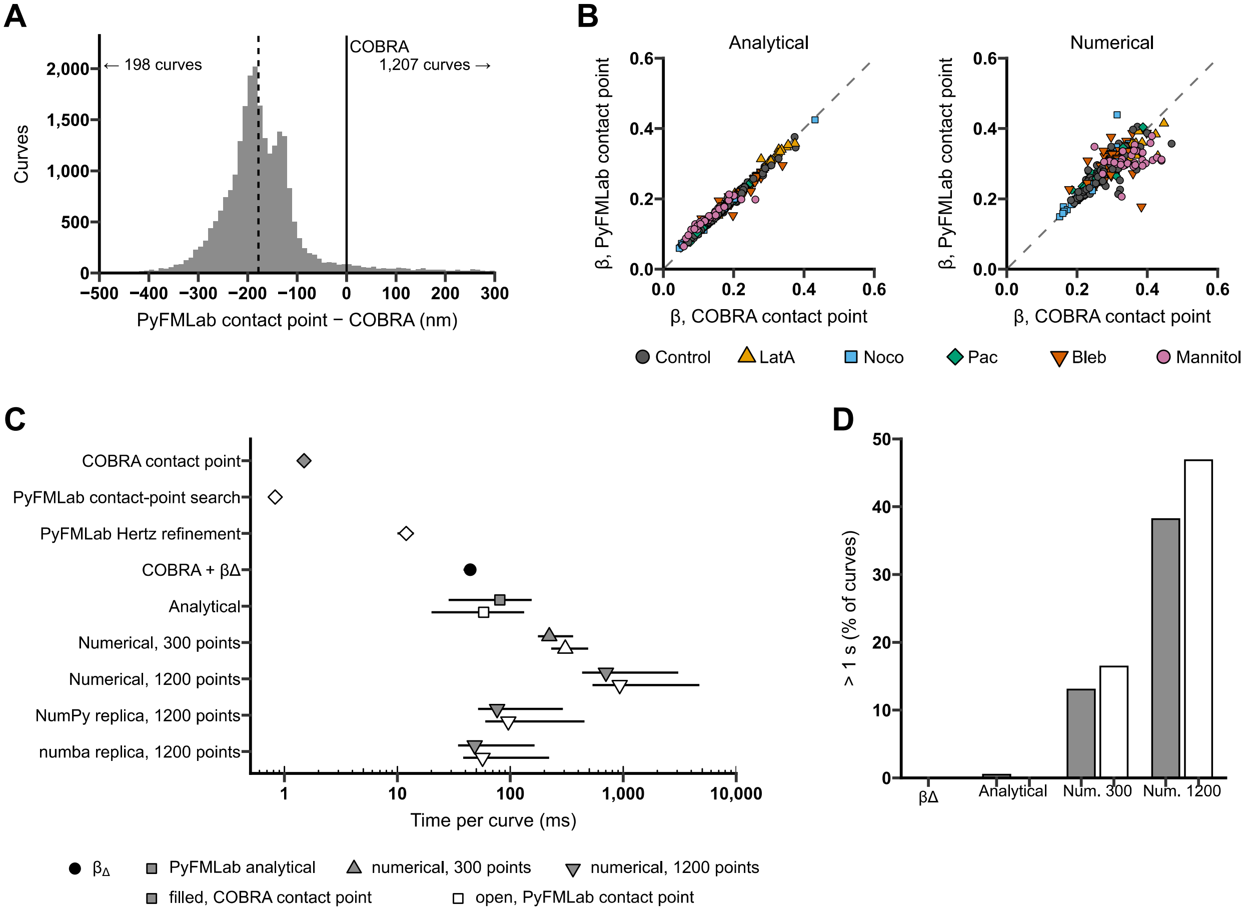



**Figure S11. The PyFMLab contact point and numerical model add costs that $\beta_\Delta$ avoids.** PyFMLab was run with its default settings. **(A)** PyFMLab contact point minus COBRA contact point for each curve (negative, earlier on the approach). **(B)** PyFMLab $\beta$ with the PyFMLab contact point against $\beta$ with the COBRA contact point, for the cells of Fig. 2. **(C)** Time per curve on one processor core; the NumPy and numba replicas are faster implementations of PyFMLab's numerical fit. **(D)** Percent of curves that took longer than 1 s. Dashed line, median (A); points, single cells (B); symbols and bars, median and interquartile range (C). In A, $n = 26,122$ curves from 11 separate AFM experiments; n per group, and the curves timed in C and D, in Table S2.

### Figure S12

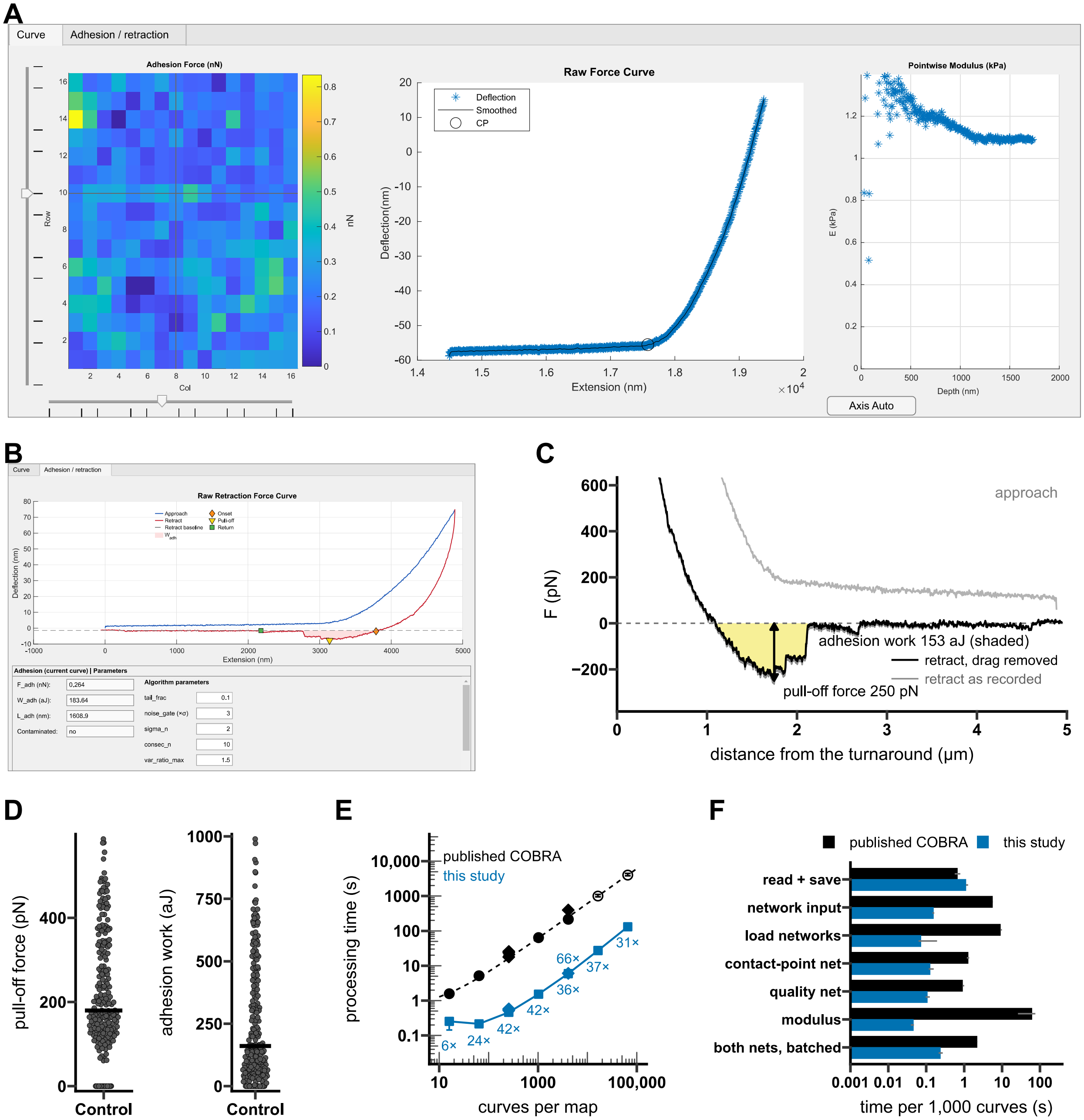



**Figure S12. The updated COBRA extends the published version with adhesion readouts and faster processing. (A)** The updated curve viewer on a control MDCK force map: the map of pull-off force, the selected approach curve with its contact point, and its pointwise modulus. **(B)** The adhesion view of the same curve, with its readouts before drag removal. **(C)** The same curve as force against distance from the turnaround. **(D)** Pull-off force and adhesion work of control cells after drag removal, from indentations without a hold. **(E)** Time to process a map, from loading it to saving its contact points, quality scores and moduli, against the number of curves in it, on square crops of one tissue map (4 × 4 to 256 × 256 curves) and on control MDCK maps. **(F)** Time per 1,000 curves of each step of that processing, and of both networks run on all curves at once with the networks already loaded. In D, each point is one cell (median of its curves, curves without detectable adhesion counted as zero) and bars mark the median. In E, filled symbols are measured times (median of 3 runs, error bars spanning the runs), open symbols are extrapolated from the dashed line fitted to the measured times, diamonds are MDCK maps and numbers give the speed-up at each size. In F, bars are the median of 4 batches of 1,000 curves and lines the range. In D, n = 234 cells from 9 separate AFM experiments; n per group in Table S2.

### Figure S13

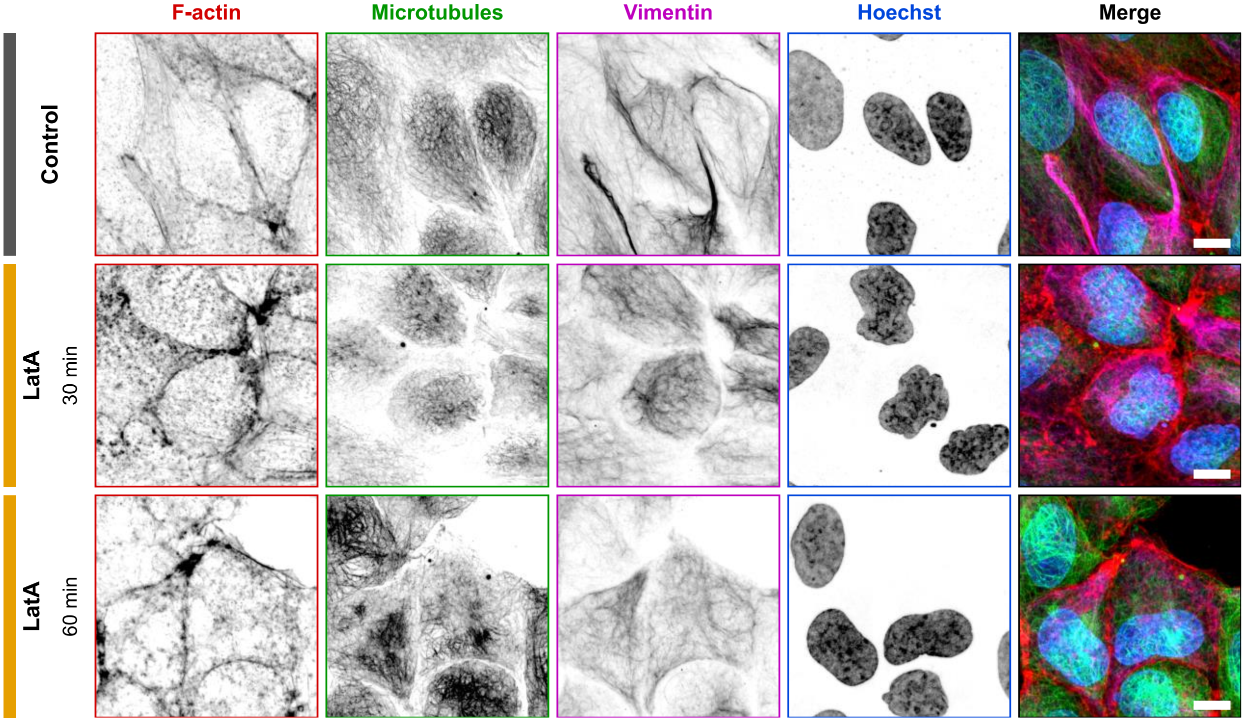



**Figure S13. Representative immunofluorescence images of MDCK cells treated with latrunculin A (LatA, 100 nM).** Scale bar, 10 µm.

### Figure S14

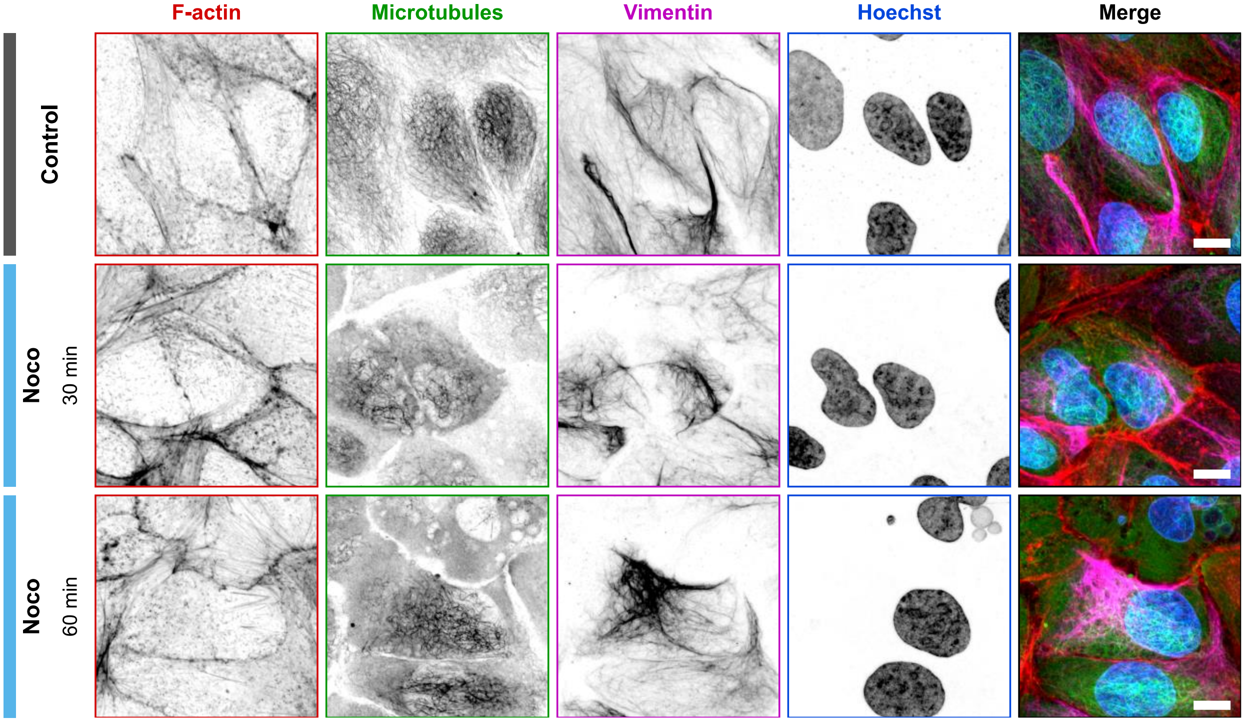


**Figure S14. Representative immunofluorescence images of MDCK cells treated with nocodazole (Noco, 10 μM).** Scale bar, 10 μm.

### Figure S15

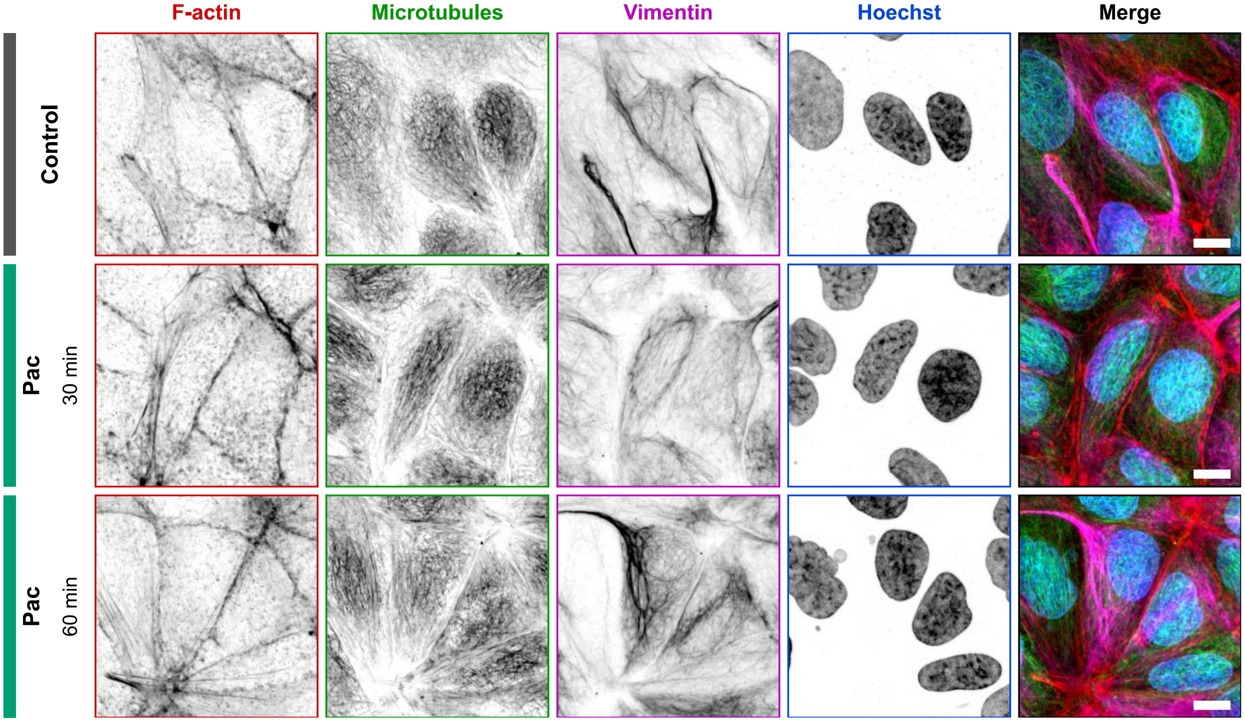


**Figure S15. Representative immunofluorescence images of MDCK cells treated with paclitaxel (Pac, 10 µM).** Scale bar, 10 µm.

### Figure S16

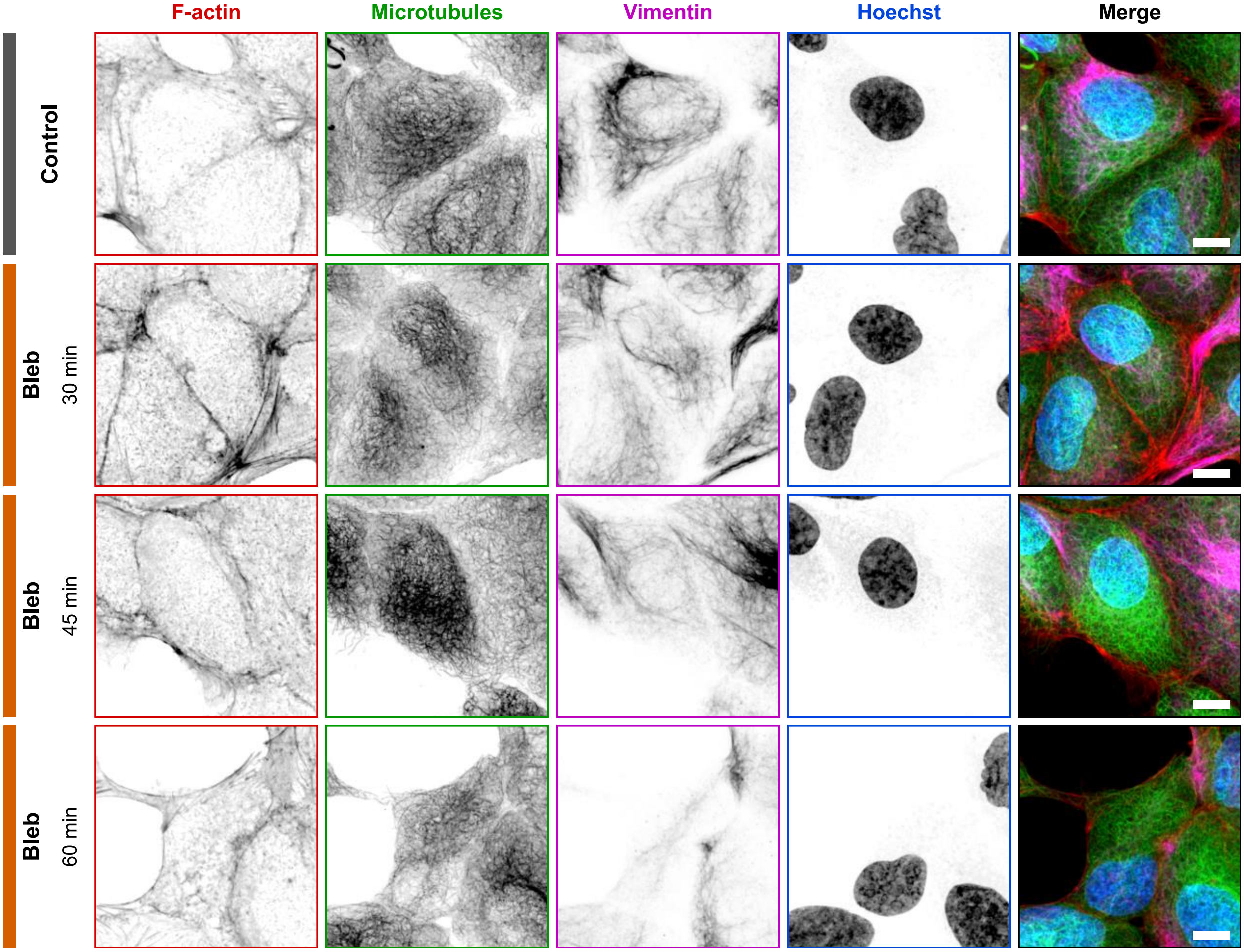


**Figure S16. Representative immunofluorescence images of MDCK cells treated with blebbistatin (Bleb, 10 µM).** Scale bar, 10 µm.

### Figure S17

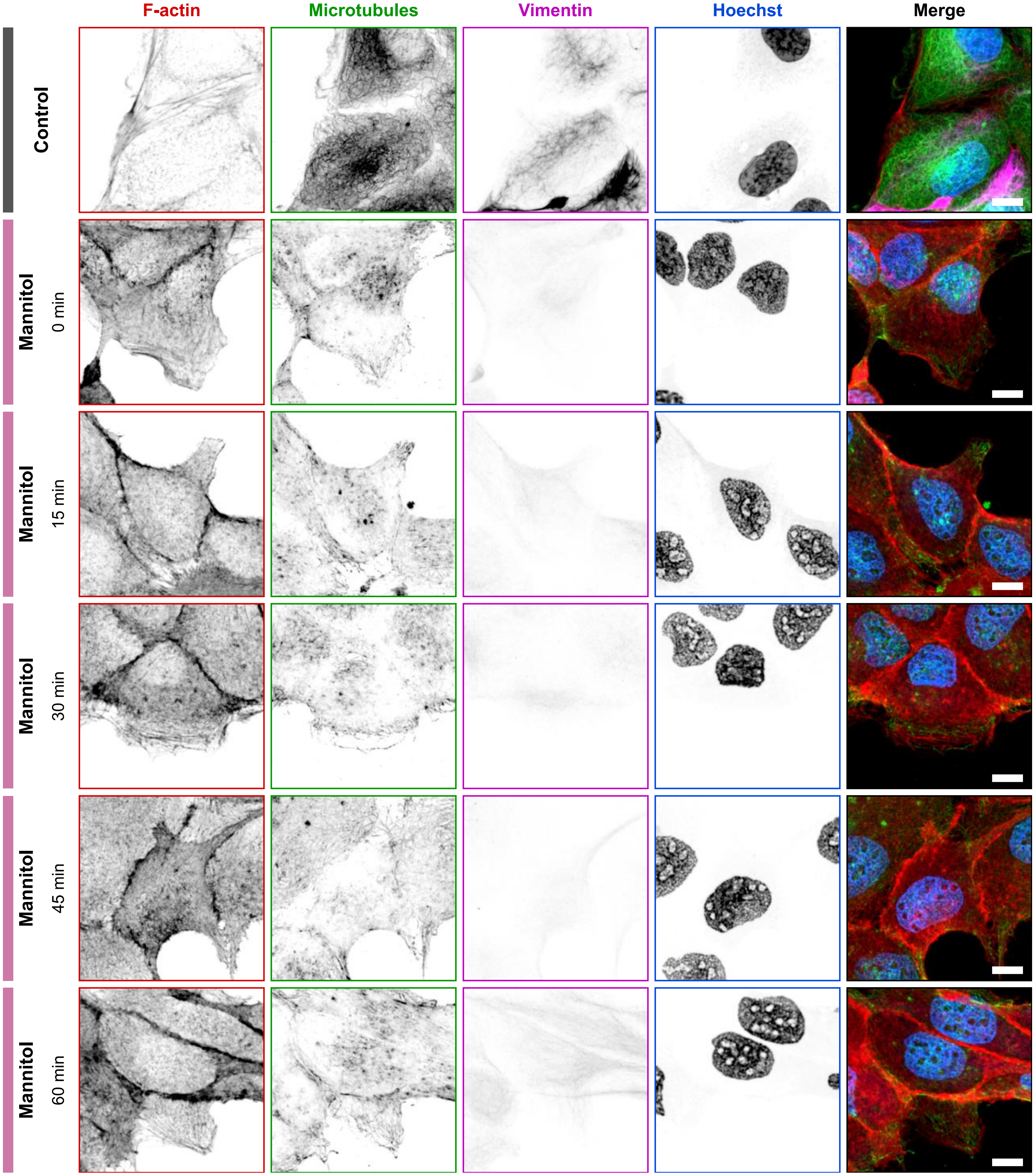



**Figure S17. Representative immunofluorescence images of MDCK cells treated with 500 mM mannitol.** Scale bar, 10 μm.

### Figure S18

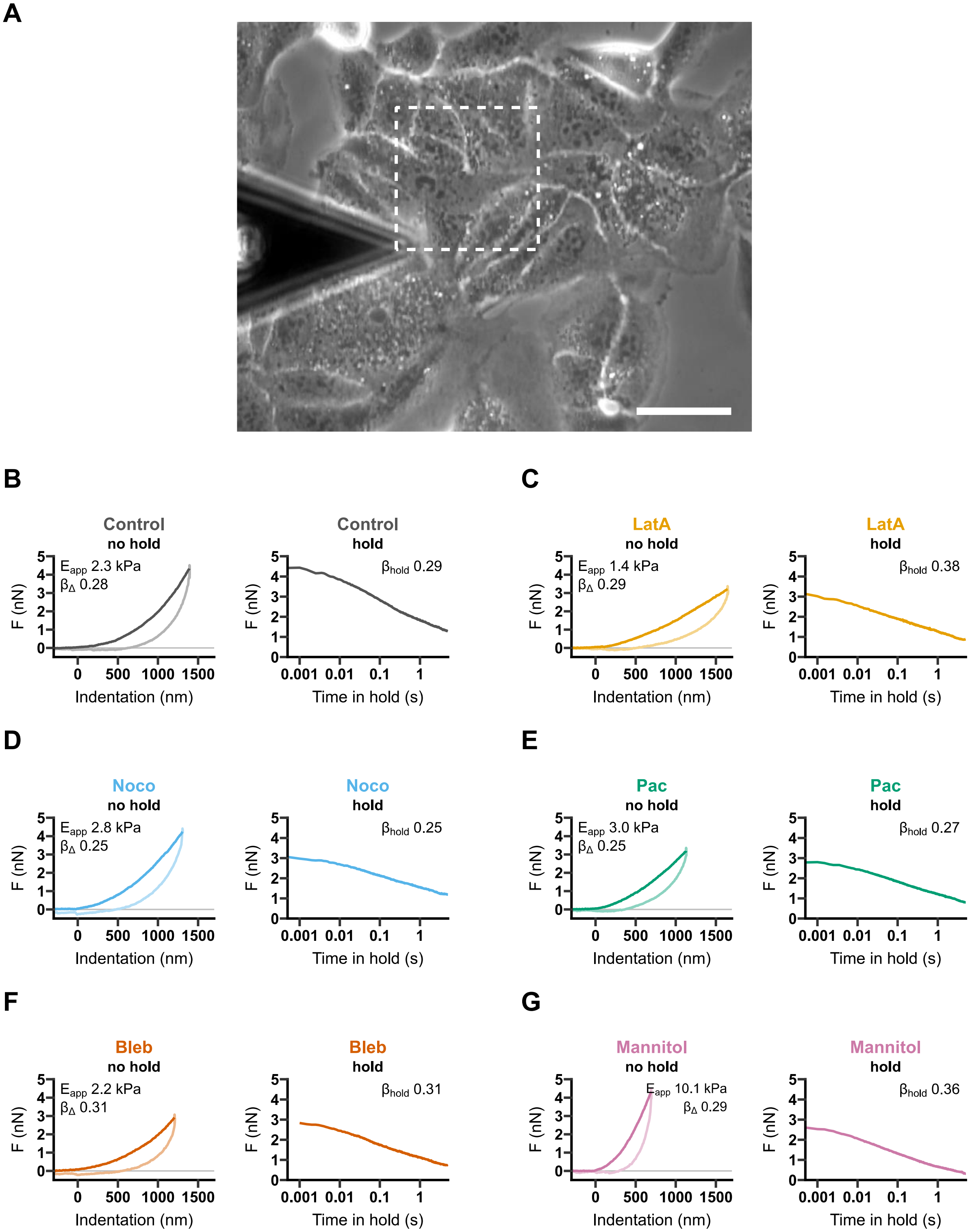



**Figure S18. Representative AFM force curves show how each treatment changes the indentation of MDCK cells.** **(A)** Phase-contrast image of control MDCK cells with the AFM cantilever over them; the dashed box marks a 75 µm force map. **(B–G)** A control cell and cells treated with latrunculin A (LatA, 100 nM), nocodazole (Noco, 10 µM), paclitaxel (Pac, 10 µM), blebbistatin (Bleb, 10 µM) or mannitol (500 mM). Left, force against indentation for one indentation without a hold, with its $E_{app}$ and $β_Δ$; right, force during the hold against time since the end of the approach for one indentation with a 5 s hold, with its $β_{hold}$. Dark line, approach; light line, retract; indentation measured from the contact point. Scale bar, 50 µm.

### Figure S19

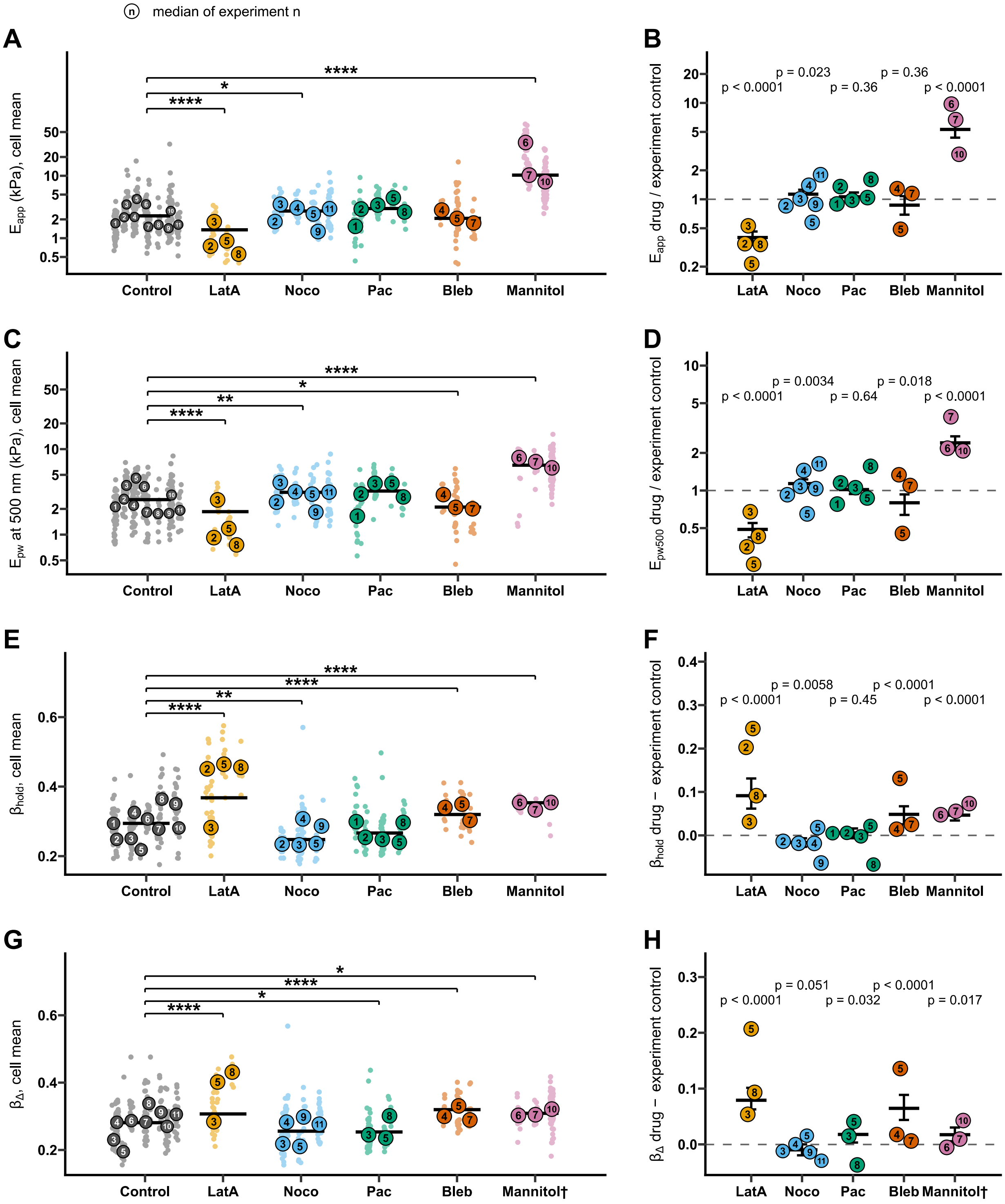


**Figure S19. The drug effects of Fig. 3 hold within each experiment.** MDCK cells in control and after the treatments of Fig. 3. **(A)** $E_{app}$ of each cell, grouped by experiment. **(B)** Each experiment’s drug effect on $E_{app}$ relative to that experiment’s control, as a ratio. **(C, D)** The same for the pointwise modulus at 500 nm, $E_{pw}$. **(E, F)** The same for $\beta_{hold}$, with the effect as a difference. **(G, H)** The same for $\beta_{\Delta}$. Small points, single cells (A, C, E, G); bars, median of the cells (A, C, E, G) or the Fig. 3 effect with its 95% CI from inverting the van Elteren test (B, D, F, H); numbered circles in B, D, F and H, the effect computed from that experiment’s medians. Stars (A, C, E, G) and p (B, D, F, H), van Elteren test, Holm-adjusted; * $p < 0.05$, ** $p < 0.01$, *** $p < 0.001$, **** $p < 0.0001$. †$\beta_{\Delta}$ over 0–100 nm, against controls fitted the same way. n = 847 cells from 11 separate AFM experiments; n per group in Table S2.

### Figure S20

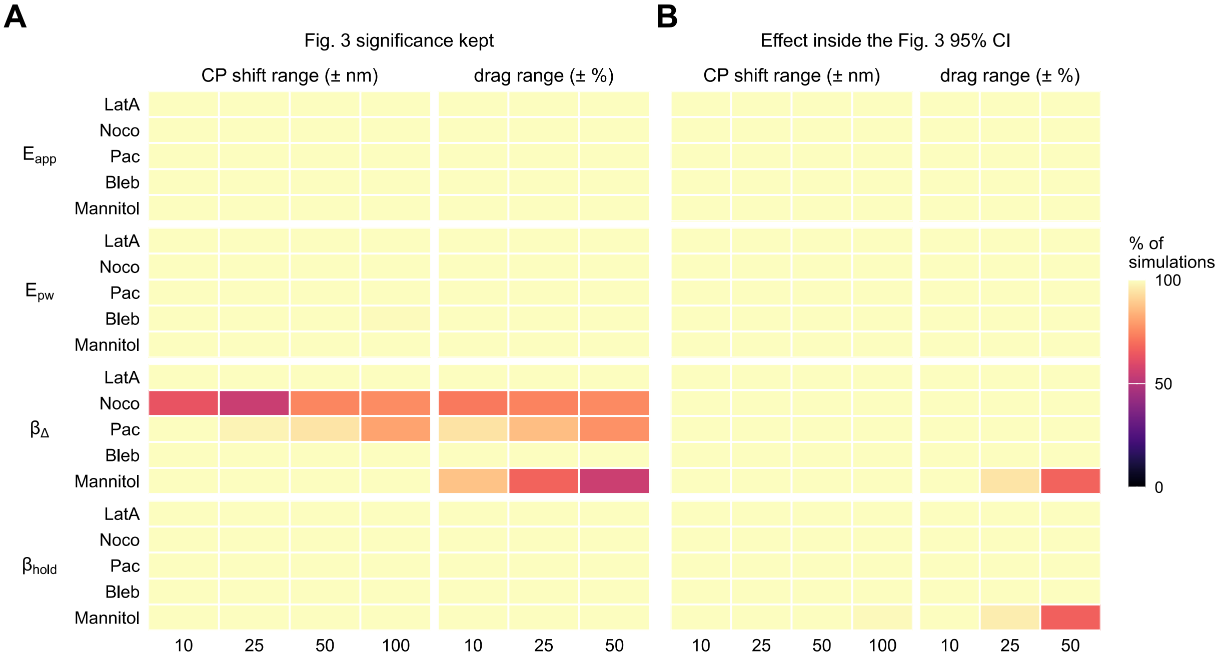



**Figure S20. Drug effects are robust to errors in contact point assignment and drag correction.** **(A)** Percentage of 1,000 Monte Carlo simulations that keep the statistical significance of Fig. 3 when the contact point of every curve is moved at random within ± the given distance (left) or the drag coefficient of each experiment and medium (the mannitol-supplemented medium separately) is drawn at random within ± the given percentage of its measured value (right). Significance kept: Holm-adjusted $p < 0.05$ in the Fig. 3 direction for the 15 effects significant in Fig. 3, Holm-adjusted $p ≥ 0.05$ for the others. **(B)** Percentage of the same simulations in which the drug effect falls within its Fig. 3 95% confidence interval. Drug effects: E, drug / control; β, drug − control; effects, CIs and p values from the van Elteren test, the effects and CIs by inverting it. Cells and experiments as in Fig. 3.

### Figure S21

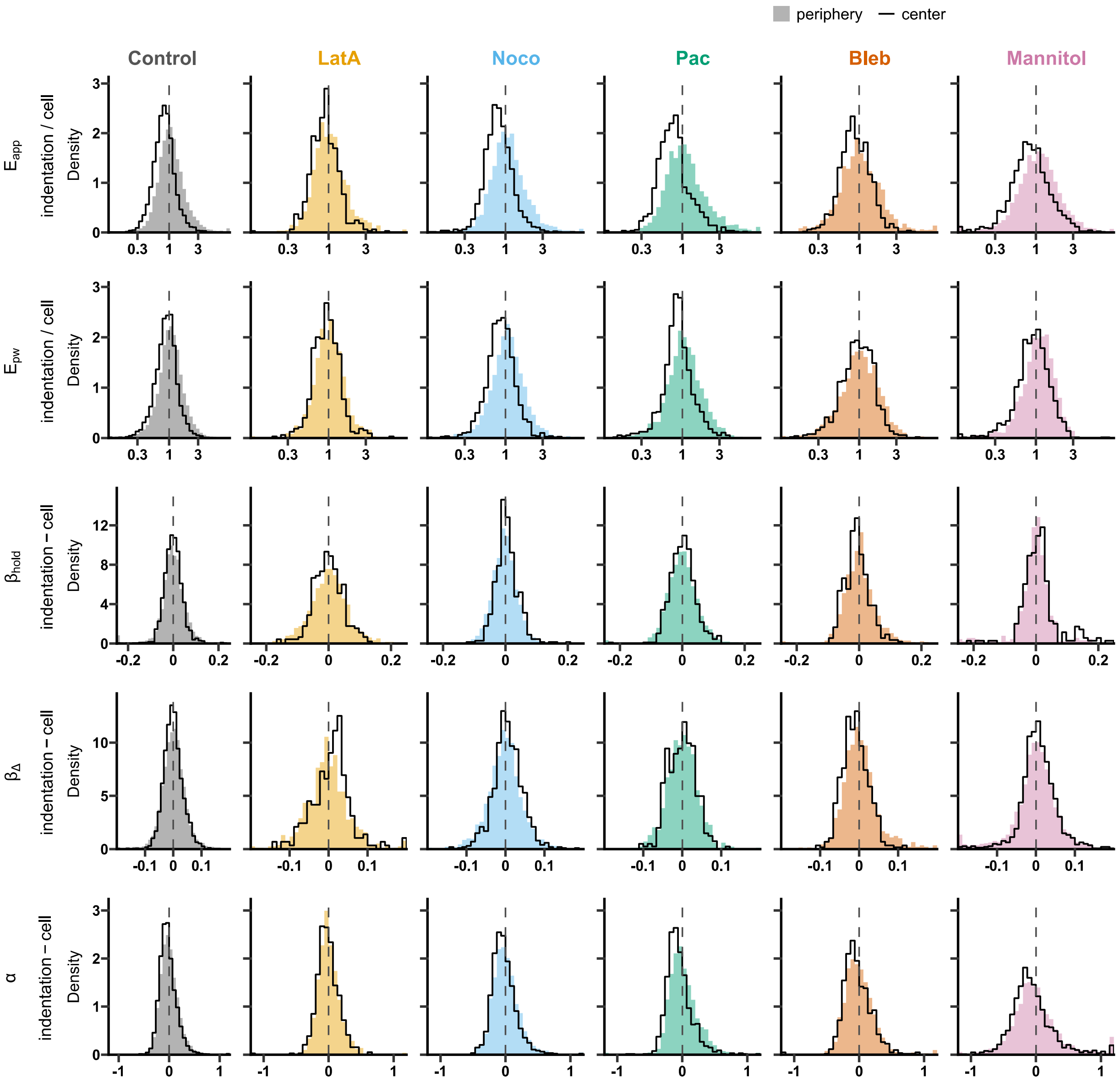


**Figure S21. The center of MDCK cells is softer than the periphery under every treatment.** Each indentation relative to its own cell, as the ratio to the cell's geometric mean ($E_{app}$; $E_{pw}$, the pointwise modulus at 500 nm) or the difference from the cell's mean ($\beta_{hold}$, $\beta_{\Delta}$ and $\alpha$, the slope of ln $E_{pw}$ against ln depth beyond 100 nm), as densities, for indentations in the center and the periphery of the cell (Fig. 4B), in MDCK cells in control and after latrunculin A (LatA, 100 nM), nocodazole (Noco, 10 µM), paclitaxel (Pac, 10 µM), blebbistatin (Bleb, 10 µM) or mannitol (500 mM). Mannitol $\beta_{\Delta}$ over 0–100 nm. n = 783 cells from 11 separate AFM experiments; n per group in Table S2.

### Figure S22

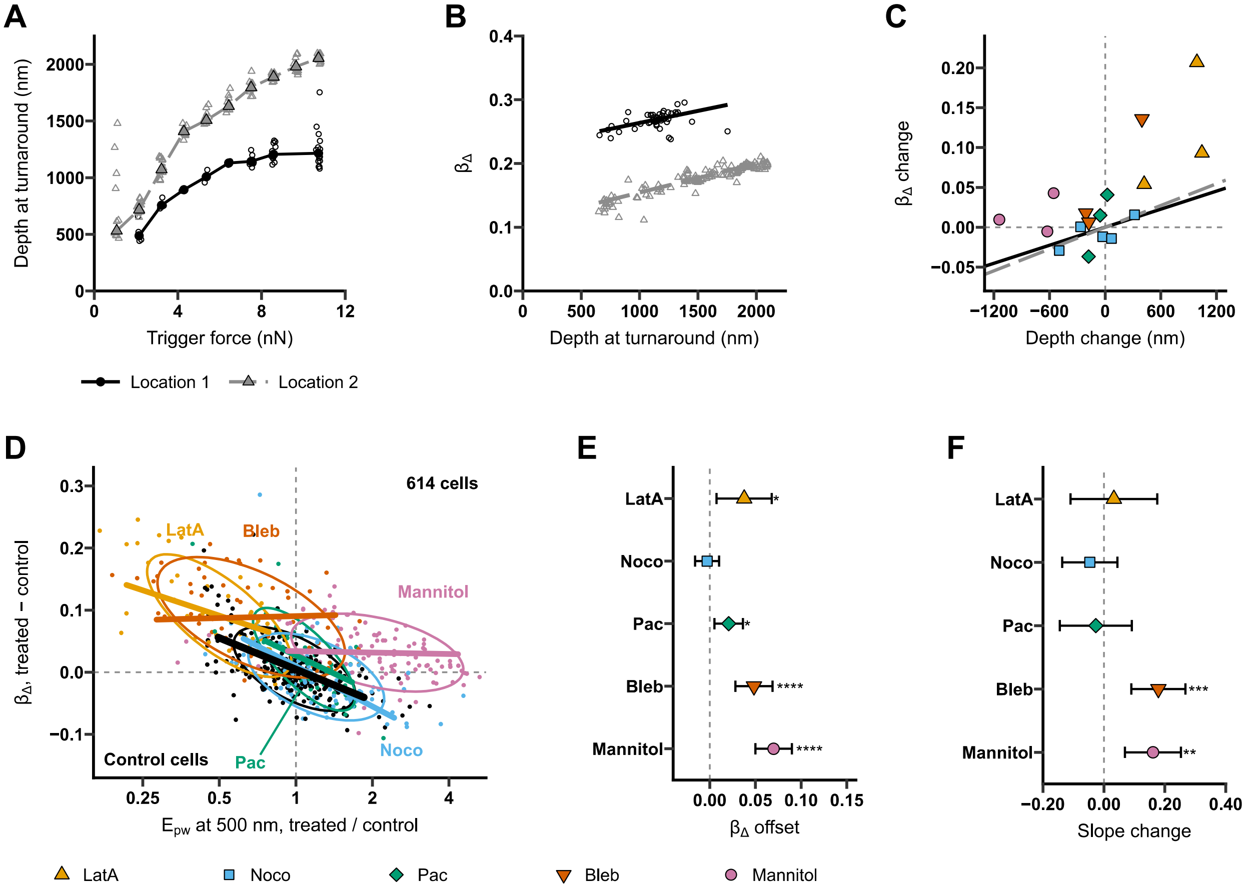


**Figure S22. Indentation depth does not account for the drug effects on $\beta_\Delta$.** **(A)** Indentation depth at the turnaround against trigger force at two locations of control MDCK cells indented repeatedly, with the trigger stepped from 1.1 to 10.7 nN. **(B)** $\beta_\Delta$ against indentation depth for the same curves. **(C)** Change in $\beta_\Delta$ against change in indentation depth for each treatment in each experiment, with the change that depth alone gives at the slopes in B. **(D)** Every treated cell and the control cells of the same experiments, as $\beta_\Delta$ and $E_{pw}$ at 500 nm relative to the control medians of its experiment, with a 68% region and the fitted $\beta_\Delta$ against log $E_{pw}$ relationship per group. **(E)** Offset of treated cells from the control relationship at the same $E_{pw}$, and **(F)** change in its slope, for each treatment across experiments. Points, single curves (A, B) and single cells (D); lines, median at each trigger (A) and fitted line (B). Changes are differences of medians between treated and control cells of the same experiment (C). Symbols and bars, estimate and 95% CI (E, F). E and F, linear model of $\beta_\Delta$ on log $E_{pw}$, Holm-adjusted; * $p < 0.05$, ** $p < 0.01$, *** $p < 0.001$, **** $p < 0.0001$. Slopes in B, Theil–Sen estimator. Mannitol $\beta_\Delta$ over 0–100 nm, against controls fitted the same way (C–F). n = 17 treatment–experiment pairs from 9 separate AFM experiments; n per group in Table S2.

### Figure S23

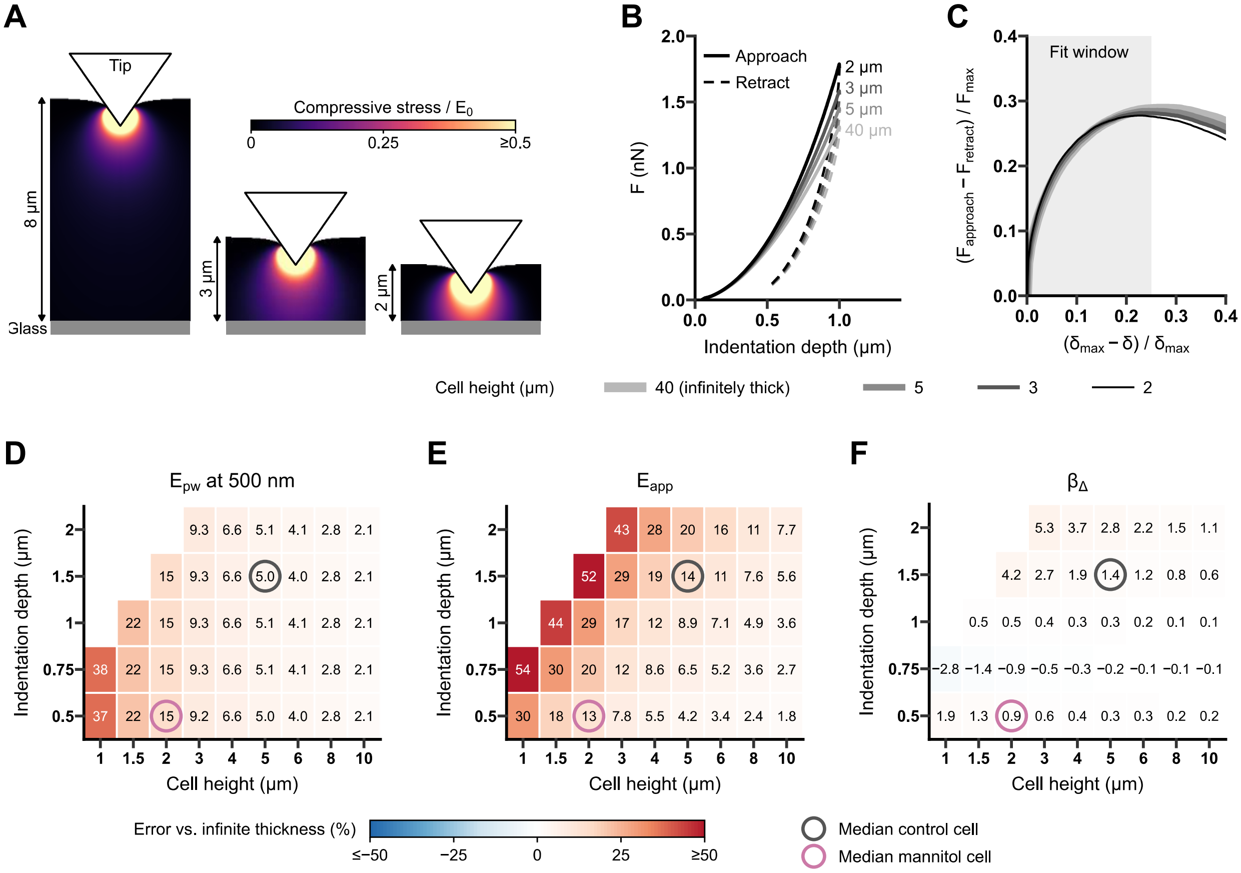



**Figure S23. $\beta_\Delta$ of a simulated cell is nearly independent of its distance from the glass substrate. (A)** Vertical compressive stress at the turnaround in finite-element simulations of a uniform cell with power-law relaxation on glass, indented 1 µm by a blunted cone, for cell heights of 8, 3 and 2 µm. **(B)** Simulated force against indentation depth for each cell height. **(C)** Separation between the approach and retract force of the same curves, relative to the peak force. **(D–F)** Error, in percent, of $E_{pw}$ at 500 nm (D), $E_{app}$ (E) and $\beta_\Delta$ (F) relative to an infinitely thick cell, for each simulated cell height and indentation depth. Stress is relative to $E_0$, the modulus at 1 s (A). Rings, the simulated cell nearest to the median cell height and indentation depth of control and mannitol-treated (500 mM) MDCK cells. Empty cells, indentations deeper than 80% of the cell height. $\beta_\Delta$ was fitted over 0–250 nm, and over 0–100 nm at an indentation depth of 0.5 µm. n = 39 simulated cells and 5 infinitely thick references (D–F); the median cells from 592 and 877 indentations of 13 control and 20 mannitol-treated cells in one AFM experiment; n per group in Table S2.

### Table S1. Cantilever calibration of each AFM session.

| Session | Experiment | Use | Maps | Spring constant (N/m) | InvOLS (nm/V) |
|---|---|---|---|---|---|
| 1 | 1 | Drug experiment | 11 | 0.0401 | 36.4 |
| 2 | 2 | Drug experiment | 8 | 0.0410 | 32.6 |
| 3 | 3 | Drug experiment | 32 | 0.0440 | 36.9 |
| 4 | | Control only (Fig. S1) | 6 | 0.0408 | 30.9 |
| 5 | 4 | Drug experiment | 20 | 0.0417 | 30.2 |
| 6 | 5 | Drug experiment | 17 | 0.0428 | 37.8 |
| 7 | | Control only (Fig. S1) | 7 | 0.0450 | 30.6 |
| 8 | | Repeated indentation (Fig. S9) | 2 | 0.0450 | 30.6 |
| 9 | | Repeated indentation (Fig. S9) | 8 | 0.0396 | 26.4 |
| 10 | 6 | Drug experiment | 12 | 0.0416 | 40.7–68.8[a] |
| 11 | 7 | Drug experiment | 16 | 0.0429 | 46.2 |
| 12 | | Repeated indentation and depth series (Figs. S9, S22) | 3 | 0.0429 | 46.2 |
| 13 | 8 | Drug experiment | 10 | 0.0423 | 52.0 |
| 14 | 9 | Drug experiment | 41 | 0.0592 | 37.1 |
| 15 | 10 | Drug experiment | 39 | 0.0575 | 34.9–38.0[a] |
| 16 | 11 | Drug experiment | 14 | 0.0585 | 47.2–49.8[a] |

Spring constants were measured by thermal tune and InvOLS was calibrated on glass before each session (Methods). Experiment numbers are the drug experiments of Figs. 2–5; control-only and repeated-indentation sessions carry no experiment number.

[a]Range of the InvOLS values within the session, where it was recalibrated.

### Supporting references


53. Savitzky, A., and M. J. E. Golay. 1964. Smoothing and Differentiation of Data by Simplified Least Squares Procedures. Anal. Chem. 36:1627-1639.

54. Hothorn, T., K. Hornik, M. A. van de Wiel, and A. Zeileis. 2008. Implementing a Class of Permutation Tests: The coin Package. J. Stat. Soft. 28.

55. Bauer, D. F. 1972. Constructing Confidence Sets Using Rank Statistics. Journal of the American Statistical Association. 67:687-690.

56. Baratta, I. A., J. P. Dean, J. S. Dokken, M. Habera, J. S. Hale, C. N. Richardson, M. E. Rognes, M. W. Scroggs, N. Sime, and G. N. Wells. 2023. DOLFINx: The next generation FEniCS problem solving environment. Zenodo. doi:10.5281/zenodo.10447666.
